# Decoding context-dependent regulatory landscapes across cells, tissues and species

**DOI:** 10.64898/2026.12.21.775554

**Authors:** Zehua Zeng, Xiaoke Song, Mengchen Wang, Sheng Mao, Xiaojie Qiu

**Affiliations:** Department of Genetics, Stanford University, Stanford, CA, USA; Department of Computer Science, Stanford University, Stanford, CA, USA; Department of Biology, Stanford University, Stanford, CA, USA

**Keywords:** single-cell chromatin accessibility, epigenomics, sequence-to-function model, cell state, regulatory variant effect, spatial transcriptomics, virtual embryo, congenital heart disease, cross-species conservation, foundation model

## Abstract

How does the same genetic variant affect different cells in a developing organism? Answering this requires inferring chromatin accessibility in cells where only RNA has been measured. Here we introduce Epione (https://github.com/aristoteleo/epione), which unifies and extends 24 chromatin tools and introduces eight methods for sparse single-cell data, and ACESO, a sequence model that learns cell states from chromatin and infers them from RNA. Trained on 2,038,905 nuclei from 19 fetal and adult organs, ACESO predicts variant effects from RNA profiles. Across 228,635 imaged cells of a human fetal heart, predicted eQTL responses recapitulated cardiac anatomy and localized trait-associated variants to distinct compartments. ACESO mapped regulatory elements across mouse embryos, predicted accessibility along continuous endothelial states, and revealed that conserved lineage programs cannot guarantee conserved variant effects, driven by local sequence context. Together, Epione and ACESO provide Virtual Embryos and Tissues with a predictive regulatory layer beyond measured chromatin accessibility.

## INTRODUCTION

Understanding how one genome is read differently in each cell is central to explaining how tissues form and how they fail. Although nearly every cell of an organism carries essentially the same genome, cardiomyocytes and endothelial cells, for example, maintain distinct sets of accessible regulatory elements.^1,2^ Many disease-associated variants lie outside protein-coding regions and may alter the activity of these elements only in particular cell types or at specific developmental stages^3,4^.^3,4^ Interpreting a variant therefore requires identifying which cells respond, where they reside and when during development the effect emerges.

Single-cell assays of chromatin accessibility, alone or together with RNA in the same nucleus, now map accessible regulatory elements across fetal and adult human organs and across mouse embryogenesis.^5,6^ Turning such data into regulatory programs requires a chain of inferences, from sequencing reads to fragments, cells, elements, transcription-factor activities and target genes, and analysis frameworks have made each step routine.^7–10^ Sequence-to-function models trained on the resulting profiles predict accessibility from DNA sequence and estimate variant effects.^11–15^ However, chromatin accessibility has been measured across a limited range of tissues and developmental stages. By contrast, spatial transcriptomics can profile RNA from a few hundred genes in individual cells throughout intact tissue sections and whole embryos, but often does not directly measure chromatin.^16^ This gap is particularly consequential in congenital heart disease. A transient disruption in an embryonic cell population can leave a lasting structural defect, and tissue sampled after birth may no longer contain the cells in which the disruption arose.^17,18^ Spatiotemporal atlases of whole embryos provide the spatial positions and RNA profiles of these populations, and efforts toward predictive virtual embryos build on them.^19–21^ A key question remains open. Which regulatory elements are accessible in each mapped cell, and how would a sequence change alter their accessibility?

Interpreting regulatory sequences in the cells in which they act presents four related challenges. First, the chain of chromatin analysis is fragmented: established methods are written in different languages and run in different environments, so moving from cell clusters to footprints, regulatory networks or sequence models means changing tools and data structures.^7,10,13,22^ Several core steps were also not designed for sparse single-cell data; peaks, for example, are called from pooled reads as in bulk experiments.^23^ Second, predicting a variant’s effect in a newly profiled cell requires information about both its sequence and its state. Most sequence-to-function models learn a fixed set of experimental tracks,^11,12^ and their single-cell extensions predict accessibility for the cells of the dataset on which they were fitted;^14,15^ they therefore cannot directly evaluate sequence effects in a cell outside their training set. Methods that infer accessibility from the RNA of a new cell do not read its DNA and so cannot evaluate the effect of an allele.^24,25^ Neither kind of model is designed to accept cells profiled with imaging-based spatial transcriptomics with limited gene panels, the common form in which intact tissues and embryos are measured at high RNA sensitivity.^26^ Third, the effect of a variant has to be located as well as scored. Predicted effects are compared with quantitative trait loci mapped in bulk tissue,^4,27^ which identify the tissue associated with an effect but not the specific organ structure, embryonic cell population or continuous state change within a cell type in which the variant acts. Fourth, whether an orthologous site in a model organism accommodates the same human substitution, and whether that substitution retains its effect, must be assessed case by case.^18^ Thus, despite rapid advances in single-cell chromatin profiling and sequence-to-function modeling, interpreting regulatory sequences in their cellular context remains limited by the lack of a unified framework that connects chromatin analysis from reads to sequence models in the same cells, together with a model that takes the cell state, computed from RNA, as an input alongside DNA sequence.

Here, we introduce Epione, a framework for single-cell and spatial chromatin analysis, and ACESO, a model built on Epione that predicts chromatin accessibility from DNA sequence and a cell’s RNA profile. Epione brings 24 established tools from five software ecosystems into one environment and introduces eight methods for sparse chromatin accessibility data. The same cells and fragments used to identify regulatory elements also provide training data for ACESO. During training, an encoder learns to infer a cell’s chromatin state from its RNA profile, whether measured across the transcriptome or with a targeted imaging panel.^28,29^ A shared DNA sequence representation is then interpreted conditional on the cell state, enabling the same sequence to yield distinct chromatin accessibility profiles and, in the human configuration, gene expression profiles across cellular states.^11,15^ The human configuration was trained on 2,038,905 nuclei with paired RNA and chromatin measurements across 19 fetal and adult organs,^5^ whereas the mouse embryo configuration was trained on embryos from embryonic day 7.5 to 8.75^6^ to infer chromatin states from RNA profiles at the sparsity of an imaging panel. We tested whether predictions from sparse RNA profiles captured lineage-specific accessibility in independent embryos and whether predicted allelic effects agreed with chromatin and expression quantitative trait loci. We then mapped predicted effects within the human fetal heart and examined how accessibility varies along continuous endothelial states. Finally, we asked whether the conservation of regulatory programs across species extends to the effects of individual substitutions.

Together, Epione and ACESO provide a framework for interpreting regulatory sequences in their cellular, spatial and developmental contexts, adding a predictive regulatory layer to virtual embryos (^19–21^). Epione is available at https://github.com/aristoteleo/epione.

## RESULTS

### Epione unifies and extends epigenomic analysis with ACESO enables cell-state-conditioned sequence prediction

Decoding cell-state-specific gene regulation requires linking sequencing reads to cell states, regulatory elements, transcription factors and DNA sequence, steps that are usually split across separate tools and data structures. We built Epione so that all of these steps run on one shared set of cells and fragments (Figure 1A). The framework comprises eleven groups of modules in three layers: preprocessing, core analysis, and models and extensions (Figure 1A). All modules operate on a shared data object that accommodates scATAC-seq, 10x Multiome, bulk ATAC-seq, spatial ATAC, Hi-C and single-cell Hi-C data (Figure 1A). At eight stages of this workflow (doublet detection, cell embedding, batch alignment, spatial domain identification, peak calling, enhancer–gene linking, motif-site occupancy and transcription factor activity), Epione provides newly developed algorithms (STAR Methods, Figures S2–S4). Of 44 features in 12 categories, Epione supported 43 (40 natively), the broadest coverage among the nine frameworks compared (Figure 1B; Table S1). These features extend to sequence-based analysis, cross-modality prediction, spatial ATAC, 3D genome analysis and GPU acceleration. The same fragments also provide the training targets for sequence models, whose predictions can be analyzed with the same footprinting, motif and gene-regulation modules. By integrating these analyses, Epione connects accessible elements to DNA sequence interpretation and variant effect prediction while retaining their cellular context.

**Figure 1.**
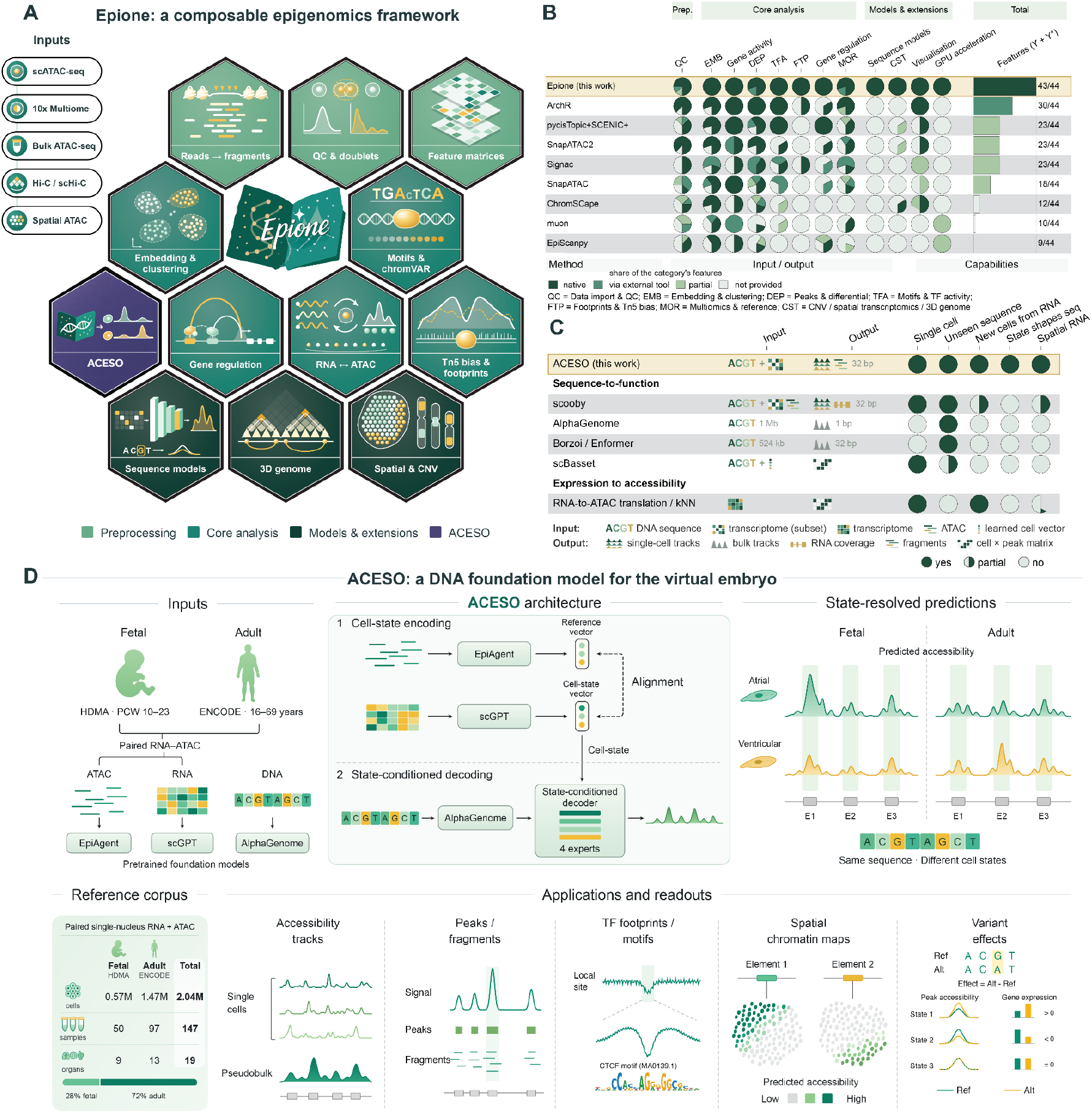
Epione and ACESO for epigenomic analysis and cell-state-resolved chromatin prediction. (A) Schematic of the Epione framework: the data types supported (left) and the analysis modules, grouped into preprocessing, core analysis, and models and extensions. (B) Pie charts and bar plots of feature coverage in Epione and eight chromatin accessibility frameworks, across 44 features in 12 categories. Pie slices are the fraction of a category provided natively, provided through an external tool, partially supported, or not provided. Bars are the number of features provided natively (Y) or through an external tool (Y*). (C) Dot matrix of the inputs, outputs and capabilities of ACESO, of sequence-to-function models, and of expression-to-accessibility methods. Filled, half-filled and open circles indicate full, partial and no support. (D) Schematic of ACESO. Training uses paired single-nucleus RNA and ATAC profiles of 2,038,905 nuclei from 147 samples and 19 organs, fetal and adult (Figure S1A). EpiAgent encodes the ATAC profile of each cell into a reference cell state, and scGPT is trained to map RNA measured on any gene subset to that state. The AlphaGenome trunk encodes the DNA sequence, and readouts whose weights come from the cell state predict accessibility at 32-bp resolution and the expression of each gene. Predictions support tracks, peaks and fragments, footprints and motifs, spatial maps and variant effects. See also Figure S1 and Table S1.

The effect of a genetic variant on a regulatory element depends jointly on DNA sequence and cell state. In the developing human heart, for example, ventricular cardiomyocyte states change over time. Farah et al. (2024) mapped these states using a 238-gene MERFISH panel but did not measure chromatin accessibility in the same cells. We developed ACESO to predict how genetic variants affect chromatin accessibility across cell states, even when only RNA has been measured in the cells of interest. Given a DNA sequence and an RNA-derived cell state, ACESO predicts chromatin accessibility in 32-bp bins and, optionally, gene expression. ACESO allows separation of the accessibility effects from the sequence change and cell state changes: holding the sequence fixed isolates differences between cell states while holding the state fixed allows comparison of reference and alternate alleles. Among the methods we compared, ACESO alone combined these capabilities with support for spatial RNA profiles (Figure 1C).

ACESO represents each cell as a state vector learned from chromatin but computed from RNA (Figures 1C and 1D). During training, EpiAgent encodes each nucleus’s ATAC profile into a 512-dimensional reference embedding, and a scGPT-based encoder learns to map the RNA profile of the same nucleus to that embedding. At inference, the state of a query cell is computed from RNA alone, either directly by this encoder or by transfer from reference nuclei with matching RNA expression. DNA is encoded separately: AlphaGenome computes sequence features once, and these are shared by all cells. The cell state then sets the weights and biases of two linear readouts of these features, one predicting accessibility in each 32-bp bin and an optional one predicting gene expression from features pooled across each gene’s exons (Figure S1D). With these state-dependent weights, the same regulatory element can be predicted to be open in atrial but closed in ventricular cardiomyocytes, or open in the fetal but closed in the adult heart.

Sequence attribution identifies the bases contributing to these state-dependent predictions (Figure 1D). ACESO thus separates what is specific to each cell, its RNA-derived state, from what is shared by all cells, the DNA sequence features, so that any sequence can be scored in any cell with an RNA profile.

We trained two configurations of ACESO. To evaluate prediction from sparse gene panels, we trained the first configuration on mouse embryos from embryonic day (E) 7.5 to E8.75. This mouse embryo configuration used the accessibility readout alone and was fine-tuned on accessibility differences within cell types (Figure S1A). The second configuration was trained on 2,038,905 nuclei with paired RNA and ATAC measurements from 147 human samples of 19 fetal and adult organs to learn regulatory variation across cell states (STAR Methods). It used both the accessibility and gene-expression readouts, and its cell state was augmented with RNA-derived scores for chamber identity and cell cycle, so that either axis can be varied while cell type is held fixed. Its decoder was fine-tuned on contrasts between accessibility profiles pooled by cell state, together with single-nucleus supervision. The predicted single-cell chromatin profiles can be analyzed with the same Epione modules as measured chromatin profiles. These modules support cell-level and pseudobulk accessibility tracks, peak calling and fragment generation, transcription factor footprinting and motif analysis, spatial chromatin maps, and cell-state-specific variant-effect prediction. Placing predicted profiles at the measured coordinates of cells yields spatial maps of regulatory activity at each sampled developmental stage. These maps allow us to ask where a regulatory element is predicted to be accessible and where a variant is predicted to alter that accessibility (Figure 1D, bottom).

Taken together, Epione and ACESO form a single framework: Epione analyzes chromatin data from fragments to regulatory programs, and the resulting cell states condition how ACESO reads DNA sequence. This design extends variant interpretation from the tissues in which chromatin has been profiled to any cell with an RNA profile, including every cell of an imaged embryo. Because each downstream prediction depends on the cell states, regulatory elements and insertion profiles that Epione supplies, we first evaluated the accuracy and scalability of the Epione workflow.

### Epione unifies and extends established epigenomic analyses and introduces methods tailored to sparse single-cell data

Because Epione covers more analyses than the other frameworks compared (Figure 1B; Table S1), we first asked whether it reproduces the tools that it consolidates. We reimplemented algorithms from R packages within Epione, unified tools from five software ecosystems in one environment, and compared their outputs with those of the original implementations across 24 benchmark groups. Across 483 comparison criteria, 135 matched exactly and 284 met the prespecified tolerance, together accounting for 87% of the total. Another 56 failed, and eight were reported as measured values without a predefined threshold (Figure 2A). Value-by-value comparisons showed exact agreement for all 239,406 copy-number breakpoint statistics from epiAneufinder (Figure 2B). The original tools were installed in 14 software environments totaling 40.3 GB, compared with one 8.2-GB environment for Epione (Figure 2C). Across 57 computational steps, including CPU and GPU runs, Epione achieved a median speed-up of 3.3-fold over the original implementations, with at least tenfold speed-ups for 12 steps (Figure 2D). Because every tool acts on the same data object, their outputs can be combined: marker elements, trajectories and footprints were analyzed together in hematopoietic cell types (Figure 1A). Epione thus consolidates established analyses into one environment that largely reproduces their original outputs while requiring less disk space and running faster. Within this shared workflow, we developed new algorithms as defaults for identifying doublets, resolving cell states and characterizing regulatory elements.

**Figure 2.**
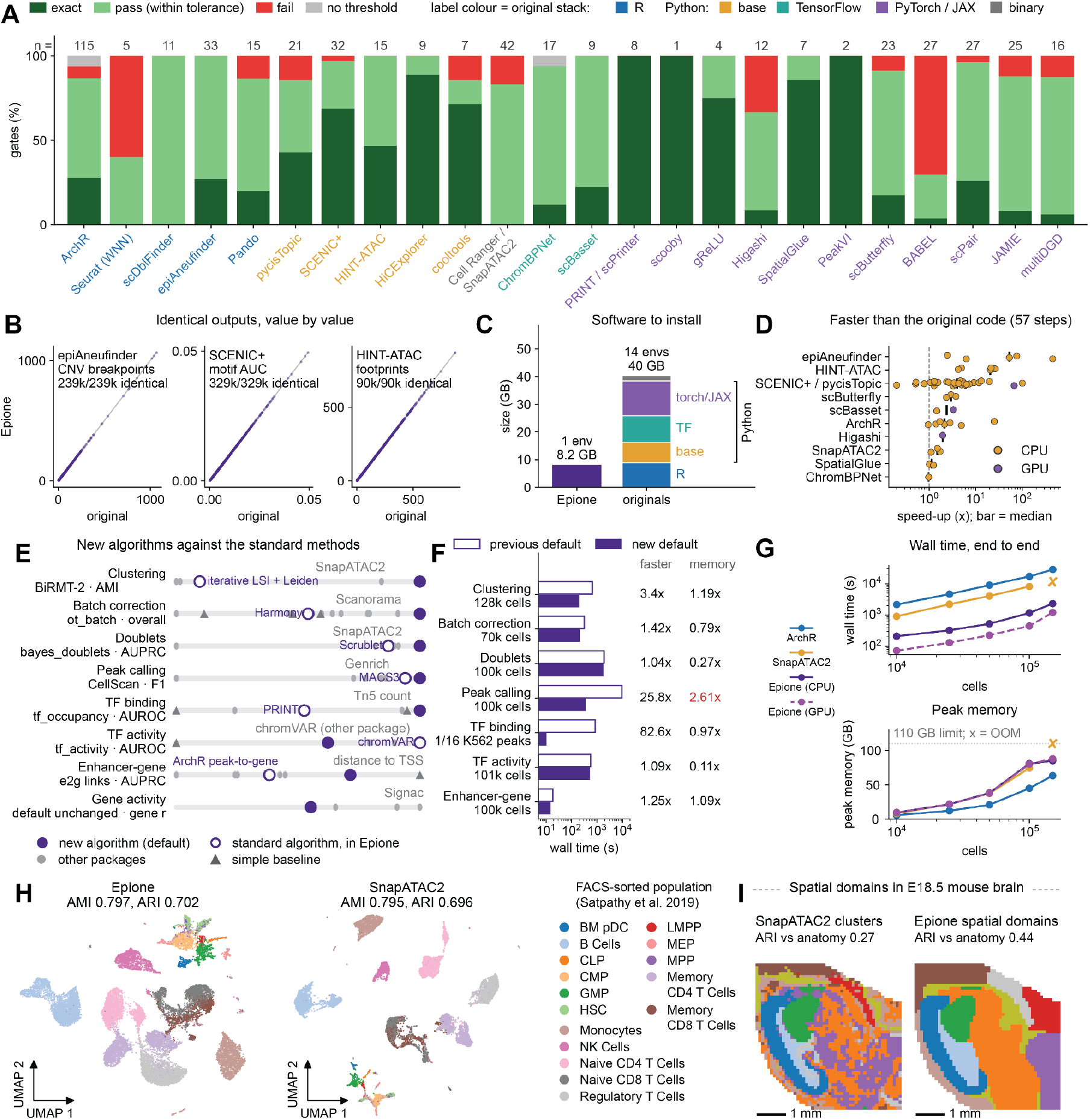
Epione reproduces and integrates 24 epigenomic analyses tools and recovers hematopoietic cell populations and brain tissue structure. (A) Comparison of Epione outputs with those of the original implementations of 24 tools across 483 pre-registered criteria (gates). Each gate is one comparison of an output of an Epione function with the corresponding output of the original implementation on one dataset, with its tolerance fixed in advance (STAR Methods). Bar plots show the percentage of gates for each tool that matched exactly, passed within the pre-registered tolerance, failed, or had no threshold. Shown above each bar is the number of gates. Color of each tool label indicates the software stack of the original implementation: R, Python (base, TensorFlow, or PyTorch/JAX), or a compiled binary. (B) Comparison of individual output values from Epione and the original implementations for epiAneufinder copy-number breakpoints, SCENIC+ motif area under the curve (AUC) scores, and HINT-ATAC footprints. Each point represents an output value, with the line of identity in gray. (C) Installed size of the software environments for Epione (one environment) and the original tools (14 environments). The environments of the original tools are grouped by the software ecosystem. Only the R library is counted for the shared general-purpose R environment. TensorFlow and PyTorch/JAX environments are bracketed with base Python as Python environments. (D) Runtime of Epione compared with the original implementations for 57 computational steps across 11 tools. Speed-up was calculated as the wall time of the original implementation divided by that of Epione. Values above one therefore indicate that Epione is faster. Each point represents one step run on CPU or GPU; black bars denote the median for each tool, and the gray dashed line indicates equal runtime. Hardware and thread numbers differ between tools. (E) Benchmarking on pre-registered held-out data for eight analysis tasks. In each row the filled marker is the algorithm introduced in this work, which is the current Epione default; the open marker is the standard algorithm of that task, named beside it and run inside Epione; gray markers are implementations of the same task in other packages, the best of which is named; and the triangle is a simple baseline. Values are normalized by the minimum and maximum score within each task. For gene activity the default was left unchanged because the new method did not win. Pre-registered verdicts and full results are given in Figures S2–S4; the clustering win becomes a tie when the dataset used in earlier tutorials is excluded. (F) Wall time of current and previous defaults for the indicated workloads, measured using the same node and eight threads. Speed-up was calculated as previous over current wall time, and memory as previous over current peak resident memory. (G) Wall time and peak memory of the full workflow from fragments to gene scores as a function of the number of cells (10,000–149,989) for ArchR, SnapATAC2, and Epione on CPU or GPU. CPU runs are performed using eight threads, and GPU runs using six CPU cores and one shared H100 GPU. Crosses indicate runs that exceeded the 110-GB memory limit. (H) UMAP plots of 18,803 cells from 16 FACS-sorted human hematopoietic populations^41^ colored by sorted population after analysis with Epione (left) and SnapATAC2 (right). Agreement with the sorting labels is measured by adjusted mutual information (AMI) and adjusted Rand index (ARI). (I) Spatial visualization of SnapATAC2 clusters (left) and Epione spatial domains (right) on a held-out MISAR-seq section of the embryonic day 18.5 mouse brain^42^ (2,129 spots). Spots are colored by group, and each of the ten groups is assigned the color of the anatomical region it overlaps most. Spatial positions were withheld from SnapATAC2 clustering. Scale bars, 1 mm. See also Figures S2–S4 and Table S2.

Epione identifies doublets by comparing singlet and two-cell-type mixture models in a Bayesian framework, which yields posterior doublet probabilities and parental cell-type assignments from reference accessibility profiles inferred separately for each sample (Figure S2A). We tested this approach on three held-out datasets with doublet labels assigned from genotype or species information. Epione achieved a mean area under the precision-recall curve (AUPRC) of 0.777, compared with 0.723 for Scrublet in SnapATAC2 (Figure 2E; Table S2.1). Modeling doublets as mixtures of the cell types present in each sample therefore identified them more accurately than simulation-based scoring.

Biwhitened random-matrix dimensionality reduction (BiRMT) resolves cell populations from sparse accessibility profiles. It first rescales cells and elements to equalize the average noise variance of each row and column (biwhitening), then retains components above the noise threshold predicted by random matrix theory and shrinks their weights according to their estimated reliability (Figure S3A). We tested BiRMT on five held-out datasets with labels from paired RNA or cell sorting. BiRMT-based clustering achieved a mean adjusted mutual information (AMI) of 0.709, compared with 0.595 for iterative latent semantic indexing (LSI) and 0.689 for the spectral embedding of SnapATAC2 (Figure 2E; Table S2.1). In sorted hematopoietic populations, BiRMT resolved common lymphoid progenitors and megakaryocyte-erythroid progenitors into distinct clusters containing 96% and 98% of their respective populations. Across all 16 sorted populations, the workflows showed comparable overall agreement with the sorting labels (AMI of 0.797 for Epione and 0.795 for SnapATAC2; Figure 2H). Retaining only the components above the noise threshold thus matched or exceeded existing embeddings in resolving cell populations.

The same noise model supports cell-state alignment across donors and the identification of spatial domains within tissue sections. OT-batch biwhitens each batch before constructing a joint embedding, then aligns cells to shared landmarks using unbalanced optimal transport (Figure S3C). Across three held-out datasets, its biological-conservation score was 0.707, compared with 0.602 for LSI with Harmony, and its batch-removal score was 0.567, compared with 0.596. Its overall integration score was 0.651, compared with 0.641 for Scanorama and 0.628 for Harmony, both applied to the biwhitened input (Figure 2E; Table S2.1). For spatial ATAC, AEGLE smooths the noise-equalized spot-by-peak matrix across neighboring spots and uses a spatial prior to assign tissue domains. On two held-out mouse brain sections, it recovered anatomical regions with adjusted Rand indices of 0.44 at E18.5 (2,129 spots) and 0.46 at E15.5. On the E18.5 section, k-means clustering of the SnapATAC2 embedding without spatial positions gave an adjusted Rand index of 0.27 (Figure 2I; Table S2.1). The noise model thus carried over from single samples to multi-donor and spatial data, preserving biological variation during batch alignment at a small cost in batch removal and recovering anatomical domains more accurately than clustering without spatial information.

CellScan calls peaks based on the number of distinct cells with a Tn5 insertion in each candidate window. A Tn5 insertion site marks the position where the transposase cut the DNA and added a sequencing adapter. Because Tn5 preferentially inserts into accessible DNA, insertion counts provide a measure of local chromatin accessibility. CellScan additionally distinguishes insertions distributed across many cells from those concentrated in a few. Within each cluster, CellScan scans for windows with more supporting cells than expected given Tn5 sequence preference, per-cell sequencing depth and the local background (Figure S2H). We tested CellScan in two held-out cell lines, HepG2 and MCF-7. The 50,000 strongest CellScan peaks matched bulk ATAC-seq and DNase-seq reference elements with F1 scores of 0.884 and 0.850, compared with 0.875 and 0.837 for MACS3 on pooled reads (Figure 2E; Table S2.1). CellScan called peaks for 100,127 cells in 6 min, compared with 2 h 40 min for MACS3 run per cluster, with peak memory of 41.7 GB and 16.0 GB, respectively (Figures 2F and S2K). Calling peaks from cellular support therefore matched bulk reference elements at least as well as pooled-read calling, and reduced runtime from hours to minutes at the cost of higher peak memory.

We next evaluated the defaults that characterize regulatory elements: enhancer–gene linking, transcription factor (TF) occupancy at individual motif sites and TF activity in single cells. In the OneK1K blood-cell benchmark, three quarters of the elements containing a fine-mapped expression quantitative trait locus (eQTL) variant lay outside the called peak set. To include these elements, Epione counts insertions in any candidate interval. It then scores element–gene links with a logistic model that combines distance, accessibility, contact and optional paired-RNA features. The model was trained on 13,275 CRISPRi-tested pairs (Figure S4A). In the held-out blood-cell benchmark, Epione’s AUPRC was 0.291, compared with 0.182 for SnapATAC2 and 0.407 for distance to the transcription start site (TSS) alone (Figure 2E; Table S2.1). Scoring links outside the called peak set therefore improved on existing accessibility-based methods, although TSS distance alone remained the stronger predictor.

For TF occupancy, Epione combines local Tn5 insertions and motif affinity, giving greater weight to short fragments and using fixed parameters across factors (Figure S4E). Median areas under the receiver operating characteristic curve (AUROCs) across eligible TFs ranged from 0.887 to 0.911 in three held-out cell lines. Among the top 10% of sites ranked separately for each factor, 64% were bound according to ChIP-seq, compared with 61% for insertion counts and 60% for TOBIAS (Figure 2E; Table S2.1). Per-cell TF activity is estimated as the log fold change in motif-associated counts relative to counts expected within the same GC-content and mean-accessibility strata. These scores incorporate precision-dependent shrinkage and carry uncertainty estimates (Figure S4J). GATA1 motif activity decreased after knockdown in the pre-registered K562 benchmark, which used the original study’s peak matrix. The scores distinguished knockdown from control cells with AUROCs of 0.951 for Epione and 0.809 for chromVAR (Table S2.6). Across five held-out perturbation screens, the targeted factor’s motif activity distinguished perturbed from control cells with mean AUROCs of 0.534 for Epione and 0.537 for chromVAR (Figure 2E; Table S2.1). For TF activity estimation in 101,272 cells, Epione used 32.1 GB of memory, compared with 284 GB required by background-peak sampling (Figure 2F). Epione thus extends TF inference from pooled profiles to individual motif sites and to single cells, improving site occupancy by a small margin and lowering the memory needed for activity estimation. However, activity scores across perturbation screens were on par with chromVAR.

Finally, we assessed gene activity scores and the scalability of the complete workflow. To estimate gene activity from chromatin accessibility, Epione retained the ArchR model. In two held-out datasets with RNA measured in the same nuclei, gene scores correlated with RNA expression across metacells, with a median per-gene correlation of 0.58 averaged over the two datasets (Figure 2E). For 149,989 cells, the full workflow from fragments to gene scores took 39 min using eight CPU threads or 20 min with one GPU. ArchR took approximately 8 h. Peak CPU memory usage was 85 GB for Epione and 63 GB for ArchR. SnapATAC2 exceeded the 110-GB memory limit at this cohort size (Figure 2G). From 10,000 to 149,989 cells, Epione running on a CPU achieved 10- to 17-fold speed-ups over ArchR. Speed-ups over SnapATAC2 were 4- to 8-fold for datasets of up to 100,000 cells(Figure 2G). Across the seven workloads compared, the new defaults achieved 1.04- to 82.6-fold speed-ups over the methods they replaced (Figure 2F). The complete workflow therefore handles about 150,000 cells in tens of minutes, whereas existing workflows required hours or exceeded the memory limit.

Taken together, these benchmarks show that Epione consolidates established epigenomic analyses in one environment, introduces new methods designed for sparse single-cell data and remains fast as cohorts grow. Epione supplies the cell states, regulatory elements and insertion profiles used to train ACESO and interpret its predictions at an atlas scale. We therefore next asked whether ACESO, built on these outputs, can predict lineage-specific chromatin accessibility from the sparse RNA profiles measured in developing embryos.

### ACESO reconstructs lineage-specific chromatin landscapes from sparse transcriptomic profiles across embryogenesis

Spatial RNA profiling maps cell states within developing tissues, but targeted gene panels do not directly reveal the distinct chromatin accessibility patterns underlying different embryonic lineages. Predicting these patterns from sparse RNA profiles and DNA sequence would connect spatially mapped cell states to their accessible regulatory elements. We used the mouse embryo configuration of ACESO, whose decoder was trained on ATAC profiles from 43,123 nuclei spanning E7.5 to E8.75 (Figure S1A). We evaluated ACESO using paired RNA and ATAC measurements from six mouse embryos collected at E7.75, E8.5 and E9 in an independent study. In total, 8,606 nuclei of 26 cell types passed the insertion-count threshold and were included in scoring (Figure 3A). To approximate imaging-based RNA measurements, we thinned counts from a randomly selected 1,000-gene panel to match the count depth of multiplexed error-robust fluorescence in situ hybridization (MERFISH), adjusted for panel size. This yielded a median of 210 counts per nucleus. Across 2,520 elements specific to 22 cell types, each element set had higher predicted accessibility in its corresponding lineage than in the other nuclei (Figure 3A). Thus, from a median of 210 RNA counts per nucleus, ACESO recovered the lineage specificity of accessible elements in embryos it had not been trained on.

**Figure 3.**
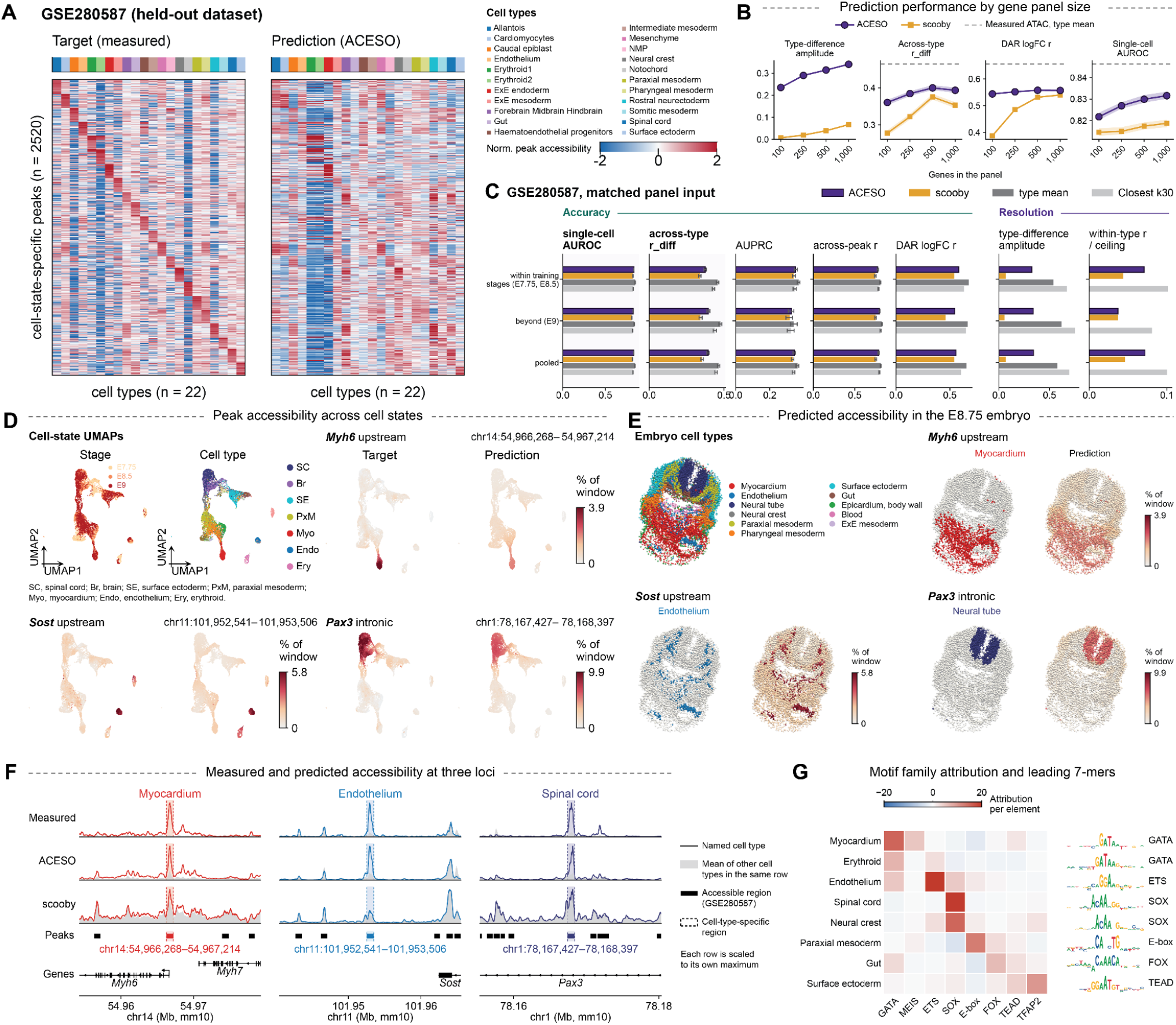
ACESO predicts cell-type-specific and spatially resolved chromatin accessibility from sparse gene panels and DNA sequence. (A) Heatmaps showing measured (left) and ACESO-predicted (right) accessibility of 2,520 cell-type-specific peaks across 22 cell types in a held-out mouse embryo multiome dataset^43^ (GEO: GSE280587; E7.75, E8.5 and E9). Peaks are selected on measured accessibility, up to 120 per cell type, and sorted by the cell type of maximal accessibility. Color represents log2-transformed counts per million, z-scored for each peak across cells within each heatmap. (B) Prediction performance as a function of the number of randomly selected genes in the input panel (100, 250, 500, and 1,000 genes). Counts are down-sampled to MERFISH depth in proportion to panel size (median 21, 50, 105, and 210 counts per nucleus). Type-difference amplitude is the standard deviation of the predicted differences between cell types divided by the standard deviation of the measured differences; across-type r_diff is the correlation between the predicted and the measured difference of each cell type from the mean over cell types; DAR logFC r is the correlation between predicted and measured log fold changes over differentially accessible regions; and single-cell AUROC is the median over nuclei of how well predicted accessibility ranks the peaks in which that nucleus carries an insertion. The dashed line indicates the mean of measured accessibility for each cell type. The shaded region represents a 95% bootstrap confidence interval. (C) Benchmarking of ACESO and scooby on the same 1,000-gene panel input in GSE280587, stratified into stages inside the training range (E7.75, E8.5), a later stage (E9), and all cells pooled. scooby refers to the scooby decoder conditioned on an scVI embedding fitted on full transcriptomes, trained for 15,540 of 43,760 steps and not refitted on panel data. Cell type mean and Closest k30 refer to references that pool measured Tn5 insertions from training nuclei of the same annotated cell type or from the 30 nearest training nuclei based on full-transcriptome RNA, respectively. Metrics for evaluating accuracy and resolution are defined in STAR Methods. Error bars denote 95% bootstrap confidence intervals. (D) UMAP visualization of 9,000 nuclei showing UMAP coordinates defined by the cell state that ACESO receives, colored by embryonic stage and cell type (top left). Measured (Target, left) and predicted (Prediction, right) accessibility of three example peaks upstream of *Myh6* (top right) and *Sost* and in an intron of *Pax3* (bottom). Because most nuclei carry zero or one Tn5 insertion in a single peak, measured values pool each nucleus with its 100 nearest neighbors in state space. Color represents the percentage of insertions in the 197-kb window. (E) Predicted spatial accessibility patterns of the three peaks in an E8.75 mouse embryo profiled by MERFISH with a 480-gene panel (Virtual Embryo Challenge^26^;^21^) (17,885 cells in the full volume; 9,519 cells in the opened view). The embryo is a single three-dimensional volume, and the opened view is the same volume cut open, so that the 9,519 cells are the cells on one side of the cut rather than a separate section. All cells in the opened view are colored by cell type (top left). For each peak, cells of the associated cell type are colored as in the cell-type map, with all other cells in gray (left), and predicted accessibility is shown (right). Cell type annotations were withheld from the model, and MERFISH cells have no measured accessibility. (F) Aggregated chromatin accessibility profiles of the named cell type (colored line) and the mean of the other cell types in the same row (gray shade; in the ACESO and scooby rows, both curves are predictions) in 25-kb windows around the three peaks, measured (top), predicted by ACESO (middle), and predicted by scooby (bottom). Chromatin accessibility tracks are smoothed over nine 32-bp bins and scaled to the maximum of each row. Black bars denote accessible regions in GSE280587, with the cell-type-specific peak in color. The dashed box marks the cell-type-specific region. (G) Attribution scores of transcription factor motif families at cell-type-specific elements for each cell type (left) and contribution-weight logos of the leading 7-mer of each cell type (right). Attribution was calculated as gradient × input of the accessibility of each element in one cell type relative to the other cell types and summed over the sites of each motif family. Color represents attribution per element in units of standard deviation. See also Figures S5and S6 and Table S3.

We evaluated predictions at two levels: accessibility within individual cells and differences between cell types. Given the same thinned panel input, ACESO achieved a median single-cell AUROC of 0.832 across all evaluated stages, compared with 0.819 for scooby, which predicts single-cell accessibility from DNA sequence and a cell embedding. For differences between cell types, we correlated the predicted and measured deviations of each cell type from the mean over cell types. This centered correlation was 0.394 for ACESO and 0.353 for scooby. The amplitudes of predicted lineage differences were 0.341 and 0.067 times the measured amplitude, respectively. The differences predicted by ACESO were therefore about five times as large as those predicted by scooby (Figure 3C). ACESO’s centered correlation from the sparse panel was close to the 0.391 achieved by scooby using full-transcriptome input. Two reference predictors pooled measured insertions, either by cell-type label or by selecting the 30 nearest nuclei, from training nuclei selected using full-transcriptome RNA,. They achieved centered correlations of 0.464 and 0.447, respectively (Figure S5A). At E9, beyond the training-stage range, the centered correlations were 0.396 for ACESO and 0.343 for scooby. From the same sparse panel, ACESO therefore predicted single-cell accessibility and cell-type differences at least as accurately as scooby. Its predicted differences were about fivefold larger, and its accuracy held beyond the training stages. Reference predictors that pool measured accessibility from matched training nuclei remained more accurate.

Individual loci illustrate this difference in predicted amplitude. At the *Myh6* promoter (Figure 3D), measured accessibility was 17.6-fold higher in myocardium than in other cell types. ACESO predicted a 3.7-fold enrichment and scooby a 1.5-fold enrichment (Figure 3F). In the same prediction window, an element between *Il25* and *Cmtm5* was preferentially accessible in neural crest, with enrichments of 10.7-fold in the measured data, 3.1-fold in ACESO and 1.3-fold in scooby (Figure S5F). At both loci, ACESO thus assigned accessibility to the correct lineage, with enrichments smaller than measured but more than twice those predicted by scooby.

We then tested how panel size and RNA depth affected lineage-specific predictions, using the same ACESO model without refitting. We first increased the panel size from 100 to 1,000 random genes, which raised median counts from 21 to 210 per nucleus. The cell-type-centered correlation rose from 0.360 to 0.394 and relative amplitude from 0.235 to 0.341 (Figures 3B and S5B). The 480-gene MERFISH marker panel reached a centered correlation of 0.401 at a median of 114 counts per nucleus (Figures S5Band S5D). This panel was sampled with the same probability as randomly selected panels during mouse encoder training. Reducing the median depth of the 1,000-gene panel from 210 to 28 counts per nucleus changed the centered correlation only from 0.394 to 0.384 (Figure S5E). The centered correlation therefore changed little with the size, composition or depth of the gene panel, so ACESO can predict lineage-specific chromatin accessibility from the genes measured in each experiment.

We next asked how well the predictions resolve individual nuclei. Predicted accessibility profiles of lineage-specific element sets distinguished their corresponding lineages in individual sequenced nuclei with AUROCs of 0.86 to 1.00 (median 0.96; Figure S6B). Within lineages, the estimated ceiling for correlation with measured accessibility was r = 0.24. ACESO with the 1,000-gene panel reached 7% of this ceiling, compared with 10% for both the full-transcriptome scooby model and the 30-neighbor measured-ATAC reference (Figures 3C and S5A). Predictions thus identified the lineage of individual nuclei but, like the reference methods, captured little of the variation among cells of the same lineage.

We applied ACESO directly to RNA profiles measured with the 480-gene MERFISH panel to map predicted accessibility in an E8.75 embryo containing 17,885 measured cells.^26^ Predicted accessibility at the *Myh6* promoter, the element at the *Sost* locus and the *Pax3* intronic element distinguished myocardium, endothelium and neural tube, with AUROCs of 0.995, 0.991 and 0.991, respectively (Figure 3E). For each of these three elements, mean predicted accessibility in MERFISH cells correlated with mean measured accessibility in separately sequenced nuclei across nine shared lineages (r = 0.91, 0.98 and 0.95, respectively; Table S3.13). An E8.5 embryo yielded corresponding AUROCs of 0.996, 0.994 and 0.979 (Figure S6E). For the atlas analysis, we used a whole embryo at E8.75 and dissected hearts from E9.5 onward (Figure S6G). We then scored the 154,808-cell annotated atlas from E8.75 to E12.5 with signatures based on mean predicted accessibility across ten lineage-specific elements. These signatures ranked the expected population first for cardiomyocytes, endothelium, paraxial mesoderm, neural tube and surface ectoderm. For eight of nine lineages, the expected population ranked within the top three of 15 populations. The erythroid signature ranked the expected blood-progenitor population thirteenth (Figure S6F). ACESO therefore maps lineage-specific regulatory elements onto embryonic anatomy from imaging-panel RNA alone, with the erythroid program as the exception.

To identify the sequences underlying predicted differences between lineages, we compared the accessibility ACESO predicted for the same DNA in different cell states. Gradient-times-input attribution mapped the contrast in predicted log accessibility between a lineage and other nuclei to single bases. We applied it to the 60 elements most specific to each lineage, selected based on measured accessibility (Figure 3G). GATA motifs marked myocardial, allantoic and erythroid programs, ETS motifs marked endothelium and hematoendothelial progenitors, E-box motifs marked paraxial mesoderm, and SOX motifs marked neural lineages. FOX motifs marked gut and notochord, while TFAP2 and TEAD motifs marked surface ectoderm (Figures 3G and S6C). These attributions recovered binding motifs of known lineage regulators. The same motif family contributed differently across lineage-specific element sets. Under these motif definitions, mean per-site attribution was 8.8 standard deviations (SD) for ETS in endothelium, compared with values ranging from -1.0 to 2.0 in the other seven displayed lineages. SOX contributed 9.1 SD per site in spinal cord and -2.9 in paraxial mesoderm, and GATA contributed 18.1 in myocardium and -3.3 in spinal cord (Figure 3G; Table S3.14). Variants that create or disrupt these motifs are therefore predicted to have cell-state-dependent effects on accessibility.

Taken together, these results show that ACESO infers lineage-specific chromatin accessibility from the sparse RNA measured by imaging panels. It maps the corresponding regulatory elements onto embryonic anatomy and attributes them to the motifs of known lineage regulators. ACESO thereby adds a predicted regulatory layer to embryos in which chromatin was not measured. Because these predictions are read from DNA sequence, a sequence change should alter accessibility differently in different cell states. We tested this prediction in human cell states by inserting motifs in silico and comparing predicted variant effects with measured accessibility.

### Cellular state and local sequence context jointly determine regulatory variant effects

Interpreting a regulatory variant requires identifying both its molecular effects and the cell states in which those effects arise. We therefore used the ACESO configuration trained on human fetal and adult nuclei to predict how sequence changes from reference to alternate alleles affect local chromatin accessibility or target gene expression across RNA-derived cell states (Figure 4A). We first used in silico motif insertion to test how the same binding sequence affects predicted accessibility across cell states. In 120 elements, each 512 bp long and with low predicted accessibility across all states, we replaced a sequence segment with one or three motif copies and evaluated the edited sequences in 20 cell states. Relative to unedited sequences, three MEF2 sites increased predicted accessibility 6.7-fold in fetal cardiomyocytes and 4.5-fold in adult cardiomyocytes. HNF4 sites gave a 2.7-fold increase in fetal hepatocytes, and ETS sites a 2.1-fold increase in heart endothelium (Figure S8L). The shuffled-motif control also increased predicted accessibility, with three shuffled-motif copies producing 1.2-fold to 1.3-fold increases across states (Figures S8Land S8N). To assess the contribution of motif identity, we used a length-matched random sequence as the reference. Three HNF4 copies then produced a 2.0-fold increase in fetal hepatocytes and three TFAP2 copies produced a 1.4-fold increase in keratinocytes. GATA and SOX insertions produced gains similar to those produced by random sequences of the same length in cardiomyocytes and neurons, respectively (1.09-fold and 1.03-fold; Figures S8M–S8O). Thus, predicted accessibility responses to the same sequence edit differed across cell states, and gains relative to length-matched random sequence varied among motifs.

**Figure 4.**
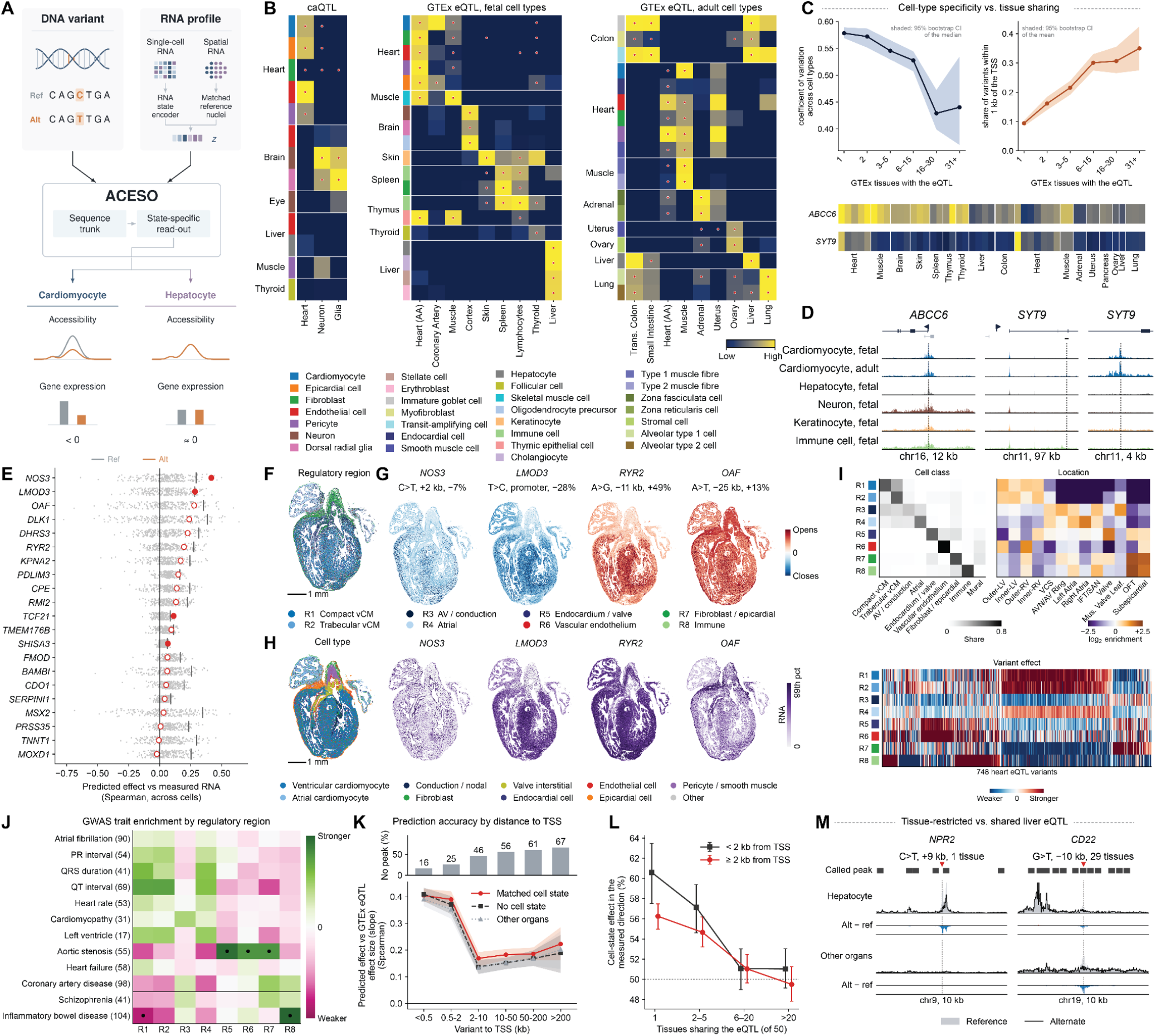
ACESO predicts how the effects of DNA variants on chromatin accessibility vary across cell states. (A) Schematic of cell-state-specific variant-effect prediction with ACESO. The reference and alternate alleles of a variant are scored together with a cell state (z), derived from RNA: the state computed by the encoder for sequenced nuclei, or the mean state of the nearest corpus nuclei for imaged cells. A shared sequence trunk and a state-specific readout predict accessibility and gene expression in each cell state. In the example, the alternate allele (orange) lowers accessibility and expression relative to the reference (gray) in cardiomyocytes but not in hepatocytes. (B) Heatmaps showing agreement between predicted and measured variant effects for cell types of the corpus (rows, grouped by organ) and QTL sets (columns), each the tissue in which the variants were mapped. Left, chromatin accessibility QTLs of heart, neurons, and glia; middle and right, fine-mapped GTEx eQTLs found in a single tissue, scored in fetal (middle) and adult (right) cell types. Values are Pearson correlations after removal of row and column means. A red dot marks a cell type whose correlation exceeds the mean of the other cell types in that column (95% bootstrap over variants); in the eQTL blocks dots are restricted to columns of the row’s own organ. (C) Variants are grouped by the number of GTEx tissues in which each was fine-mapped as an eQTL. The upper left panel shows how much each variant’s predicted effect varies across cell types, measured by the coefficient of variation. The upper right panel shows the fraction of variants within 1 kb of the transcription start site. Lines show group means, and shading indicates 95% bootstrap confidence intervals. The lower panels compare predicted effects across all cell types for two eQTLs, one detected in many GTEx tissues (*CAND2*) and one detected in a single tissue (*SYT9*). (D) Aggregated predicted accessibility in six cell types with a promoter variant of *ABCC6* or a distal variant 73 kb from *SYT9* (full locus and 4-kb view). Dashed lines indicate the variant, and tracks are scaled to the maximum of each track. (E) Correlation between predicted variant effects and target gene expression across fetal heart cells. For each of 21 heart variants, we calculated the Spearman correlation between its predicted effect and the expression of each of 238 genes across 228,635 cells. Expression was measured by MERFISH in a human heart at 13 weeks post-conception.^16^ The variants included 17 GTEx heart eQTLs with target genes on the panel and 4 heart caQTLs. Red points show the correlation for the target gene, and gray points show correlations for the other 237 genes. Black bars mark the 95th percentile of those 237 correlations. Filled red points indicate target genes whose correlations exceed that threshold. (F) Spatial visualization of regulatory regions R1–R8. Regulatory regions are defined by clustering the cells of the section by their predicted response to 748 heart eQTL variants. Scale bars, 1 mm. (G) Predicted accessibility changes (alternate minus reference allele) for the eQTL variant of each gene. Titles indicate the base change, the distance to the TSS, and the median relative change. (H) Spatial visualization of cell types (ten classes from the authors’ annotation) and measured RNA of four target genes on one section (79,891 cells). (I) Heatmaps for the distribution of cell classes and anatomical locations across regulatory regions (top). Color represents the share of each cell class (left) and the log2 enrichment in each anatomical location (right). Bottom, heatmap showing the effect of the 748 variants (columns, grouped into six programs) in each region relative to the average cell. (J) Heatmap showing the preference of GWAS lead variants of each trait for each regulatory region relative to GWAS variants in general. Values are z-scores against 2,000 permutations of trait membership. Ten cardiac traits are shown above the line and two non-cardiac traits below. Dots denote q *<* 0.05; p values were corrected using the Benjamini-Hochberg procedure for multiple tests. (K) Top, share of fine-mapped GTEx eQTL variants outside every annotated accessible region, by distance to the TSS. Bottom, Spearman correlation between predicted effect and measured eQTL effect size (slope) as a function of distance to the TSS. Red line: the cell states of the tissue (red); black line: nuclei drawn at random regardless of cell type (No cell state); gray line: the cell states of other organs. 11,097 variants in 19 tissues are used in this study. The shaded region represents a 95% bootstrap confidence interval. (L) Line plot of the share of variants whose cell-state-specific effect (own organ minus other organs) matches the direction of the measured eQTL. The x-axis is the number of GTEx tissues (of 50) sharing the eQTL. Black line: variants within 2 kb of the TSS; red line: 2 kb or farther from it. The dashed line indicates no contribution, and error bars denote 95% bootstrap confidence intervals. (M) Genome tracks show aggregated predicted chromatin accessibility at two liver eQTLs, one tissue-restricted (*NPR2*) and one shared (*CD22*). The tracks compare hepatocytes with cell types from all other organs. Gray and black tracks show predictions for the reference and alternate alleles, respectively. A separate track shows the difference between alleles. Called peaks appear at the top, and triangles mark variant positions. See also Figures S7and S8 and Table S4.

We next tested whether cell-state matching improved agreement with measured effects at chromatin accessibility quantitative trait loci (caQTLs). Predicted accessibility changes agreed most closely with measured effects in cell states from the corresponding tissue. Across 256 caQTLs from induced pluripotent stem cell (iPSC)-derived cardiovascular progenitor cells, Pearson correlations ranged from 0.61 to 0.65 in five fetal heart states, compared with 0.58 for randomly sampled nuclei and 0.43 to 0.53 in other states (Figures 4B and S7C). Predictions in fetal neural states also correlated with measured effects of fine-mapped caQTLs from adult neurons and glia (r = 0.53–0.66; Figure 4B). We then tested whether this tissue correspondence extended to gene expression, comparing predicted changes in target gene expression with reported slopes for GTEx eQTLs fine-mapped in exactly one tissue. For liver eQTLs (n = 157), predicted and measured effects correlated at 0.33 to 0.36 in fetal liver states and negatively in 19 of the 20 other fetal states (-0.34 to -0.07). For heart eQTLs (n = 202), correlations ranged from 0.32 to 0.33 in fetal heart states (Figures 4B and S7A). After centering correlations by cell state and tissue, matched state-tissue pairs had higher agreement than unmatched pairs in fetal states (0.12 versus -0.02) and adult states (0.09 versus -0.01). The fetal correlation matrix showed organ-specific patterns, while the adult matrix showed shared patterns among related epithelial and muscle states across organs (Figure S7A). Predicted allelic effects on accessibility and expression therefore agreed best with measured QTL effects when scored in cell states of the tissue in which the QTLs were mapped.

We then asked whether the cell-state specificity of a predicted effect reflects how widely the eQTL is shared across tissues. Indeed, eQTLs fine-mapped in more tissues showed more consistent predicted expression-effect magnitudes across cell states and were more frequently located near promoters. For 7,194 variant–gene pairs, we computed the coefficient of variation of absolute predicted expression effects over 47 cell states. Its median decreased from 0.58 for single-tissue eQTLs to 0.43–0.44 for eQTLs shared by more than 15 tissues. The fraction of eQTLs located within 1 kb of the target-gene TSS rose from 9.4% for single-tissue eQTLs to 35.0% for those shared by at least 31 tissues (Figure 4C). Tissue-matched cell states yielded higher correlations between predicted accessibility changes and measured expression effects of distal eQTLs. Spearman correlations for matched states versus randomly sampled nuclei were 0.17 versus 0.14 at 2–10 kb from the TSS, and 0.18 versus 0.15 at 10–50 kb (Figure 4K). One example is a liver-only eQTL 9 kb from the *NPR2* TSS, where the variant lies outside annotated accessible regions. The alternate allele weakened the match to an NR1I3 motif, and its predicted accessibility effect was -0.94 (log2 fold change) in hepatocytes versus +0.04 averaged across states from other organs. By contrast, an eQTL 10 kb from the *CD22* TSS, shared by 29 tissues, had predicted accessibility effects of -0.42 in hepatocytes and -0.62 averaged across cell states from other organs. For the *NPR2* element, measured ATAC signal was enriched over local background in fetal and adult liver. For the *CD22* element, it was enriched in 19 of 22 organ-age groups (Figures 4M and S7E; Table S4.8). Thus, the cell-state specificity of predicted effects mirrored the tissue sharing of the corresponding eQTLs, and matching the cell state improved agreement with measured effects for distal variants.

We next asked whether the predicted accessibility effects of trait-associated variants were enriched in specific cell states, extending the analysis beyond molecular QTLs. We scored 2,862 lead variants associated with 11 cardiac traits, schizophrenia and inflammatory bowel disease in 188 cell states of 19 organs. We quantified enrichment for the ten cardiac and two non-cardiac traits with at least 15 scored variants. For each trait, we compared mean absolute predicted effects with those for variants associated with all other traits in the same cell state (Figures S8C and S8E). QT-interval variants had their highest enrichment scores in adult and fetal heart cardiomyocytes (*z* = 4.7 and 4.5), whereas PR-interval variants (PR interval reflects atrioventricular conduction) had enrichment scores of 3.6–3.9 in epicardial cells, cardiomyocytes and heart endothelium. Aortic stenosis variants had their highest enrichment scores in fibroblast and stromal cell states across the uterus, fallopian tube and muscle (*z* = 3.7–4.0; Table S4.10). Inflammatory bowel disease variants were most enriched in myeloid cells of the colon and immune cells of the spleen (3.7 and 3.5). At the organ level, the heart ranked first among 19 organs for the PR interval and second for the QT interval. For the seven remaining cardiac traits, the heart ranked between 7th and 15th, and no cell state exceeded *z* = 2.3 (Figure S8D; Table S4.10). Predicted effects of trait-associated variants were thus enriched in expected cell states for the QT (reflects ventricular depolarization and repolarization) and PR intervals and for inflammatory bowel disease, whereas aortic stenosis variants pointed to fibroblast and stromal states outside the heart. The remaining cardiac traits showed no clear cell-state preference.

Taken together, these analyses show that the predicted effect of a regulatory variant depends on both the sequence it alters and the cell state in which it is read. Agreement with measured QTL effects was closest in cell states of the tissue of origin. Conditioning sequence prediction on cell state thus moves variant interpretation from the tissue in which an association was mapped toward the cell states in which the effect arises. These cell states do not specify where in an organ the responding cells reside. We addressed this next by mapping variant effects onto the human fetal heart.

### Cell-state-specific variant effects reveal the regulatory architecture of the human fetal heart

Having compared predicted variant effects across cell states, we next asked where those effects map within the heart, assigning an ACESO cell state inferred from RNA to each cell in an imaged human fetal heart. MERFISH measured 238 genes in 228,635 cells across three sections at post-conception week (PCW) 13, representing 27 annotated populations and 13 anatomical communities (Figures 4H and S8A; Table S4.3). After calibrating expression for each gene against fetal heart nuclei in the reference atlas, we assigned each cell the mean state of its 30 nearest reference nuclei (Figure S1F). Every imaged cell thereby received an RNA-derived state in which variants could be scored.

Scoring bulk-tissue heart eQTLs at cellular resolution revealed spatially distinct patterns of predicted accessibility effects. A variant 2 kb from the *NOS3* TSS showed a median predicted accessibility change of -7%, with the largest decrease in blood endothelial cells. By contrast, *NOS3* RNA was highest in atrial endocardium. Predicted effect magnitude correlated with *NOS3* RNA at both the single-cell level (Spearman *r* = 0.42) and the population level across 27 populations (0.89; Figures 4E, 4G and 4H). Variants at *LMOD3* and *RYR2* showed their largest predicted effects in proliferating ventricular cardiomyocytes, whereas the largest predicted effect of a variant near *OAF* occurred in pericytes. We examined 21 variants: 17 heart eQTLs with target genes in the panel and four caQTLs near panel genes. For 11 of them, the corresponding target gene ranked among the top 20% of the 238 genes by correlation with predicted effect magnitude. For four variants, this correlation exceeded the 95th percentile of correlations across the other panel genes (Figures 4E and S7F; Table S4.4). To assess whether the implicated elements and genes covaried in measured data, we compared chromatin accessibility and RNA expression across metacells constructed from 120,254 fetal heart nuclei. At 12 of the 21 loci, among all genes within 250 kb of the variant, the panel gene was the one whose expression correlated most strongly with accessibility of the element overlapping or nearest to the variant (Figures S8Jand S8K). Thus, scoring heart eQTLs in individual imaged cells assigned their predicted effects to specific cardiac populations. For about half of the variants, these effects tracked expression of the target gene. Measured chromatin and RNA linked the variant-containing element to that gene at a similar fraction of loci.

We next asked whether the predicted responses to heart eQTL variants could recover the anatomical organization of the heart. Of 1,694 fine-mapped heart eQTL variants, 748 met the predicted-effect threshold. We clustered cells by their predicted responses to these variants using k-means, withholding both spatial coordinates and cell-type labels. The eight resulting clusters occupied distinct anatomical regions (Figures 4F and 4I). Although the seven-type fetal heart reference has a single cardiomyocyte class, clustering cells within it on responses predicted from RNA-derived states distinguished the compact ventricular wall (R1), trabecular and proliferating myocardium (R2), and atria (R4) (Figure S7B; Table S4.5). R3 contained cardiomyocytes associated with multiple anatomical regions, including the atrioventricular junction and conduction system. The other regions corresponded to endocardium and valves (R5), coronary endothelium (R6), fibroblasts and epicardium (R7), and immune cells and lymphatic endothelium (R8). These regional patterns recurred across all three sections. The fraction of cells assigned to each of six of the eight regions varied by no more than 4.1 percentage points between sections (Figure S8A). We then grouped the variants into six programs according to their predicted effects across the eight regions. The largest comprised 310 variants whose predicted effects were strongest in ventricular myocardium (R1 and R2). The other programs favored vascular, stromal, immune or nonimmune regions (Figure 4I). Predicted variant responses alone therefore partitioned the fetal heart into regulatory regions that followed its anatomy, including subdivisions within a single cardiomyocyte class.

We next asked whether the regulatory regions identified from heart eQTL responses could resolve the spatial distribution of predicted effects of trait-associated variants within the heart. Of 2,862 trait-associated variants, 675 met the threshold for predicted effects in cardiac cells. For ten cardiac and two other traits, we compared the mean standardized regional effect of each trait’s variants with the mean across all variants that met the threshold, assessing significance with 2,000 permutations of trait membership (Figures 4J, S8Eand S8F; Table S4.7). Aortic stenosis variants (n = 55) showed higher standardized regional effects in endocardium and valves (R5; z = 3.8, q = 0.032), fibroblasts and epicardium (R7; z = 3.2, q = 0.038), and coronary endothelium (R6; z = 3.2, q = 0.038). QT-interval variants (n = 69) also showed positive standardized effects in ventricular myocardium, although neither region met a 5% false discovery rate threshold (R1 and R2, z = 2.9 and q = 0.06 for each). Inflammatory bowel disease variants showed a higher standardized regional effect in the immune region (R8; z = 4.1, q = 0.032) (Figures 4J and S8I). These anatomical patterns were consistent with the enrichment of predicted effects across the atlas in fibroblasts for aortic stenosis variants and in cardiomyocytes for QT-interval variants. Spatial mapping additionally localized aortic stenosis-associated effects to the endocardium and valves (Figures 4I and S8D). Thus, variants associated with adult aortic valve disease showed their strongest predicted effects in developing endocardial, valvular, stromal and vascular compartments of the human fetal heart at PCW 13.

Taken together, these results show that predicted variant effects, scored in each cell of an imaged organ, recover the anatomy of the human fetal heart. They also place trait-associated variants in the compartments where their effects are predicted to be strongest. Spatial mapping thereby connects genetic associations to the developing cardiac structures in which the variants are predicted to act, a resolution that tissue-level QTL maps do not provide. The regional differences within a single reference cardiomyocyte class prompted a broader question: does chromatin accessibility also vary along continuous axes of RNA-derived cell state within a cell type?

### DNA sequence encodes chromatin accessibility and its responsiveness to continuous changes in cellular state

We next asked whether DNA sequence could predict how the accessibility of individual regulatory elements varies along continuous axes of RNA-derived cell state within a cell type. We analyzed paired single-nucleus RNA-seq and ATAC-seq data from the left ventricles of six pediatric hearts. Three had endocardial fibroelastosis (EFE; 8, 22 and 34 months, Figure 5A) and three were controls (7 weeks, 6 and 7 months). Of 11,018 endothelial nuclei, 9,005 were assigned to six RNA states: capillary, venous, arterial, angiogenic, endocardial and lymphatic (Figures S9Cand S9D; Table S5.6). For each of four programs (arterial, venous, angiogenic and endocardial), we defined an RNA axis whose score is the difference between the mean log-normalized expression of 12 program-specific marker genes and that of the 12 capillary marker genes, placing each nucleus along a continuum relative to the capillary program (Figure 5B; Table S5.1). Endothelial nuclei in EFE hearts shifted toward the arterial program relative to controls: taking the 90th percentile of arterial scores in the pooled controls as a cutoff, 7–15% of endothelial nuclei in control hearts and 40–66% in EFE hearts exceeded it. In the clustering analysis, capillary nuclei accounted for 58–69% of endothelial nuclei in controls and 34–51% in EFE hearts. Arterial nuclei accounted for 2–3% and 10–14%, respectively (Figures 5C and S9E). Endothelial nuclei thus occupied a continuum between capillary and arterial RNA programs, and EFE hearts were shifted toward the arterial end. This continuum provided a within-cell-type axis on which to test sequence-based prediction.

**Figure 5.**
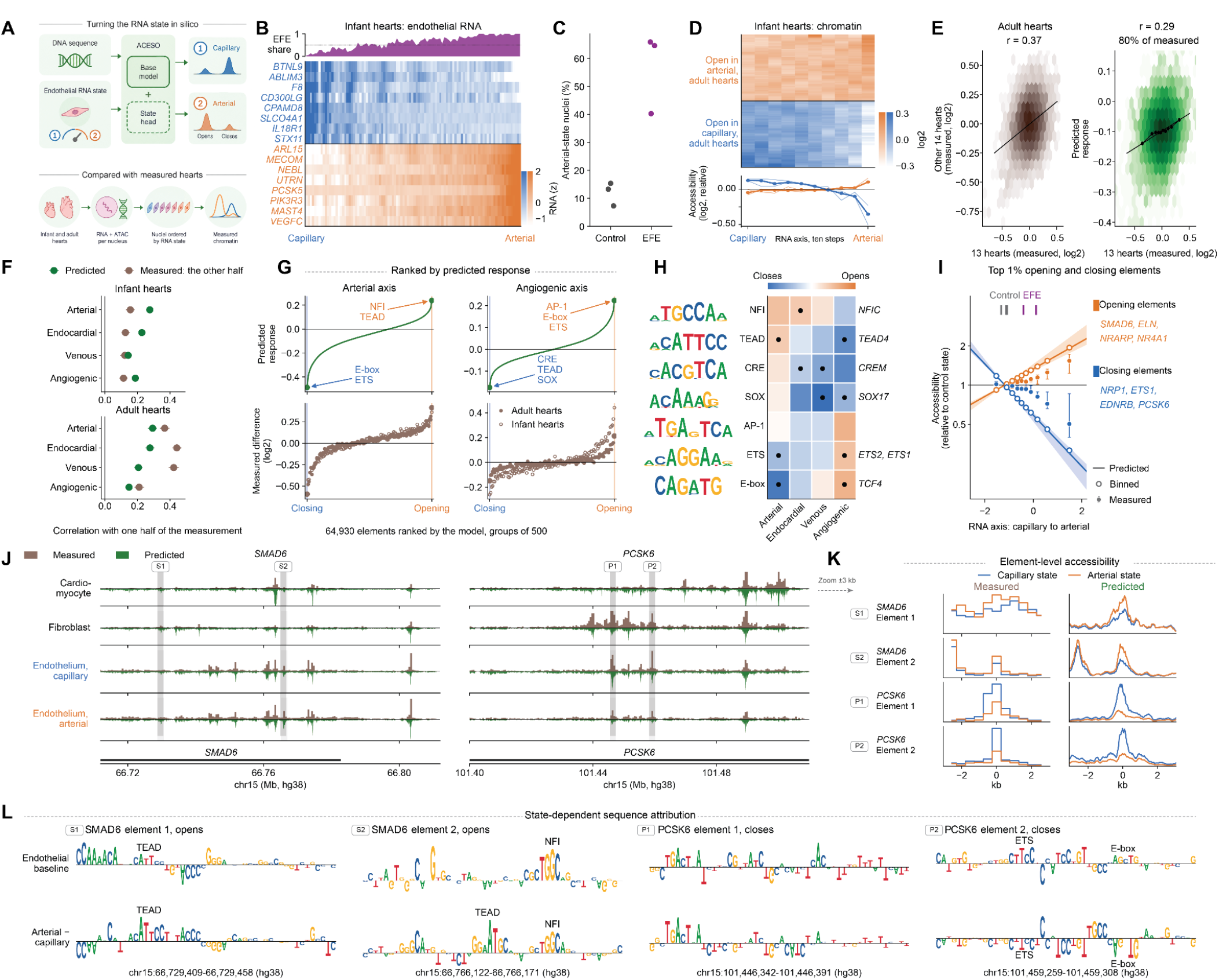
ACESO predicts cell-type-specific regulatory element responses to changes in RNA state. (A) Schematic of in silico RNA state perturbation along the capillary-to-arterial endothelial cell axis, with DNA sequences held fixed. A linear state-response head on ACESO’s frozen sequence representations predicts accessibility changes at each regulatory element. Predictions are compared with measurements from heart tissue. (B) Heatmap showing RNA of capillary genes (top) and arterial genes (bottom) in 11,018 endothelial nuclei of six infant hearts (three with endocardial fibroelastosis [EFE] and three controls).^34^ The x-axis is the capillary-to-arterial RNA axis in 100 quantile bins. Expression values are scaled for each gene. The strip above shows the share of EFE nuclei in each bin, with the two groups weighted to equal size. (C) Dot plot of the percentage of endothelial nuclei beyond the 90th percentile of the arterial axis score of the control hearts. Each dot represents an infant heart. Gray dots: control hearts; purple dots: EFE hearts. (D) Heatmap showing measured accessibility of endothelial nuclei of the infant hearts in ten steps from capillary to arterial, at the 200 elements that open most (top) and the 200 that close most (bottom) between arterial-low and arterial-high nuclei of 27 adult hearts. Nuclei with matched donor proportions and RNA sequencing depth are grouped into steps or pseudotime bins. Color represents measured accessibility relative to the mean of each element over the ten steps. Bottom, line plot of the mean accessibility of each element set per step. Orange line: the 200 elements that open most; blue line: the 200 elements that close most; thin lines: the two donors with the most nuclei, shown separately. (E) Two-dimensional density plots of accessibility differences between arterial-high and arterial-low endothelial nuclei. Left: measurements from the other 14 adult hearts (y-axis) are compared with those from 13 adult hearts (x-axis) (r = 0.37); Right: model predictions (y-axis) compared with the same measurements from 13 adult hearts (x-axis) (r = 0.29, 80% of the measured correlation). Plots include 6,503 512-bp elements (the best-covered tenth), and black straight lines indicate the linear regression, and in the right plot, the black curve connects the means of deciles of the measured difference in the 13 hearts. (F) Reproducibility benchmark dot plot of the correlation with one half of the measurement for four endothelial cell types, in the infant hearts (halves of the nuclei) and the adult hearts (halves of the hearts). Green dots: the prediction; brown dots: the other half of the measurement.Error bars denote 95% bootstrap confidence intervals over elements. (G) Rank plots of the predicted response (top) and the measured (bottom) accessibility difference between axis-high and axis-low endothelial nuclei for the arterial (left) and angiogenic (right) axes. The x-axis is all 64,930 open elements ranked by the predicted response to each axis, in groups of 500. Filled dots: the adult hearts; open dots: the infant hearts. The first and last groups, the 500 closing and the 500 opening elements analyzed in (H), are shaded, and arrows indicate motif families found in them. (H) Contribution-weight logos (left) and heatmap of attribution scores (right) of seven motif families on four endothelial RNA axes. For each cell-state axis, we identified exact motif matches within 1,000 regulatory elements. We calculated gradient × input attribution across the seven core bases of each motif. Attribution scores were expressed in standard deviation (SD) units. Color represents whether a site pushes the element open (orange) or closed (blue) as the axis rises. Dots denote motifs with an attribution of at least 1 SD whose transcription factor family includes a member with RNA changing in the same direction along the axis (|log2| ≥ 0.25), and these members are named on the right. (I) Line plot of the predicted accessibility of the 1% of elements that open most and the 1% that close most along the arterial axis, relative to the mean control endothelial state. Orange: the 649 elements that open most; blue: the 649 that close most. Lines are medians of the prediction and shading the 10th to 90th percentiles. Open circles are the same prediction averaged over the nuclei of each step, binned as the measurement is. Filled points are measured accessibility of the same element sets in endothelial nuclei at one of ten steps along the axis, with 95% bootstrap intervals over donors; they pool the five hearts with enough endothelial nuclei to fill ten steps, the sixth contributing 83 nuclei. Ticks above indicate the mean axis position of the endothelial nuclei of each infant heart. Gene names indicate examples of genes next to which several elements of each set lie (SMAD6, 9; ELN, 8; NRARP, 4; NR4A1, 4; PCSK6, 4; NRP1, 3; ETS1, 3; EDNRB, 3). (J) Genome tracks of aggregated measured (brown, up) and predicted (green, down) accessibility at *SMAD6* (left; chr15:66,712,000–66,812,000, hg38), whose intronic elements open along the arterial axis, and at *PCSK6* (right; chr15:101,400,000–101,510,000), whose intronic elements close, in cardiomyocytes, fibroblasts, and endothelium in the capillary and the arterial state. Measured accessibility is shown in 512-bp tiles (insertions per million), with the endothelial rows pooling the adult and the infant hearts, and predicted accessibility is shown in 32-bp bins. Shaded columns mark the four elements analyzed in (K) and (L) (S1 and S2 at *SMAD6*, P1 and P2 at *PCSK6*). (K) Line plots of the measured (left) and predicted (right) accessibility of the numbered elements in (J) (S1, S2, P1, P2; ±3 kb). Blue line: the capillary state; orange line: the arterial state. The ratio of arterial to capillary accessibility, measured and predicted, is 1.37 and 1.48 (*SMAD6* element 1), 1.48 and 1.60 (*SMAD6* element 2), 0.44 and 0.36 (*PCSK6* element 1), and 0.47 and 0.43 (*PCSK6* element 2). (L) Sequence logos of the per-base attribution at the four numbered elements in (J) (S1, S2, P1, P2), 50 bp around the bases that carry the response. Top row, endothelial baseline (gradient × input of the log predicted accessibility at the mean endothelial state); bottom row, change from the capillary to the arterial state (gradient × input of the state response multiplied by the axis distance between the two groups). Each row is shown on its own scale, and named sites indicate motif families in (H). See also Figure S9 and Table S5.

Endothelial chromatin accessibility changed along the capillary-to-arterial RNA axis within individual hearts. Within each of 27 adult heart samples from the reference corpus, accessibility contrasts between nuclei with high and low arterial scores were calculated at matched RNA depth. Across the 6,503 best-covered elements, contrasts estimated from one half of the adult heart samples correlated with those from the other half (*r* = 0.37; Figure 5E). We then asked whether the elements with the largest accessibility changes in adult hearts showed similar patterns in the six pediatric hearts. We ranked pediatric endothelial nuclei by arterial score within each donor and RNA-depth stratum and grouped them into ten bins with matched donor composition. Relative to each element’s mean accessibility across the ten bins, accessibility for the 200 elements with the largest decreases in adults fell to 0.72 times the mean in the final bin. For the 200 elements with the largest increases, accessibility changed little through the seventh bin before rising to 1.11 times the mean in the final bin (Figure 5D). These graded changes motivated the development of a model that predicts, from DNA sequence, the slope of each element’s accessibility response along the RNA axis.

To predict how individual regulatory elements respond to RNA-derived cell states, we added a linear state-response head on top of ACESO’s sequence representation. For each RNA axis, the head predicts an element-specific slope *S* in log accessibility from DNA sequence. At position *a* along the RNA axis, predicted accessibility is given by the baseline accessibility at a = 0 multiplied by exp(*a S*). The head is trained on the distribution of insertions across groups of nuclei within the same donor and lineage (Figure 5A). We adapted the sequence representation using four pediatric hearts and fitted the head with within-donor contrasts from the two EFE hearts. Two additional hearts, one control and one EFE, were held out for evaluation. Two genomic folds were excluded from weight fitting, with one reserved for penalty selection (STAR Methods). This design allows the response of any element to a shift in cell state to be predicted from its sequence alone, and evaluated on hearts and genomic regions withheld from fitting.

We tested the model in 27 adult heart samples profiled independently and excluded from fitting the response head. Across individual regulatory elements, the mean correlation between predicted arterial responses and responses measured in each half of the cohort was 0.29, approximately 80% of the correlation between the two halves (0.37). Across the four endothelial axes, the head reached 49–80% of the corresponding adult split-half correlations (Figures 5E and 5F; Tables S5.2 and S5.10). To assess whether the model captured broader trends, we ranked all 64,930 open elements by predicted arterial response and averaged the responses within groups of 500. Across successive groups of 500 elements, the correlation between predicted and measured responses was 0.97 in adult hearts and 0.99 in pediatric hearts (Figure 5G). For the interstitial-to-fibroelastic axis in fibroblasts, the mean correlation of predicted responses with each of the two measured half-sample responses was 0.11, against a split-half correlation of 0.15 across 40 adult heart samples (Figures S9Iand S9J). Thus, in hearts not used for fitting, sequence-based predictions recovered a large share of the reproducible element-level response along RNA axes in both endothelial cells and fibroblasts.

With DNA sequence held fixed, ACESO predicts accessibility at any position along a continuous RNA axis. Across ten arterial-axis bins, measured and predicted log-accessibility profiles correlated at *r* = 0.95 for the 649 elements predicted to open most and *r* = 0.94 for the 649 predicted to close most. In the most arterial bin, measured accessibility relative to the control endothelial state mean was 1.5-fold for the opening set and 0.50-fold for the closing set, compared with predicted values of 1.9-fold and 0.30-fold (Figure 5I). Mean endothelial scores on the arterial RNA axis were 1.1 SD higher in EFE hearts than in controls. At the mean position of EFE endothelial cells along the RNA axis, measured accessibility was 1.12 times the control level for opening elements and 0.87 times the control level for closing elements. Sites near *SMAD6*, *ELN*, *NRARP* and *NR4A1* belonged to the opening set, whereas those near *PCSK6*, *NRP1*, *ETS1* and *EDNRB* belonged to the closing set (Figure 5I). The model captured the direction of change for both sets but overestimated the magnitude at the arterial extreme. A direct comparison of the three EFE hearts with the three controls revealed accessibility differences across cell types that were distinct from the predicted endothelial response. The arterial axis therefore describes one component of the variation among endothelial cells and cannot account for the full difference between EFE and control hearts.

Sequence attribution identified several motif families with opposite contributions to the predicted arterial and angiogenic responses. NFI and TEAD motifs showed positive attribution scores for the arterial response and negative scores for the angiogenic response. The E-box and ETS motifs showed the opposite pattern. Across all 64,930 elements, the predicted arterial and angiogenic responses were anticorrelated (*r* = -0.73; Figures 5G and 5H). In silico insertion of NFI sites into 120 elements without a predicted response increased the predicted arterial-response slope (*S)* of these elements by 0.030 for one site and 0.135 for three, whereas shuffled sites changed it by -0.013. With three NFI sites, 85% of the edited elements ranked in the top 10% of all elements. Removing NFI sites from the 120 elements with the largest predicted opening responses reduced the predicted arterial-response slope by 21%, compared with 13% when the same number of other bases was replaced (Figures S9L–S9N). Both measured and predicted accessibility increased with arterial axis position at two intronic *SMAD6* elements and decreased at two intronic *PCSK6* elements (Figures 5J and 5K). At the second *SMAD6* element, the NFI half-site had a positive baseline attribution score, while NFI and TEAD sites had positive arterial-response attributions. At the second *PCSK6* element, ETS and E-box sites showed positive baseline attribution scores but negative arterial-response attribution scores (Figure 5L). Motif sites therefore carried two separable attributions: one for baseline accessibility and one for the response along the arterial axis.

These two attributions are derivatives of the same predictive function. The baseline attribution is the first-order sensitivity of predicted accessibility to each base, the sequence counterpart of the Jacobian of the RNA velocity vector field in Dynamo.^30^ Dynamo predicts how the velocity of each gene changes when the expression of one gene is perturbed, whereas ACESO predicts how accessibility changes when one DNA base is altered. The arterial-response attribution is a mixed second-order derivative with respect to sequence and RNA state, measuring how each base modulates the sensitivity of accessibility to a change in cell state. ACESO thus distinguished sequence contributions to baseline accessibility from those governing accessibility changes along the RNA axis (STAR Methods).

Taken together, these results show that the response of a regulatory element to a continuous change in cell state is encoded in its DNA sequence. This response can be predicted, validated in independent hearts and attributed to specific motifs. ACESO thereby extends from discrete cell types to graded state changes within a cell type, such as the arterial shift of endothelial cells in EFE. It also separates the sequence features that set baseline accessibility from those that govern its change. Having related sequence to cell state in pediatric and adult human hearts, we next asked in which embryonic lineages human cardiac variants are predicted to act.

### Conserved embryonic regulatory programs enable spatiotemporal mapping of human cardiac variant effects

Interpreting human cardiac variants during heart formation requires identifying the developing cell lineages in which their regulatory effects arise. We therefore used lineage programs from developing mouse embryos to predict the effects of human cardiac variants across developmental lineages. The mouse embryo atlas comprises 226,083 cells profiled using MERFISH with a 480-gene panel, spanning development from the cardiac crescent (E7.8) to the four-chambered heart (E12.5).^26^ The specimens shown span whole embryos up to E8.75 and dissected hearts from E9.25 onward (Figures 6B and S10A). The earliest human training samples were collected at PCW 10, after the initial stages of heart formation. To study earlier stages, we kept the human-trained sequence representation fixed and fitted a linear readout to measured chromatin accessibility in 29 mouse embryonic populations spanning E7.5 to E8.75. To map these predictions to individual atlas cells, we calibrated each cell’s RNA counts. We then weighted the population-specific predictions by the fraction of each population among its 30 nearest sequenced mouse nuclei (Figure 6A). At the measured coordinates, the dominant programs inferred from the 480-gene MERFISH panel delineated the heart tube and its endocardial lining, the somites, the gut and the neural tube (Figure 6E). A readout fitted on mouse embryonic chromatin thus assigned lineage programs to individual cells of the imaged embryos. These programs provided the cell states in which human sequences and variants were then scored.

**Figure 6.**
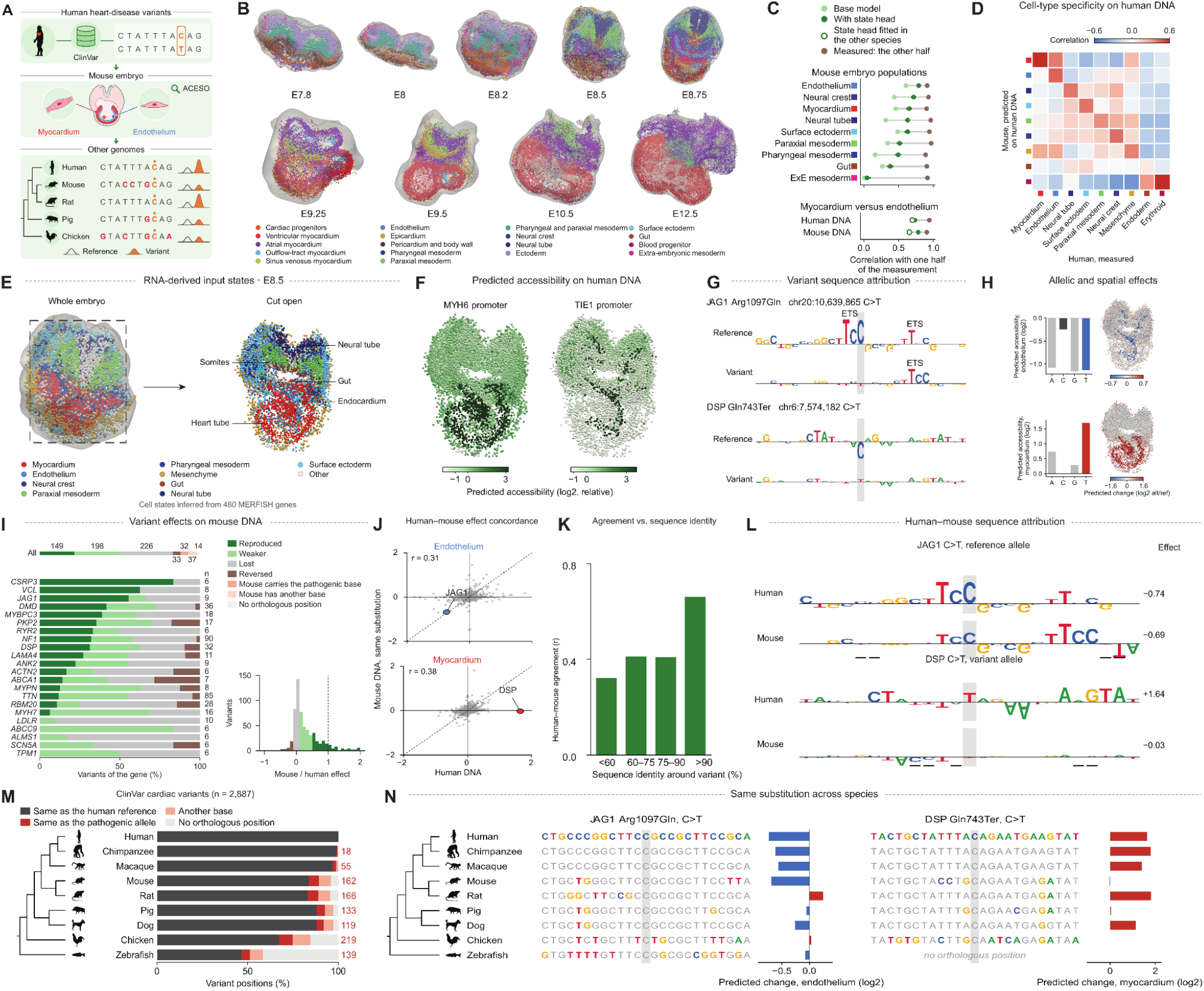
ACESO maps human cardiac variant effects across embryonic cell states and species. (A) Schematic of scoring human cardiac variants from ClinVar in cell states of the mouse embryo and of placing the same substitution in the genomes of other species. (B) Three-dimensional visualization of MERFISH-profiled mouse embryos from E7.8 to E12.5, one embryo per stage, colored by cell type.^26^ Each cell is shown at its three-dimensional position inside a surface mesh of the embryo. (C) Dot plot of the correlation of predicted accessibility with one half of the measurement for nine populations of the mouse embryo (top) and for the myocardium-versus-endothelium difference on human and mouse DNA (bottom). Mouse chromosomes 8 and 9 were withheld from every fit, and cell states are taken from MERFISH cells. Light green dots: the base model; dark green dots: the base model with the state head; brown dots: the other half of the measurement. Bottom, filled dots: the state head fitted in the same species on other DNA; open dots: the state head fitted in the other species. Human measurements are from fetal hearts and mouse measurements from embryos. Green lines denote 95% bootstrap confidence intervals. (D) Heatmap showing the correlation between the predicted specificity of mouse embryo populations on human DNA (rows; state head fitted on mouse) and the measured specificity of human fetal populations (columns) across well-covered human tiles. Mouse populations with the same human counterpart are grouped and averaged. (E) Three-dimensional visualization of the E8.5 mouse embryo (whole, left; cut open, right), each cell colored by the population most frequent among its 30 nearest mouse multiome nuclei. The cell-state input to ACESO is not that label but the composition over the populations of those 30 neighbours, inferred from the 480-gene MERFISH panel. (F) Spatial visualization of the predicted accessibility of the human *MYH6* promoter and *TIE1* promoter (512 bp) in each cell of the cut-open embryo in (E). Color represents log2 accessibility relative to the other cells of the embryo. (G) Sequence logos of the per-base attribution (±14 bp) around two ClinVar coding variants with cardiac phenotypes, *JAG1* Arg1097Gln (chr20:10,639,865 C*>*T; Alagille syndrome; conflicting classifications) in endothelium and *DSP* Gln743Ter (chr6:7,574,182 C*>*T; arrhythmogenic cardiomyopathy; pathogenic) in myocardium, with the reference (top) and variant (bottom) allele. The variant position is shaded, and motif names (e.g., ETS) indicate high-attribution sites. (H) Bar plots of the predicted chromatin accessibility of the input sequence with each of the four possible nucleotides at the variant position (left) and spatial distribution of the predicted accessibility change caused by the C→T substitution across individual cells of the cut-open embryo in (E) (right). Color indicates the predicted log_2_ fold change in accessibility between the alternate (T) and reference (C) alleles. (I) Stacked bar plots of the outcomes when the human substitution is placed at the orthologous position of mouse DNA, for the 689 variants with a predicted human effect (|log2 alt/ref| ≥ 0.3 in the strongest population). Top, all 689 variants: 606 have the human reference base in mouse and were scored (149 reproduced, 198 weaker, 226 lost and 33 reversed); the remaining 83 cannot receive the same substitution because the mouse carries the pathogenic base (32), carries another base (37) or has no orthologous position (14). Reproduced, weaker, lost and reversed refer to mouse effects of at least 50%, 10%–50%, within ±10% and below –10% of the human effect, respectively. Bottom left, the 22 genes with at least six scored variants, ordered by the share reproduced (n, scored variants per gene). Bottom right, histogram of the mouse-to-human effect ratio for the 606 scored variants; the dashed line indicates equal effects. (J) Scatter plots of the predicted change with the same substitution on mouse DNA in endothelium (left; r = 0.32) and myocardium (right; r = 0.35), for 2,414 variants whose mouse base equals the human reference. The x-axis is the predicted change with the variant on human DNA. Each point represents a variant, and the dashed line indicates equality. (K) Bar plot of the correlation between predicted changes in chromatin accessibility induced by identical nucleotide substitutions in human and mouse DNA, stratified by local sequence identity (±50 bp around each variant). Correlations are calculated across variants and cell populations within each sequence identity bin. (L) Sequence logos of the per-base attribution of the aligned human and mouse sequences (±12 bp) at *JAG1* (reference allele) and *DSP* (variant allele). Bases that differ in mouse are underlined, and predicted effects are shown on the right. (M) Stacked bar plot of the orthologous base of 2,887 ClinVar variants with cardiac phenotypes in each species. Dark gray bars: same as the human reference; red bars: same as the human alternate allele; light red bars: another base; light gray bars: no orthologous position. Numbers indicate variants at which the species reference carries the human alternate allele, and only the topology of the tree is shown. (N) Alignment of orthologous sequences (±12 bp) around *JAG1* Arg1097Gln and *DSP* Gln743Ter in nine species and bar plots of the predicted change with the same substitution in each genome, in endothelium (*JAG1*) and myocardium (*DSP*). Bases that differ from humans are colored, and the variant position is shaded. Chromatin accessibility was measured only in humans and mice, and effects in other species are predicted. See also Figures S10 and S11 and Table S6.

We tested whether a readout fitted on mouse embryonic chromatin could predict lineage-specific accessibility in human fetal tissues using human DNA sequence. On mouse chromosomes excluded from readout fitting, correlations between predicted and measured accessibility specificity ranged from 0.38 to 0.79 across eight embryonic lineages. The two measurement halves correlated at 0.89–0.97. Predicted and measured specificity correlated poorly in extra-embryonic mesoderm (0.05; Figure 6C). To compare cross-species and within-species prediction, we evaluated human-fitted and mouse-fitted readouts on genomic regions withheld from fitting in each target species. For the myocardium–endothelium contrast, correlations between predicted and measured accessibility contrasts on held-out human DNA were 0.73 for the human-fitted readout and 0.66 for the mouse-fitted readout. The split-half correlation was 0.94. On held-out mouse DNA, the corresponding correlations were 0.78 and 0.66 for the mouse-fitted and human-fitted readouts, respectively, compared with a split-half correlation of 0.91 (Figure 6C). On human DNA, eight of nine measured fetal populations showed the highest correlation with predictions for their corresponding mouse embryonic populations (Figure 6D; Table S6.9). Across 4,398 orthologous element pairs, the predicted human-minus-mouse difference in the myocardium–endothelium contrast correlated with the measured difference (r = 0.38 overall and 0.35 on mouse chromosomes excluded from readout fitting; Figures S10Iand S10J). Lineage programs learned from mouse embryos therefore transferred to human DNA with a modest loss of accuracy relative to within-species fitting. They also captured part of the sequence-dependent divergence between orthologous elements.

We next examined whether these cross-species predictions carried anatomical and genetic information relevant to human traits. In the E8.5 embryo, predicted accessibility at the human *MYH6* promoter mapped to the heart tube, whereas that at the human *TIE1* promoter mapped to endocardium and vessels (Figure 6F). To align cell state across species, the mouse-trained ACESO RNA encoder matched human pediatric heart nuclei to embryonic mouse populations (Figures S10D and S10E). In a separate test of trait relevance, we applied the mouse-trained ACESO configuration to human DNA using cardiac and neural states from the E8.75 embryo. Stratified linkage disequilibrium score regression yielded a positive coefficient for the QT interval with the cardiac annotation (*z* = 3.5). The neural annotation yielded positive coefficients for schizophrenia and bipolar disorder (*z* = 3.4 and 2.7, respectively). The significant trait-group-by-annotation interaction (*z* = 3.06, *p* = 0.0022) supported the correspondence between predicted cell-state annotations and trait groups. By contrast, an annotation generated from randomly sampled cells showed no significant trait-group association (Figures S8Gand S8H; Table S4.13). Human sequences scored in mouse embryonic cell states thus mapped to the expected embryonic structures and yielded annotations associated with the heritability of lineage-matched traits.

We then screened ClinVar single-nucleotide variants reported in association with cardiac phenotypes for predicted effects on chromatin accessibility in embryonic cell states. The catalog comprised 29,317 variants in 433 genes with an aggregate clinical significance classification of pathogenic, likely pathogenic, pathogenic/likely pathogenic or conflicting. For the initial screen, the full human-trained ACESO configuration scored each variant in 92 cell-type–stage combinations (Figure S10K). The maximum absolute predicted accessibility effect (log2 alternate/reference) across these states exceeded 0.05 for 2,556 variants (8.7%). Coding variants accounted for 1,538 of these (60.2%) (Figures S10K–S10M). Within the 2,556 screen-positive variants, cardiomyopathy variants (1,240 variants in 83 genes) had higher mean normalized myocardial effect scores than the other 1,316 variants (1.10 versus 0.86; *p* = 0.009, gene-level permutation; STAR Methods). The embryonic population readout scored all screen-positive variants and 331 additional noncoding variants (2,887 in total) across 29 populations. Of these, 689 reached an absolute population-readout effect of at least 0.3 (log2 odds ratio, alternate versus reference) in at least one population. Each variant was then classified by the direction of its largest absolute population-specific effect, yielding 355 opening and 334 closing variants (Figure S10N; Tables S6.1 and S6.2). For coding variants, these predictions complement annotated protein-level consequences with an embryonic regulatory context.

Two coding variants illustrate the link between predicted lineage-specific effects and the regulatory sites altered by the nucleotide change. *JAG1* Arg1097Gln (chr20:10,639,865 C*>*T), reported in association with Alagille syndrome and carrying conflicting ClinVar classifications, alters the core sequence of an ETS motif. A second ETS motif copy, separated by 4 bp, remains intact. The predicted effect of the substitution was -0.74 in endothelium and +0.05 in cardiomyocytes. Spatial mapping localized the predicted effect to the endocardium and vessels of the E8.5 embryo (Figures 6G and 6H). *DSP* Gln743Ter (chr6:7,574,182 C*>*T; arrhythmogenic cardiomyopathy; pathogenic) converts the CAG codon to the TAG stop codon. The same T completes a MEF2-type motif, whereas the reference sequence at this site does not match the MEF2 motif. The predicted effect of the substitution was +1.64 in cardiomyocytes and -0.09 in endothelium, and spatial mapping localized the effect to the heart tube (Figures 6G and 6H). Across the nine displayed embryos, the *DSP* effect marked myocardium at every stage and the *JAG1* effect marked vessels and endocardium (Figures S10F and S10G). A coding substitution can therefore have a protein consequence and a predicted regulatory effect whose lineage specificity reflects the altered site.

Taken together, these results show that lineage programs learned from mouse embryonic chromatin transfer to human DNA. They place human cardiac variants in the embryonic populations and structures where their regulatory effects are predicted. This provides a developmental context for variants that may act during heart formation, a stage that patient tissue does not capture. Testing such predictions experimentally requires a model organism in which the same substitution retains its effect. We therefore next asked how often this holds at orthologous sites in mouse and other species.

### Local sequence context predicts cross-species conservation of regulatory variant effects better than phylogenetic proximity

We first established where the same substitution could be compared directly. At 2,414 of 2,887 human variant sites (84%), the orthologous mouse position carried the human reference base (Figure 6M). We used the same model and readout for both genomes to isolate the contribution of sequence context. Of the 689 variants with an absolute predicted human effect of at least 0.3, 606 had matching reference bases. For each of these variants, we compared effects in the population with the largest absolute predicted effect on human DNA. Predictions on mouse DNA retained at least half of the human effect in the same direction for 149 variants (25%). Effects were weaker for 198, lost for 226 and reversed for 33. The median mouse-to-human effect ratio was 0.15 (Figure 6I). Effect direction was retained more often than effect magnitude. Among variants with a predicted human effect in endothelium (*n* = 160) or myocardium (*n* = 103), 76% in each lineage retained the same effect direction in mouse. Only 17% and 16%, respectively, retained at least half of the human effect magnitude. Across all 2,414 variants, human and mouse effects showed correlations of 0.32 in endothelium and 0.35 in myocardium (Figure 6J). The proportion of variants whose predicted effects were retained in mouse varied among genes: 5 of 6 for *CSRP3*, 29 of 90 for *NF1* and none of 10 for *LDLR* (Table S6.6). Thus, most human cardiac variants can be modeled by introducing the same substitution at the orthologous mouse site, but only about a quarter of predicted human effects were retained in magnitude. Direction was preserved more often than size.

Correlation between predicted human and mouse variant effects increased with local sequence identity. When variants were grouped by sequence identity within 50 bp on either side of each variant (*<*60%, 60–75%, 75–90% and *>*90%), correlations across variants and populations were 0.31, 0.39, 0.40 and 0.66, respectively (Figure 6K). Among variants meeting the human-effect threshold in each identity bin (*n* = 86, 215, 208 and 97), the proportions retaining at least half of the human effect in mouse were 14%, 22%, 24% and 41%, respectively (Table S6.8). The *JAG1* and *DSP* variants provided locus-level examples linking sequence-dependent effect retention to changes in specific regulatory motifs. Chromatin accessibility at both loci was measured in myocardial and endothelial samples from human fetal hearts and mouse embryos (Figure S10H). Both CTTCC sites at the *JAG1* locus were conserved in mouse sequence, and the substitution had a predicted endothelial accessibility effect of -0.69 in mouse, compared with -0.74 in human. At the *DSP* locus, three bases of the MEF2-type sequence completed by the human variant differed in mouse. The predicted effect in mouse was classified as lost (-0.03 versus +1.64 in human) (Figures 6L and S11D). These examples illustrated how local motif context was associated with the retention of predicted regulatory effects for the same substitution across species.

We extended the comparison of the same nucleotide substitutions to chimpanzee, macaque, rat, pig, dog, chicken and zebrafish while keeping the human-trained model and mouse-embryo readout fixed. Chromatin accessibility was measured in human and mouse. Regulatory effects in the other seven species were predicted from their DNA sequence (Figures 6A and 6M). Among human-effect variants that could be scored in each species, effect retention rates were 92% in chimpanzee, 73% in macaque, 35% in pig and dog, 25% in mouse, 22% in rat, 11% in chicken and 3% in zebrafish (Figure S11A). Across all eight species, mean sequence identity around the variants closely tracked agreement with human effect profiles (*r* = 0.995, *n* = 8 species). Notably, pig and dog showed higher sequence identity (78%) and greater agreement with human effect profiles than mouse and rat (72–73% identity). This was despite the closer evolutionary relationship of mice and rats to humans (Figure S11B). Retention of predicted effects across species therefore followed local sequence identity around the variant more closely than phylogenetic distance.

The species that retained a predicted effect differed among variants. Of 457 human-effect variants that could be scored in mouse but did not retain the effect there, 224 retained it in at least one other tested non-primate species (Figure S11A; Table S6.8). The *JAG1* endothelial effect was retained in mouse (-0.69) but reversed in rat (+0.25), where the corresponding motif site was offset by 3 bp. Conversely, the *DSP* myocardial effect was retained in rat (+1.81), which preserved the MEF2-type sequence, but was lost in mouse (-0.03) (Figures 6N and S11D). These predictions identify species and cell populations in which to test the regulatory effects of individual human variants.

Taken together, these results show that conservation of a lineage-level regulatory program does not ensure that an individual variant retains its effect. Retention depends on the sequence immediately surrounding the substitution. The choice of model organism therefore benefits from evaluating each variant in each candidate species. Local sequence identity was a better guide to effect retention than phylogenetic distance. Overall, Epione and ACESO provide a unified framework that links sequencing fragments and cell states to variant-altered regulatory elements. It also identifies the populations in which these elements respond and the genomic contexts for experimental validation.

## DISCUSSION

Understanding how one genome generates diverse cell types, tissues, and organisms requires deciphering how DNA sequence is interpreted across cellular, spatial, and developmental contexts. We presented Epione, a unified single-cell and spatial epigenomics framework, and ACESO, a deep learning model that predicts chromatin accessibility and gene expression from DNA sequence conditioned on cellular state. By inferring chromatin-defined regulatory states from RNA, ACESO enables sequence interpretation in cells lacking direct chromatin measurements, including cells profiled by targeted spatial transcriptomics. Epione and ACESO provide a foundation for linking genetic variation to complex tissue development across cell types, continuous states, spatial structures, and species.

First, Epione consolidates a fragmented analysis chain into a single framework. Single-cell epigenomic tools are spread across software ecosystems with incompatible data structures,^7–9^ whereas Epione runs 24 established analyses and eight new methods on shared fragments, matrices and annotations, and its reimplementations reproduced the original outputs exactly or within a predefined tolerance in 87% of 483 comparisons. The new methods, designed for sparse accessibility data, matched or exceeded standard approaches on held-out benchmarks of doublet detection, peak calling, cell embedding, batch alignment and spatial domain identification, and extended enhancer–gene linking to elements outside called peaks. Because the same data objects supply the training targets of sequence-to-function models, Epione provides a continuous path from sequencing reads to sequence interpretation.

Second, ACESO makes cell state an explicit input to sequence-to-function modeling. Because the function of a regulatory sequence depends on the trans-acting environment of the cell,^1,2^ ACESO computes a chromatin-defined state from RNA and uses it to set how shared sequence features are read, so that the same DNA can be evaluated in any cell with RNA, including cells absent from training and cells profiled with imaging gene panels. In held-out mouse embryos, a median of 210 RNA counts per nucleus was sufficient to predict lineage-specific accessibility and to recover the motifs of known lineage regulators, and in human cell states, predicted allelic effects agreed best with chromatin and expression QTLs in the cell states of the tissue in which the QTLs were mapped. These results support the view that regulatory activity is a joint property of sequence and cell state.

Third, ACESO places regulatory variant effects in intact tissue anatomy. Assigning an RNA-derived state to each cell of a human fetal heart imaged by MERFISH^16,31^ allowed variants mapped in bulk tissue^4^ to be scored cell by cell. Clustering the cells solely by their predicted responses to 748 heart eQTL variants resolved eight regulatory regions that followed cardiac anatomy, including compact and trabecular ventricular myocardium and atria within a single reference cardiomyocyte class, without spatial coordinates or cell-type labels. Within these regions, the predicted effects of variants associated with aortic stenosis were strongest in the endocardial and valvular, stromal and coronary endothelial compartments. This localization is consistent with the possibility that part of the susceptibility to adult valve disease acts through regulatory elements already active in the developing heart,^32,33^ and illustrates the value of sequence-to-function modeling at cellular resolution in tissue.

Fourth, ACESO separates the sequence determinants of baseline accessibility from those of the response to a change in cell state. A linear state-response head on the frozen sequence representation predicted, from DNA sequence alone, how the accessibility of individual elements changes along the capillary-to-arterial endothelial axis, and reached 80% of the split-half reproducibility of the measurement in adult hearts excluded from fitting. Attribution implicated NFI and TEAD motifs in opening and ETS and E-box motifs in closing along this axis, and at an intronic *PCSK6* element the ETS and E-box sites that supported baseline accessibility opposed the arterial response. The sequence features that keep an element accessible in a cell type can thus differ from those that govern its change within that cell type, which offers a way to dissect how DNA encodes regulatory responses to graded state changes, such as the shift of endothelial cells toward the arterial program in hearts with endocardial fibroelastosis.^34^

Fifth, ACESO shows that conservation of lineage-level regulatory programs does not ensure conservation of individual variant effects.^35,36^ A readout fitted on mouse embryonic chromatin transferred to human DNA, which allowed 2,887 ClinVar variants reported with cardiac phenotypes^37^ to be scored in embryonic populations that precede the earliest human samples and showed that coding substitutions such as *JAG1* Arg1097Gln and *DSP* Gln743Ter can carry lineage-specific predicted regulatory effects in addition to their protein consequences.^38^ When the same substitutions were introduced at orthologous mouse positions, however, only about one quarter of the variants with a predicted human effect retained at least half of that effect; retention increased with local sequence identity, and about half of the effects not retained in mouse were retained in at least one other non-primate species. The choice of a model organism for a human regulatory variant should therefore weigh the local sequence context of that variant alongside phylogenetic distance.

The sequence derivatives computed by ACESO have a direct counterpart in the differential geometry of RNA velocity vector fields introduced by Dynamo.^30^ In Dynamo, the Jacobian of the learned vector field quantifies how the velocity of each gene changes when the expression of another gene is perturbed, and this state-dependent derivative underlies in silico predictions of genetic perturbations. In ACESO, the attribution of a DNA base and the predicted effect of a DNA variant play the same role in sequence space: both are sensitivities of predicted accessibility to the sequence at a given cell state, and predict how accessibility changes after a DNA base change. The state-response attribution goes one order further, as a mixed derivative with respect to sequence and cell state that measures how a base modulates the response of an element to a change in state. Dynamo thus describes how a perturbation of trans-acting regulators propagates through expression dynamics, and ACESO how a perturbation of cis-regulatory sequence alters chromatin in a given state; coupling the two would connect a DNA variant to its predicted consequences for cell-state dynamics and cell fate.

A fundamental challenge in biology is to understand how genetic information encoded in a one-dimensional DNA sequence is transformed, through coordinated molecular and cellular processes, into the complex three-dimensional architecture of a developing organism. Addressing this challenge requires predictive models that bridge multiple biological scales, from nucleotides, chromatin and gene regulatory networks to cellular states, cell–cell interactions, tissue mechanics and organ morphogenesis. We envision that integrating ACESO with emerging spatiotemporal models of embryogenesis will provide an important step toward constructing such multiscale virtual embryos.^20,21^ In principle, introducing a genetic variant into a virtual embryo could initiate a cascade of predictions, from alterations in regulatory element activity and gene expression to changes in cellular differentiation, proliferation, migration and communication, and ultimately to the emergence of altered tissue morphology. Reciprocally, such models may enable us to identify the molecular and cellular origins of developmental abnormalities and predict interventions capable of redirecting perturbed developmental trajectories toward normal development. Achieving this vision will require comprehensive spatiotemporal multiomic atlases, experimentally characterized genetic perturbations,^26^ and the integration of sequence-based regulatory models with dynamical and biophysical models of morphogenesis. Ultimately, we anticipate that these efforts will establish a predictive framework for understanding how DNA sequence specifies organismal form, how genetic variation gives rise to congenital diseases, and how developmental abnormalities might be prevented or corrected through precisely targeted interventions.

### Limitations of the study

Several limitations of this study warrant consideration. First, although ACESO enables inference of chromatin-defined regulatory states from sparse RNA measurements, transcriptional profiles may not fully capture epigenetic heterogeneity, particularly when chromatin remodeling precedes transcriptional changes during lineage specification.^39^ Second, the limited availability of early human embryonic multiomic data necessitated the use of mouse embryonic references for modeling certain developmental populations. The cross-species analyses also relied on computational predictions in species for which corresponding chromatin measurements were unavailable. Third, the limited sample size and differences in age between the endocardial fibroelastosis and control cohorts preclude the unequivocal separation of disease-associated regulatory changes from those associated with developmental age. Fourth, sequence attributions and in silico mutagenesis characterize regulatory relationships learned by the model rather than directly demonstrating causal biological mechanisms. Experimental validation through targeted genome editing, transcription factor binding assays, allele-specific accessibility and expression measurements will be essential for establishing these mechanisms. Finally, ACESO currently predicts sequence-dependent molecular responses conditioned on cellular state rather than explicitly modeling how genetic perturbations alter cellular states and tissue morphology over developmental time. Integrating these predictions with experimentally validated models of cellular dynamics and morphogenesis represents an important direction for future investigations.

## RESOURCE AVAILABILITY

### Lead contact

Further information and requests for resources should be directed to the lead contact, Xiaojie Qiu.

### Materials availability

This study did not generate new unique reagents.

### Data and code availability

- This paper analyzes existing data; the accession numbers and sources of all datasets are listed in the key resources table. The tables underlying the figure panels, the supplementary tables, the benchmark protocols and logs, and the software environment specifications (https://doi.org/10.5281/zenodo.25134449) and the trained ACESO weights (https://doi.org/10.5281/zenodo.25134455) have been deposited at Zenodo and are publicly available as of the date of publication. The ACESO decoder checkpoints hold the parameters trained in this study and are used together with the AlphaGenome weights, which are available from their provider.
- All original code has been deposited at Zenodo (https://doi.org/10.5281/zenodo.25134449) and is publicly available as of the date of publication. The archive holds the Epione repository, including ACESO, at the commits evaluated in this paper, together with the analysis, model training and plotting scripts. Epione is developed at https://github.com/aristoteleo/epione.
- Any additional information required to reanalyze the data reported in this paper is available from the lead contact upon request.

## ACKNOWLEDGMENTS

We thank the entire Qiu lab for their constructive feedback. This work was supported by the Pantas and Ting Sutardja Foundation (X.Q.), the Big Ideas in Neuroscience grant from the Wu Tsai Neurosciences Institute at Stanford University (X.Q.), co-sponsored by the Knight Initiative for Brain Resilience (X.Q.), Laude Institute Moonshot Seed Grant (X.Q.). This work used Marlowe,^40^ Stanford University’s GPU-based Computational Instrument, supported by Stanford HAI and Stanford Research Computing.

## AUTHOR CONTRIBUTIONS

Conceptualization, Z.Z. X.Q.; methodology, Z.Z., and X.S.; software, Z.Z. (ACESO and the design of the Epione framework), X.S. (implementation of the new algorithms of Epione), M.W. (refactoring and implementation of the algorithms ported from R) and S.M. (refactoring and implementation of the chromatin contact algorithms); validation, Z.Z. and X.S.; formal analysis and investigation, Z.Z.; writing – original draft, Z.Z.; writing – review and editing, all authors; visualization, Z.Z. ; supervision and project administration, X.Q.; funding acquisition, X.Q.

## DECLARATION OF INTERESTS

The authors declare no competing interests.

## DECLARATION OF GENERATIVE AI AND AI-ASSISTED TECHNOLOGIES

The authors used Claude Fable 5.2, GPT-6 Astra, and OmicOS to proofread grammar and syntax, and improve readability. Any AI-assisted edits were reviewed by the authors, who take full responsibility for the content of this publication.

## SUPPLEMENTAL INFORMATION INDEX

Document S1. Figures S1–S11 and their legends

Table S1. Features of Epione and eight frameworks for chromatin accessibility analysis, related to Figure 1. Ten sheets (S1.1–S1.10); the contents of each sheet are listed on the first sheet of the workbook.

Table S2. Benchmarks of Epione, related to Figure 2 and Figures S2–S4. Ten sheets (S2.1– S2.10); the contents of each sheet are listed on the first sheet of the workbook.

Table S3. Benchmark of ACESO on a held-out mouse embryo cohort, related to Figure 3 and Figures S5–S6. Fifteen sheets (S3.1–S3.14, with S3.5A and S3.5B); the contents of each sheet are listed on the first sheet of the workbook.

Table S4. Variant effects across cell states and in the fetal heart, related to Figure 4 and Figures S7–S8. Fifteen sheets (S4.1–S4.14, with S4.10A and S4.10B); the contents of each sheet are listed on the first sheet of the workbook.

Table S5. Chromatin responses along RNA axes of endothelial cells, related to Figure 5 and Figure S9. Thirteen sheets (S5.1–S5.13); the contents of each sheet are listed on the first sheet of the workbook.

Table S6. Human cardiac variants in mouse embryo cell states and in other genomes, related to Figure 6 and Figures S10–S11. Ten sheets (S6.1–S6.10); the contents of each sheet are listed on the first sheet of the workbook.

Table S7. Settings of model training and of the analyses, related to STAR Methods. Eight sheets (S7.1–S7.8); the contents of each sheet are listed on the first sheet of the workbook.

## STAR METHODS

### Key resources table

| **REAGENT or RESOURCE** | **SOURCE** | **IDENTIFIER** |
|---|---|---|
| **Deposited data** |  |  |
| Human Development Multiomic Atlas (HDMA), SHARE-seq, 50 samples of nine organs | Liu et al.<sup>5</sup> | Zenodo: 15014536 (heart), 15009262 (brain), 15014513 (eye), 15014660 (muscle), 15014663 (skin), 15014667 (spleen), 15014669 (thymus), 15014655 (liver), 15014713 (thyroid) |
| ENCODE 10x Multiome, 97 samples of 13 organs (ATAC and gene expression experiments) | ENCODE | 97 ATAC and 97 gene expression experiments; accessions in Table S7.8 |
| Cell-type annotation of the adult ENCODE multiome libraries (359,294 nuclei) | Arc Institute (bolero-data) | https://huggingface.co/datasets/arcinstitute/bolero-data (metadata/cell/EncodeHumanAtlas.cell_metadata.feather) |
| Mouse embryo multiome, E7.5–E8.75 (training reference) | Argelaguet et al.<sup>6</sup> | GEO: GSE205117 |
| Mouse embryo multiome, E7.75–E9 (evaluation) | Muncie-Vasic et al.<sup>43</sup> | GEO: GSE280587 |
| Infant heart multiome, endocardial fibroelastosis and controls | Yu et al.<sup>34</sup> | GEO: GSE311511 |
| MERFISH atlas of mouse embryos, E7.8–E12.5 | The Virtual Embryo Challenge (NeurIPS 2026 competition) Zhang et al.<sup>26</sup>; Ding et al.<sup>21</sup> | https://blog.neurips.cc/2026/07/28/neurips-2026-competitions-announced/ |
| MERFISH atlas of the human fetal heart, 13 post-conception weeks | Farah et al.<sup>16</sup> | Dryad: https://doi.org/10.5061/dryad.w0vt4b8vp |
| scATAC-seq cohort used for scaling and runtime | Martin-Rufino et al.<sup>44</sup> | GEO: GSE274113 |
| Cell-line mixtures with genotype labels | Granja et al.<sup>7</sup> | GEO: GSE162690 |
| PBMC pool of three donors, 10x snATAC-seq | Thibodeau et al.<sup>45</sup> | GEO: GSM5457171 |
| Spear-ATAC CRISPRi screens | Pierce et al.<sup>46</sup> | GEO: GSE168851 |
| Perturb-ATAC knockout screens | Rubin et al.<sup>47</sup> | GEO: GSE116249, GSE116285 |
| Hematopoiesis reference (35,038 cells) | Granja et al.<sup>48</sup> | GEO: GSE139369 |
| FACS-sorted hematopoietic scATAC-seq (18,803 cells) | Satpathy et al.<sup>41</sup> | GEO: GSE129785 |
| MISAR-seq embryonic mouse brain sections | Jiang et al.<sup>42</sup> | Sections E15_5-S1 and E18_5-S1 with annotation, from the MultiSP data release |
| 10x Genomics datasets: hgmm 5k, hgmm 10k, hgmm 10k Next GEM; Multiome human brain 3k, lymph node 14k, E18 mouse brain 5k, PBMC | 10x Genomics | https://cf.10xgenomics.com/samples/cell-atac/1.2.0/ (atac_v1_hgmm_5k, atac_v1_hgmm_10k, atac_hgmm_10k_nextgem); https://cf.10xgenomics.com/samples/cell-arc/ (human_brain_3k, lymph_node_lymphoma_14k, e18_mouse_brain_fresh_5k, pbmc_unsorted_3k, pbmc_unsorted_10k, 10k_PBMC_Multiome_nextgem_Chromium_X, 10k_PBMC_Multiome_nextgem_Chromium_Controller, pbmc_granulocyte_sorted_3k, pbmc_granulocyte_sorted_10k) |
| SEA-AD middle temporal gyrus multiome; Heart Cell Atlas v2 adult multiome | Gabitto et al.<sup>49</sup>; Kanemaru et al.<sup>50</sup> | SEA-AD: s3://sea-ad-single-cell-profiling/MTG/ATACseq/SEAAD_MTG_ATACseq_final-nuclei.2024-12-06.h5ad; Heart Cell Atlas v2: heartcellatlas.org (Adult_Peaks.h5ad) |
| ENCODE single-nucleus ATAC-seq (HepG2, MCF-7, A549, GM12878, K562), bulk ATAC-seq, DNase-seq and ChIP-seq peaks | ENCODE | snATAC-seq: ENCSR198TTU, ENCSR967HFR (HepG2); ENCSR176EJL, ENCSR754TFT (MCF-7); ENCSR237BTV (A549); ENCSR371ZNU, ENCSR680NPV, ENCSR635OKA (GM12878); ENCSR332SXG, ENCSR308ZGJ (K562). Bulk ATAC-seq: ENCSR868FGK, ENCSR291GJU, ENCSR422SUG, ENCSR032RGS. DNase-seq: ENCSR000EOT, ENCSR149XIL, ENCSR000EPH, ENCSR000ELW. ChIP-seq peak files: listed with the code (SOURCES.tsv of the occupancy benchmark) |
| CRISPRi element–gene pairs with matched multiome (K562, HCT116, WTC11) | IGVF; ENCODE-rE2G benchmark Gschwind et al.<sup>51</sup> | IGVF analysis sets IGVFDS2018URDY, IGVFDS9664YLAD (K562), IGVFDS4963SRAJ, IGVFDS7252MTQC (HCT116), IGVFDS2649QXJV, IGVFDS3751NDQI (WTC11); benchmark tables: https://github.com/EngreitzLab/CRISPR_comparison (commit 5058742) |
| Fine-mapped eQTLs: GEUVADIS lymphoblastoid cells; OneK1K; GTEx v10 | eQTL Catalogue (GEUVADIS, OneK1K); GTEx v10 | eQTL Catalogue QTD000110 (GEUVADIS); QTD000608, QTD000609, QTD000612, QTD000613, QTD000615, QTD000617, QTD000620 (OneK1K); GTEx v10: https://huggingface.co/datasets/arcinstitute/bolero-data (qtl/gtex/GTEx_v10_eQTL_borzoi_region/) |
| caQTLs: iPSCORE cardiovascular progenitor cells; neurons and glia | iPSCORE; Zeng et al.<sup>52</sup> | iPSCORE: https://plus.figshare.com/collections/Multiomic_iPSCORE_QTLs/7553361; neurons and glia: https://huggingface.co/datasets/arcinstitute/bolero-data (qtl/zeng2024/) |
| GWAS Catalog associations | GWAS Catalog | downloaded 29 October 2026 |
| ClinVar variant summary (GRCh38) | ClinVar Landrum et al.<sup>37</sup> | downloaded 11 November 2026 |
| JASPAR CORE matrices | Rauluseviciute et al.<sup>53</sup> *(JASPAR 2024);* Fornes et al.<sup>54</sup> *(JASPAR 2020)* | JASPAR 2024 CORE vertebrates non-redundant (879 matrices; https://jaspar.elixir.no/download/data/2024/CORE/); JASPAR 2020 CORE vertebrates (746 matrices; R package JASPAR2020 0.99.10) |
| Genome assemblies and chain files: hg38, mm10, panTro6, rheMac10, rn7, susScr11, canFam6, galGal6, danRer11 | UCSC Genome Browser | https://hgdownload.soe.ucsc.edu/goldenPath/ (assembly sequences and chain files from hg38) |
| Gene annotations | GENCODE | v41 and v44 (human); vM10 (mouse) |
| 10x ARC barcode inclusion lists | 10x Genomics | 737K-arc-v1 |
| **Software and algorithms** |  |  |
| Epione | this paper | https://github.com/aristoteleo/epione; archived with the analysis code of this paper at Zenodo: https://doi.org/10.5281/zenodo.25134449 |
| ACESO (epi.models.aceso) | this paper | https://github.com/aristoteleo/epione; trained weights at Zenodo: https://doi.org/10.5281/zenodo.25134455 |
| ArchR | Granja et al.<sup>7</sup> | v1.0.3 |
| harmony (R) | Korsunsky et al.<sup>55</sup> | v1.2.4 |
| R | R Core Team | v4.4.3 |
| SnapATAC2 | Zhang et al.<sup>9</sup> | v2.8.0 |
| Signac | Stuart et al.<sup>8</sup> | v1.16 |
| scDblFinder (with AMULET) | Germain et al.<sup>56</sup>; Thibodeau et al.<sup>45</sup> | v1.23.4 |
| MACS3 (including hmmratac) | Zhang et al.<sup>23</sup> | v3.0.4 |
| MACS2 | Zhang et al.<sup>23</sup> | v2.2.9.1 |
| Genrich | https://github.com/jsh58/Genrich | v0.6.1 |
| Scanorama | Hie et al.<sup>57</sup> | v1.7.4 |
| scvi-tools (PeakVI, scVI, scArches) | Gayoso et al.<sup>58</sup>; Ashuach et al.<sup>59</sup> | v1.4.2 |
| scib-metrics | Luecken et al.<sup>60</sup> | v0.3.3 |
| TOBIAS (BINDetect) | Bentsen et al.<sup>61</sup> | v0.17.5 |
| RGT (HINT-ATAC) | R Core Team | v1.0.2 |
| chromVAR | Schep et al.<sup>62</sup> | v1.30.1 |
| pychromVAR | https://github.com/pinellolab/pychromVAR | v0.0.4 |
| MOODS | Korhonen et al.<sup>63</sup> | v1.9.4.2 |
| pyedger (port of edgeR 4.10.5) | Chen et al.<sup>64</sup> | v0.2.1 |
| LDSC | Finucane et al.<sup>65</sup> | v2.0.1 |
| EpiAgent | Chen et al.<sup>28</sup> | repository commit 9c4b790 |
| scGPT | Cui et al.<sup>29</sup> | code commit cebd6fa; whole-human checkpoint |
| alphagenome-pytorch (AlphaGenome trunk) | Avsec et al.<sup>11</sup> | v0.3 |
| scooby | Hingerl et al.<sup>15</sup> | https://github.com/gagneurlab/scooby (commit dbfe6cd) |
| Borzoi | Linder et al.<sup>12</sup> | replicate 0 |
| epiAneufinder | Ramakrishnan et al.<sup>66</sup> | v1.1.5 |
| HiCExplorer | Ramírez et al.<sup>67</sup>; Wolff et al.<sup>68</sup> | v3.7.6 |
| cooltools | Open2C et al.<sup>69</sup> | v0.7.1 |
| Higashi | Zhang et al.<sup>70</sup> | commit 42702a8 (PyTorch 2.0.1) |
| ChromBPNet | Pampari et al.<sup>13</sup> | commit 09938fd (TensorFlow 2.15.1) |
| Cell Ranger ATAC | 10x Genomics | v2.2.0 |
| vireo | Huang et al.<sup>71</sup> | genotype calls taken from https://github.com/plger/scDblFinder_paper |
| UCSC liftOver | UCSC Genome Browser | ucsc-liftover 482 |
| scBasset | Yuan and Kelley<sup>14</sup> | https://github.com/calico/scBasset (commit aed3a6f) |
| scButterfly | Cao et al.<sup>25</sup> | https://github.com/BioX-NKU/scButterfly (commit eb31e04) |
| BABEL | Wu et al.<sup>24</sup> | https://github.com/wukevin/babel (commit 55742e4) |
| scPair | Hu and Quon<sup>72</sup> | https://github.com/quon-titative-biology/scPair (commit c585949) |
| JAMIE | Cohen Kalafut et al.<sup>73</sup> | https://github.com/daifengwanglab/JAMIE (commit 802148b) |
| multiDGD | Schuster et al.<sup>74</sup> | https://github.com/Center-for-Health-Data-Science/multiDGD (commit 3887a98) |
| SpatialGlue | Long et al.<sup>75</sup> | v1.1.5 (https://github.com/JinmiaoChenLab/SpatialGlue) |
| pycisTopic / pycistarget / SCENIC+ | Bravo González-Blas et al.<sup>10</sup> | pycisTopic 2.0a0 (commit 787ce42), pycistarget 1.1 (commit 5aa5176), scenicplus 1.0a2 (commit 840dab8); https://github.com/aertslab |
| Pando (py-Pando) | Fleck et al.<sup>76</sup> | Pando v1.1.1 (https://github.com/quadbio/Pando); py-Pando v0.1.2 (https://github.com/omicverse/py-Pando) |
| PRINT / seq2PRINT | Hu et al.<sup>77</sup> | scPrinter v1.2.0; model weights: https://doi.org/10.5281/zenodo.15224770 |
| gReLU | Lal et al.<sup>78</sup> | v1.1.0 (https://github.com/Genentech/gReLU) |
| omicverse | Zeng et al.<sup>79</sup> | v2.5.0 |
| CellOntologyMapper | Zeng et al.<sup>80</sup> | v0.1.0 |
| Seurat | Hao et al.<sup>81</sup> | v5.4.0 |
| Cicero | Pliner et al.<sup>82</sup> | v1.3.9 |
| batchelor (MNN) | Haghverdi et al.<sup>83</sup> | Bioconductor package batchelor |
| CellCharter | Varrone et al.<sup>84</sup> | as implemented in omicverse v2.3.1 |
| STAGATE | Dong and Zhang<sup>85</sup> | as implemented in omicverse v2.3.1 |
| GraphST | Long et al.<sup>86</sup> | as implemented in omicverse v2.3.1 |
| SpaceFlow | Ren et al.<sup>87</sup> | as implemented in omicverse v2.3.1 |
| rapids-singlecell | https://github.com/scverse/rapids-singlecell | v0.18.1 |
| Spateo | Qiu et al.<sup>19</sup> | v1.1.1 |
| PyVista | Sullivan and Kaszynski<sup>88</sup> | v0.45.0 |
| bwa-mem2 | Vasimuddin et al.<sup>89</sup> | v2.3 |
| chromap | Zhang et al.<sup>90</sup> | v0.3.2 |
| bowtie2 | Langmead and Salzberg<sup>91</sup> | v2.5.5 |
| NumPy | Harris et al.<sup>92</sup> | v2.4.6 |
| SciPy | Virtanen et al.<sup>93</sup> | v1.17.1 |

## Method details

### Epione and Aceso framework design

Shared fragment records, matrices and annotations connect Epione’s native algorithms, reimplemented methods and integrated external tools within a common analytical framework. Epione comprises eleven groups of modules organized into three layers: preprocessing, core analysis, and models and extensions: 1) read processing and fragment generation; 2) quality control and doublet detection; 3) feature-matrix construction, including accessibility and gene-activity quantification; 4) cell-state embedding, clustering and batch integration; 5) motif analysis and transcription factor activity estimation; 6) enhancer–gene linking and gene regulatory network inference; 7) cross-modal integration and RNA–ATAC prediction; 8) Tn5-bias correction and transcription factor footprinting; 9) sequence-to-function modeling and variant-effect prediction; 10) chromatin-contact and three-dimensional genome analysis; and 11) spatial epigenomic and copy-number analysis. Peak calling and differential accessibility connect cellular populations to regulatory elements within this workflow. Visualization and GPU acceleration support the corresponding analyses.

ACESO connects this analytical framework to sequence-based prediction as a hybrid DNA foundation model, combining single-cell foundation models with AlphaGenome. Its central design uses cellular regulatory state to determine how shared DNA sequence features are read. For RNA-encoder training, EpiAgent generates reference embeddings from ATAC profiles. The scGPT-based RNA encoder is then trained with RNA expression as input and the corresponding cell’s reference embedding as an alignment target. AlphaGenome extracts shared DNA sequence features, while multilayer perceptrons transform RNA-derived cell states into the weights and biases of cell-state-specific linear readouts. After RNA-encoder alignment, the RNA encoder and pretrained AlphaGenome weights are fixed. Low-rank adapters and readout networks are trained on measured profiles and subsequently fine-tuned to reproduce measured accessibility differences between cellular states. The accessibility readout predicts chromatin accessibility profiles, and the human configuration additionally includes a readout that predicts gene-level expression. These predictions enter Epione’s regulatory analyses, allowing measured and predicted profiles to be compared and sequence variants to be interpreted through their effects on regulatory elements, transcription factor programs and candidate target genes.

### Epione’s capabilities compared with existing epigenomic approaches

We compared Epione and eight chromatin accessibility analysis frameworks (ArchR, pycisTopic with SCENIC+, SnapATAC2, Signac, SnapATAC, ChromSCape, EpiScanpy and muon) across 44 features in 12 categories, using the latest released versions available at the time of comparison. A feature was classified as native if the framework exported a working function whose dependencies were all required dependencies of that framework. It was classified as provided through an external tool if a command-line program or a separately installed package was called by the framework or applied to its objects in its documented workflow; as partial if only part of the feature was supported; and as absent otherwise. Function names and documentation were recorded to support the feature classifications. For each framework and feature category, the proportion of features assigned to each class was computed. Feature classes and the supporting functions are listed in Table S1.

Epione keeps the fragments of every retained cell in a cell-indexed store. A fragment file is parsed once in parallel byte ranges. Each fragment occupies 8 bytes (chromosome, start, length and read-pair count), and one pointer per cell marks where its fragments begin. Quality control, tile-matrix construction and gene-activity scoring access the fragments of any group of cells directly from memory or memory-mapped files, without rescanning the fragment file. The 3.8 billion fragments in the scaling cohort occupy 28.4 GiB in this representation.

### Reimplementing established R workflows and algorithms for epigenomics in Epione

Epione integrates 24 existing tools or tool groups using shared fragments, matrices and annotations. The original implementations were written in R or Python, used TensorFlow, PyTorch or JAX, or were distributed as binaries. The original methods were incorporated through four routes: direct porting of R or Python code; independent reimplementation; wrapping the original package or a maintained Python port; or implementation from the publication when the original code had no license. For TensorFlow models, the independent reimplementations use PyTorch and load the published weights.

An Epione function was considered to reproduce an original tool when its output met the corresponding agreement criteria on the same input. Each comparison of one output from an Epione function with the corresponding output from the original implementation on one dataset constituted a validation gate. Agreement criteria depended on the output type: Integers, sets and tables were required to be identical, and floating-point values to agree within a numerical tolerance. Partitions and embeddings were compared using measures invariant to label permutations and coordinate rotations, respectively, whereas rankings were compared using overlap and rank-correlation measures. Outputs of stochastic or trained methods were required to agree within tolerances based on variation across random seeds in the original implementation. Each original tool was run at a pinned version in its own environment on the same input as the Epione function. For multistep pipelines, later steps were also run on intermediate outputs from the original implementation.

### Bayesian doublet detection

The Bayesian detector evaluates each droplet under singlet and two-cell-type mixture models fitted to the sample. It integrates over the mixing proportion and uses a doublet prior based on channel loading to infer each droplet’s posterior doublet probability and likely pair of parent populations (compared with Scrublet, scDblFinder, AMULET and ArchR).

### CellScan peak calling

Within each population, CellScan counts the distinct cells with at least one Tn5 insertion in each genomic window. It tests this support against the expected number of supporting cells under a local background model that accounts for cell depth and Tn5 sequence preference (compared with MACS2, MACS3, HMMRATAC and Genrich).

### BiRMT cell-state embedding

BiRMT biwhitens the binary accessibility matrix to equalize average noise variance across cells and regulatory elements. It retains components whose singular values exceed the random-matrix noise threshold to determine the embedding rank, then shrinks their weights using a rule optimized for cell-score estimation (compared with latent semantic indexing in ArchR and Signac and the spectral embedding of SnapATAC2).

### OT-batch alignment

OT-batch equalizes noise variance within donors before constructing a joint embedding, then uses optimal transport to align cells from different donors to shared landmarks. The transport formulation allows cell-state proportions to differ between donors, bringing shared states together while preserving distinctions between cell types (compared with Harmony, mutual nearest neighbors, Scanorama and PeakVI).

### Peak-independent enhancer–gene linking (e2g)

e2g counts Tn5 insertions in candidate genomic intervals, including those outside called peaks, directly from fragment records. It combines genomic distance, gene rank by distance from the element, contact and accessibility features, and, when paired RNA is available, RNA–accessibility covariation in a logistic model fitted to CRISPRi-tested element–gene pairs (compared with distance to the transcription start site, the activity-by-contact score and the peak-based linkers of ArchR, Signac, SnapATAC2 and Cicero). **Site-level transcription factor occupancy**. The occupancy model combines motif affinity with local Tn5 insertions, gives greater weight to insertions from short fragments, and aggregates evidence from nearby sites of the same motif. It reports site-level occupancy scores for each cell population (compared with HINT-ATAC, TOBIAS and PRINT).

### Single-cell transcription factor activity

For each cell, the model estimates motif accessibility enrichment by conditioning on its counts in peak strata defined by GC content and accessibility across the dataset. It shrinks activity estimates according to their depth-dependent precision and reports a posterior mean and standard deviation for each cell–motif pair (compared with chromVAR, pychromVAR and ArchR).

### AEGLE spatial domain identification

AEGLE smooths the noise-equalized spot-by-peak matrix over the graph of neighboring spots, then selects components whose singular values exceed the noise edge predicted for the smoothed matrix. It reweights the graph to reduce smoothing across boundaries between chromatin states, then assigns each spot to a tissue domain using a Gaussian mixture with a Potts prior favoring the same domain for neighboring spots (compared with CellCharter, STAGATE, GraphST, SpaceFlow and SnapATAC2).

### Comparing the accuracy and biological interpretation of results across epigenomic frameworks

Each analysis was evaluated against biological references from matched experimental measurements or annotations. Droplets containing two genotypes or two species served as reference doublets, and detection scores were evaluated by the area under the precision–recall curve (AUPRC). Peak calls were evaluated against bulk ATAC-seq and DNase-seq reference peaks from the same cell line, using the strongest peaks from each caller (F1 score). Cell clustering was evaluated against identities defined by RNA profiles from the same nuclei or by FACS gates (adjusted mutual information). Batch alignment was evaluated using a combined score of cell-type separation and donor mixing. Enhancer–gene links were assessed by AUPRC on CRISPR interference (CRISPRi)-tested element–gene pairs during model fitting and cross-validation, and on pairs supported by fine-mapped expression quantitative trait loci (eQTLs) during external evaluation. Motif-site occupancy scores were evaluated against binding labels from ChIP-seq peaks of the corresponding transcription factor (TF), using the median area under the receiver operating characteristic curve (AUROC) across TFs. TF activity scores were evaluated by their ability to distinguish cells with CRISPR perturbations of the corresponding TF from non-targeting control cells (AUROC). Spatial domains were compared with anatomical annotations of the section (adjusted Rand index), and gene-activity scores with RNA expression from the same nuclei (median gene-wise Pearson correlation).

External benchmarks used datasets that had not been used to develop the corresponding Epione method (Table S2.1). Within each comparison, all frameworks received the same input and were run with their documented default settings. A new method became the default of Epione when it was at least as accurate as the previous default and had no greater runtime on the same machine, with the same thread count and input.

### Benchmarking runtime and memory use at atlas scale

Runtime and memory were measured in four comparisons. Reimplemented tools were timed against their original implementations across 57 computational steps, using the same task and data for each comparison; hardware and thread counts varied across tools. The runtime of each new default was compared with that of the default it replaced, using the same input in the same job on the same node with 8 threads (Table S2.2). The workflow from fragments to gene scores was run with ArchR, SnapATAC2 and Epione on nested subsets of one cohort, from 10,000 to 149,989 barcodes, with the same cores, memory limit and time limit for every tool (Tables S2.3 and S2.4). Epione’s GPU and CPU implementations were compared on the same functions and inputs for runtime and agreement between outputs. Speed-up was calculated as the wall time of the reference implementation (the original implementation, the previous default or the CPU implementation) divided by that of Epione. The memory ratio was calculated as the peak memory of a new default divided by that of the previous default.

For the workflow, wall time was the total elapsed process time, including start-up, and peak memory was the maximum resident set size. Across completed runs, the minimum wall time and maximum peak memory were plotted. Runs that exceeded the memory limit were marked as not completed.

### How Aceso builds on Epione’s foundational tools

ACESO is a module of Epione (**epi.models.aceso**) and reuses the framework’s functions for processing and analyzing measured chromatin data.

The reference nuclei enter through the standard import of the framework. **epi.pp.import_fragments** reads the fragment files of each reference sample, retains the barcodes selected for the reference corpus and computes per-nucleus quality metrics, providing a common data representation across atlases, assays and species. From the same fragments, **epi.**

**models.aceso.tokenize_fragments** and **epi.models.aceso.embed_cells** generate reference chromatin-state embeddings for each nucleus, which serve as alignment targets for the RNA encoder.

The accessibility training target for each nucleus, based on Tn5 insertion counts in 32-bp bins, is obtained from indexed fragment files using **epi.models.scooby.FragmentInsertionReader**. This is the insertion reader of Epione, which also supplies the reimplementations of PRINT, seq2PRINT, ChromBPNet and scooby.

The sequence model extends Epione’s reimplementation of scooby (**epi.models.scooby**). It reuses scooby’s genomic-window and fold utilities (**read_fold_bed**), DNA encoding (**one_hot_dna**), accessibility-target construction and accessibility loss. ACESO replaces the Borzoi trunk with AlphaGenome and the dataset-specific cell embedding with an RNA-derived cell-state representation, while retaining the shared windows, readers and accessibility targets.

**epi.models.aceso.predict_profiles** returns accessibility at 32-bp resolution for any set of genomic windows and cell states, and the predicted profiles pass through the analyses that Epione applies to measured profiles. The same differential-accessibility procedure is applied to measured and predicted counts across cell types. Variant-containing elements are linked to genes by applying **epi.tl.peak_to_gene** to the reference nuclei. Predicted effects can thus be interpreted at the levels of regulatory elements, cell types and target genes.

#### Aceso architecture and benchmarking

ACESO predicts the chromatin accessibility of a cell from a DNA sequence and the RNA of that cell. The RNA encoder maps the counts of the measured genes to a cell-state vector. The sequence trunk extracts features at 32-bp resolution from a 524,288-bp DNA input. Readouts whose weights are generated from the cell state predict accessibility in each 32-bp bin and, in the human configuration, gene-level expression. Two configurations were trained separately: ACESO-human on the human reference corpus with accessibility and gene-expression readouts, and ACESO-mouse on mouse embryos with the accessibility readout alone. Training on the reference corpora, including the construction of RNA inputs from different gene panels and fine-tuning on differences between cell states, is described in Analysis details of the human and mouse reference multiome datasets.

##### Encoding cellular regulatory states from RNA

We used EpiAgent, a foundation model for single-cell chromatin accessibility, to represent each training nucleus by its accessible candidate cis-regulatory elements (cCREs). Within each configuration, nuclei were mapped to a common state space using a fixed cCRE vocabulary and a shared EpiAgent checkpoint, without requiring cell-type labels, which were unavailable for most of the human corpus. EpiAgent’s vocabulary holds 1,355,445 hg38 cCREs. Fragments were intersected with the cCREs, and each nucleus–cCRE count was calculated by summing the duplicate counts in column 5 of all overlapping fragment records. A fragment overlapping multiple cCREs contributed to each. The cCRE counts were transformed using global TF-IDF with the official cCRE document frequencies. Nonzero cCREs were then ordered by decreasing TF-IDF to form each nucleus’s cell sentence, following the official EpiAgent procedure (repository commit 9c4b790). EpiAgent is a transformer encoder with 18 layers, hidden size 512 and 8 attention heads that accepts up to 8,192 tokens including the classification and separator tokens. The final-layer embedding of the classification token, a 512-dimensional vector, was the reference state *z*_target_ of the nucleus, the summary of its open regulatory elements that the RNA encoder of ACESO learns to infer.

The ACESO RNA encoder combines a scGPT backbone pretrained on human single-cell transcriptomes with a linear projection to a 512-dimensional cell-state vector z. Because scGPT represents a cell as an unordered set of gene tokens with expression values, the encoder can process different measured gene subsets from whole-transcriptome assays or targeted imaging panels of a few hundred genes. We used the whole-human scGPT checkpoint (scGPT code commit cebd6fa), with 12 transformer layers, 8 attention heads, an embedding and feed-forward dimension of 512, dropout 0.2 and a vocabulary of 60,697 gene symbols. Each cell was represented by its detected genes within the supplied gene set. Each gene contributed its identity token and its count, binned within the cell into 51 bins as in scGPT, and a classification token was prepended. At most 1,200 genes entered per cell, and cells with more detected genes were randomly truncated to 1,200, the settings of scGPT pretraining. The output embedding *h_c_*^cls^ of the classification token of cell c was passed through a linear layer (512 to 512; weights W, bias b) and L2-normalized to give the cell state *z_c_*:

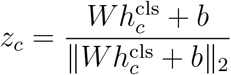

The gene and value encoders, the transformer and the projection were trained. scGPT’s original expression and classification decoders were not part of the cell-state encoding path; their parameters were frozen in the human configuration and received no gradients in the mouse configuration.

The encoder was trained to align the RNA-derived state of each nucleus with its corresponding reference chromatin state *z*_target_, using a cosine term and a contrastive term. In the human configuration, each nucleus was encoded twice, using a gene-subset view and a wide view constructed from its detected genes. Both views were aligned to *z*_target_, and the subset view was additionally aligned to the wide view to provide a training signal when informative genes were absent from the subset. For two sets of L2-normalized vectors *p_i_* and *q_i_* of the same N nuclei, the alignment loss was the sum of a cosine term and a symmetric InfoNCE term with temperature *τ* = 0.07, in which j runs over the nuclei of the optimizer step:

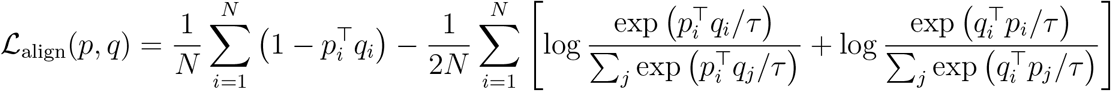

In the human configuration, *z*^sub^ denotes the state from the gene-subset view, *z*^wide^ the state from the wide view (all detected genes of the nucleus, randomly truncated to 1,200), and *z*^target^ the reference chromatin state. With sg denoting the stop-gradient operator and *λ* = 1, the encoder loss was:

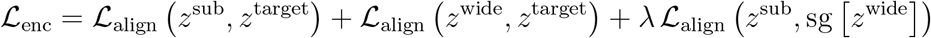

For the mouse configuration, with one panel view *z*^panel^ per nucleus, the encoder loss was:

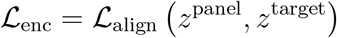

In the human configuration, the cell-state representation was augmented with two RNA contrasts: chamber identity in heart and cell cycle across all tissues. The chamber-identity contrast used *MYH7*, *MYL2*, *IRX4*, *HEY2*, *FHL2*, *MYL3*, *PLN*, *NPPB*, *HOPX* and *IRX5* against *NPPA*,

*MYL7*, *MYL4*, *SLN*, *GJA5*, *KCNJ3*, *NR2F2*, *KCNA5*, *PITX2* and *BMP10*. The cell-cycle contrast used *MKI67*, *TOP2A*, *CCNB1*, *CDK1*, *BUB1*, *AURKA*, *PLK1*, *CENPF*, *UBE2C* and *TPX2* against *CDKN1A*, *CDKN1B*, *CDKN2A*, *RB1*, *GAS1* and *GADD45A*. With *G*^+^ and *G^−^* denoting the two gene sets of an axis, the score *s_c_* for nucleus *c* was the difference between the mean log(1 + counts per 10,000) values across genes in the two sets:

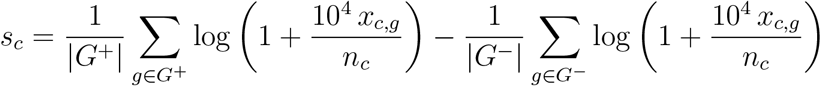

The standardized score *s̄_c_* was obtained by standardizing *s_c_* across nuclei from the tissues in which the axis was defined. The mask *m_c_* was 1 in those tissues and 0 elsewhere; superscripts ch and cy denote the chamber-identity and cell-cycle axes, respectively. Each axis contributed two values: the standardized score multiplied by its mask, and the mask itself. Together, the two axes augmented the 512-dimensional cell-state vector to the 516-dimensional input *z̃_c_* used by the human readout networks in place of *z_c_*:

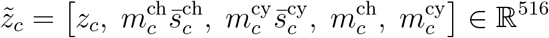

For single-nucleus RNA inputs, and for panel RNA inputs to the mouse configuration, we obtained the cell state *z* by encoding each cell’s measured RNA counts. This allowed chromatin prediction in query cells without ATAC measurements or cell-type labels. Query cells were tokenized as in training, with at most 1,199 detected genes from the scGPT vocabulary. Cells with more detected genes, which occur in the wide view, were truncated to an unseeded random subset of 1,199 genes. Mouse genes were represented by their one-to-one human orthologs, and no cell-state vector was assigned to cells with no detected genes. For the human configuration, *z* was computed from the wide view of the nucleus’s detected genes; for the mouse configuration, it was computed from the panel genes. Each configuration used its selected RNA-encoder checkpoint. The state *z* is the L2-normalized 512-dimensional projection of the classification-token embedding. For the human configuration, chamber-identity and cell-cycle scores were computed from each cohort’s RNA as in training and standardized over the cells of that cohort in which each axis was defined. For each axis, the score and mask were set to 0 outside its applicable tissues. The decoder input comprised *z*, the two masked scores and the two masks.

For the human configuration, RNA counts measured by an imaging panel were calibrated with one detection-efficiency factor per gene before mapping query cells to reference nuclei. Each factor multiplies the counts of its gene in every cell of the dataset. Reference nuclei were sampled from a single corpus (HDMA or ENCODE), optionally restricted to one organ. Groups defined by organ and cell type were eligible if they contained at least 200 nuclei, and up to 1,500 labeled nuclei were sampled per group (random seed 0). Genes shared by query and reference were retained, keeping the first occurrence of each duplicated query symbol. If more than 3,000 genes were shared, the 3,000 with the highest variance of log(1 + counts per 1,000) across reference nuclei were selected. When query cell-type labels were available, each anchor paired a query cell-type group with a reference group, with at least 200 cells in each group. For each anchor, pooled expression profiles of the reference group and the query group were normalized to sum to one over genes. For each gene, the log ratio of its reference share to its query share was computed after adding 10*^−^*^5^ to both shares. The calibration factor was the exponential of the median log ratio across anchors, clipped to [0.02, 50]. Without anchors, factors were estimated in 4 iterations. In each iteration, cells were matched to reference nuclei as described below, the first matching using query expression standardized with its own gene means and standard deviations. Within each iteration, updates used cells whose mean cosine similarity to their reference neighbors was at or above the median. For each gene, the ratio of the mean expression share in matched reference nuclei to that in the query cells was clipped to [0.2, 5] and multiplied into the current factor. The updated cumulative factor was then clipped to [0.02, 50].

A calibrated query cell was assigned the mean encoder state of its 30 nearest corpus nuclei in expression space. After applying the gene-specific calibration factors to the query counts, query and reference profiles were normalized to 1,000 counts per cell and log-transformed. Each gene was then standardized using the mean and standard deviation calculated from the reference nuclei. For each query cell, the 30 reference nuclei with the highest cosine similarity in this space formed its neighborhood *N*_30_(*c*). The query state was computed as the mean of these neighbors’ wide-view encoder states *z*_*n*_^wide^, followed by normalization of the mean vector to unit length:

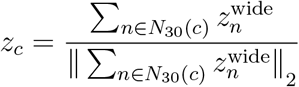

For each RNA axis, the query cell’s two input channels were the separate means of its reference neighbors’ masked scores and masks. For each query cell, the most frequent reference group among its neighbors and the fraction of neighbors assigned to that group were recorded. The distribution of reference neighbors across reference groups was also recorded for each query label.

##### Extracting regulatory features from DNA sequence

We encoded DNA sequence with the AlphaGenome trunk, keeping its pretrained weights frozen and training low-rank adapters. The trunk used the PyTorch implementation in alphagenome-pytorch 0.3, with weights converted from the published AlphaGenome checkpoint. The trunk comprises a convolutional encoder with 128-bp output resolution, a 9-block transformer, and a U-net decoder with 1-bp output resolution and organism-specific output embeddings. AlphaGenome’s original prediction heads were removed. The organism index was set to human for the human configuration and to mouse for the mouse configuration. The input was a 524,288-bp DNA sequence represented by one-hot encoding. The U-net decoder was run on the central 196,608-bp target region with an 8,192-bp margin on each side. The target region comprised 6,144 bins of 32 bp. For each bin, features *H_i_* were obtained by averaging the 1-bp embeddings *E_j_* across its 32 positions, retaining 1,536 channels:

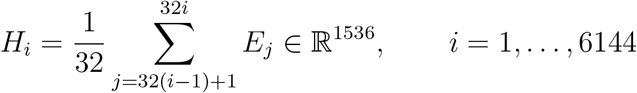

Low-rank adapters of rank 8 and scale 1 were added to the query and value projections and to the two feed-forward layers of the transformer (LoRA), and to the convolutions of the encoder, the decoder, and the output embedders (LoCon). With the pretrained weights frozen, the adapters and the readouts were trained: 4,648,801 parameters in the mouse configuration, of which 2,711,520 were in the adapters and 1,937,281 in the readout. The features *H_i_* were computed once per window and shared by every nucleus evaluated on that window.

##### Predicting chromatin accessibility and gene expression in each cell state

Accessibility in each 32-bp bin was predicted from trunk features using a linear map whose weights and bias were generated from the cell state. This allowed the same DNA sequence to yield different accessibility predictions across cell states, including states absent from training or measured on another platform. A multilayer perceptron mapped the RNA-derived cell-state input *z_c_* of nucleus *c* to a weight vector *w* (*z_c_*) with 1,536 entries and a bias *b* (*z_c_*). The network comprised linear layers with 128, 256, 1,024 and 1,537 output units and used GELU activations. Dropout of 0.2 was applied after the second and third layers. The weights of the linear layers were initialized using Xavier-normal initialization, with biases set to zero:

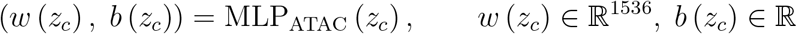

The predicted accessibility of bin *i* in cell *c* was the softplus of the state-dependent linear map of the bin features:

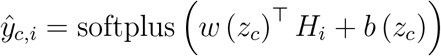

Accessibility targets were defined for individual nuclei. Each fragment contributed one Tn5 insertion at each end and was counted once, irrespective of the duplicate-count column in the fragment file. Insertions were summed in 32-bp bins for each nucleus and scaled by 0.05, following scooby, to obtain the targets *y_c,i_*. We used the Poisson–multinomial loss of scooby, in which a multinomial term scores the distribution of insertions over the *L* = 6,144 bins of a window and a Poisson term with weight 0.2 scores their total. With predicted values and targets each offset by 10*^−^*^6^, the loss of nucleus *c* on a window, averaged over nuclei and windows, was:

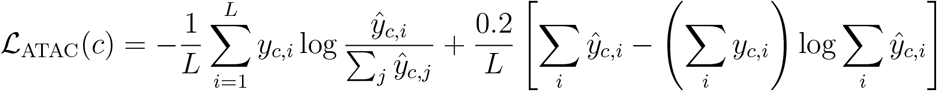

The human configuration includes a second readout that predicts the expression of each gene in a cell from trunk features pooled over that gene’s exons, allowing regulatory variant effects on gene expression to be evaluated from the same sequence and cell state. The mouse configuration uses only the accessibility readout. Because the corpus RNA was 3*^′^*-biased and UMI-deduplicated (SHARE-seq and 10x), within-gene read coverage reflected library chemistry. We therefore predicted gene-level UMI counts for each nucleus. Exons from GENCODE v41 (GRCh38) were collapsed into one interval set per gene symbol. If a symbol occurred on multiple contigs, its longest locus was retained. Within each window, the gene mask identified 32-bp bins overlapping its exons on chromosomes 1–22 and X. With *B_g_* the masked bins of gene *g* within the window, the gene feature *h_g_* was the mean of the bin features over these bins:

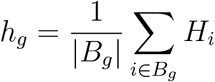

A second multilayer perceptron with the same architecture as the accessibility readout mapped *z_c_* to a weight vector *w*_RNA_ (*z_c_*) and a bias *b*_RNA_ (*z_c_*). With *n_c_* denoting the UMI count of cell *c* and the median computed over training nuclei, the predicted log rate for gene *g* in cell *c* was calculated as follows and clamped at 20:

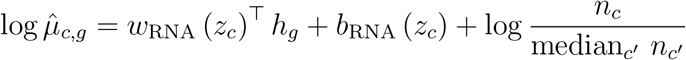

The loss was the Poisson negative log-likelihood against the UMI counts *x_c,g_*, summed over the genes of the window and averaged over nuclei, up to a term that does not depend on the prediction:

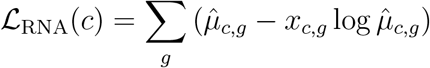

##### Comparison with other deep learning models for DNA sequence

Based on capabilities documented in their publications, ACESO was compared with five sequence-to-function models—scooby,^15^ AlphaGenome, Borzoi,^12^ Enformer and scBasset^14^— and with RNA-to-accessibility methods that do not use DNA sequence. For each model, we recorded its inputs, outputs and output resolution. Four capabilities were assessed: prediction at individual-cell resolution; prediction for unseen DNA sequences, including variant alleles; prediction for unseen cells whose state is specified by RNA alone; and prediction for cells whose RNA was measured using an imaging gene panel. Partial support was recorded where a property holds with a restriction, such as predictions only at called peaks or only for cells of the dataset on which the model was fitted. ACESO adopts scooby’s cell-state-conditioned readout design, whose weights are generated from the cell representation. In scooby’s published multiome model, this representation was obtained with Poisson-MultiVI; ACESO instead uses RNA-derived chromatin-state representations obtained through the procedures described above. The quantitative comparison with scooby is described in Predict lineage-specific accessibility from downsampled RNA panels.

### Innovation and implementation details of Epione framework

#### Eight novel methods for epigenetics analyses developed in Epione

##### Bayesian doublet detection from accessibility mixtures

Epione models the accessible features of a droplet as draws from one cell-type profile or a mixture of two distinct profiles, then compares these hypotheses by their marginal likelihoods. This extends mixture-based doublet identification from expression (DoubletDecon^94^) and genotype data (demuxlet^95^) to chromatin accessibility. Cell-type profiles were inferred from the sample itself, allowing doublet detection and inference of the two parent populations without a reference atlas.

The input is the droplet-by-feature count matrix of *n* droplets, here the 500-bp tile matrix. Counts are binarized (*x_ij_* = 1 when feature *j* has at least one count in droplet *i* and 0 otherwise). Up to 100,000 of the most frequently accessible features were retained. We write *x_i_* for the binarized profile of droplet *i* and *n_i_* = ∑*_j_ x_ij_* for its number of accessible features in the retained set.

To infer cell types, the binarized matrix is transformed by TF-IDF as in iterative LSI: each entry is divided by *n_i_*, multiplied by 10^4^ and by log(1 + *n*/*d_j_*), with *d_j_* the number of droplets in which feature *j* is accessible, and log(1 + ·) is taken. The result is reduced by randomized truncated singular value decomposition to 31 components (left singular vectors scaled by their singular values; seven power iterations). The component with the largest absolute correlation with log *n_i_* was removed if that correlation exceeded 0.5; otherwise, the last component was removed. Each droplet’s remaining 30-dimensional embedding was L2-normalized before constructing an undirected, unweighted 15-nearest-neighbor graph using Euclidean distance. The graph was partitioned by the Leiden algorithm^96^ with the modularity objective at resolution 1.0, giving the cluster *c*(*i* ) of each droplet. The cell types K are the clusters retained by the test described 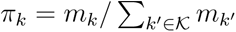

The accessibility profile *p_k_* of type *k* is the posterior mean of a multinomial under a Dirichlet prior centered on the pooled profile *g* of all droplets, with the weight of *c*_0_ = 5 droplets of average depth. With *C_k_* the sum of the binarized profiles of the droplets of cluster *k*, *g* the share of each feature in the summed profiles of all droplets after a pseudocount of 1 per feature, *n̄* the mean of *n_i_* over the droplets of the retained clusters, and *ρ*_0_ the prior doublet rate defined below:

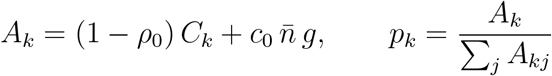

The factor 1 − *ρ*_0_ down-weights every droplet as possibly a doublet. The log-likelihood of droplet *i* as a singlet of type *k* is the multinomial log-probability of its accessible features, and the singlet marginal likelihood sums over types:

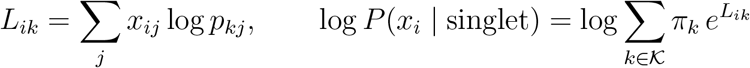

The two nuclei of a doublet contribute different numbers of accessible features, so the share of each parent profile is unknown and differs between droplets. The doublet likelihood of a droplet is therefore the likelihood of a mixture of two type profiles *k* and *l*, integrated over the share *α* of the first parent with a uniform prior:

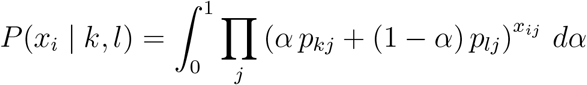

The integral was approximated using 17 equally spaced points in logit *α* from −4 to 4 (*α* ≈ 0.018–0.982), including the change-of-variable weights for a uniform prior on *α*. Candidate pairs are found for each droplet by a coarse search. The three types with the largest *L_ik_* + log *π_k_* are taken as first parents, and for each of them every other type is scanned as second parent, so that the partner of a doublet need not resemble the droplet. A pair is scored by its largest mixture log-likelihood at *α* = 0.2, 0.5 and 0.8 plus the logarithm of its prior weight *ω_kl_* = 2 *π_k_ π_l_*, the prior probability of the unordered pair of two different types. A pair already scanned in the opposite order is skipped, and the six pairs with the highest score form the candidate set 𝒫*_i_*. The doublet marginal likelihood was approximated by summing over the retained candidate pairs with their prior weights, and the log Bayes factor compared this approximation with the singlet marginal likelihood:

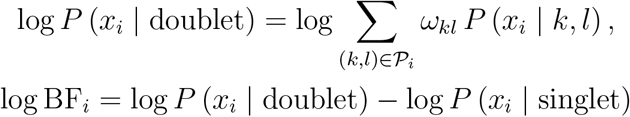

The parent pair reported for a droplet is the candidate pair with the largest *ω_kl_ P* (*x_i_* | *k, l*). Each likelihood is evaluated over the accessible features of the droplet, so that the cost per droplet is proportional to *n_i_*.

Epione used a Poisson-loading model to estimate the fraction of recovered, non-empty droplets containing two or more nuclei,^97^ and used this estimate to set the prior doublet rate. With *λ* nuclei per droplet and *D*_eff_ = 62,500 effective droplets per channel, the number of non-empty droplets is *n* = *D*_eff_ (1 − *e^−λ^*), and *ρ*_0_ is the fraction of non-empty droplets that hold two or more nuclei:

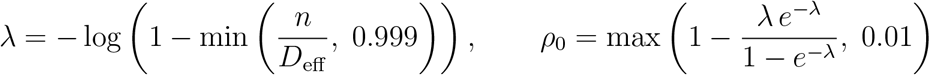

This value of *D*_eff_ reproduces the 10x Chromium rate of about 0.8% multiplets per 1,000 recovered nuclei. For example, *n* = 5,763 gives *ρ*_0_ = 0.048. For inputs exceeding 20,000 barcodes, the loading-rate calculation assumed ⌈*n*/10,000⌉ equally sized channels and used the estimated number of barcodes per channel.

The multinomial treats the accessible features of a droplet as independent draws from a type profile, whereas nuclei of one type differ from each other, so the Bayes factors overstate the evidence. The likelihood-ratio evidence was therefore tempered by a single exponent *w* ≤ 1 to form a generalized Bayesian posterior.98,99 When tempering was applied, the exponent mapped the (1 − *ρ*_0_) quantile of the log Bayes factor to a posterior probability of 0.5. With *ℓ*_0_ = log (*ρ*_0_*/*(1 − *ρ*_0_)) the prior log odds, *q* the (1 − *ρ*_0_) quantile of log BF*_i_* over droplets (linear interpolation) and *σ* the logistic function:

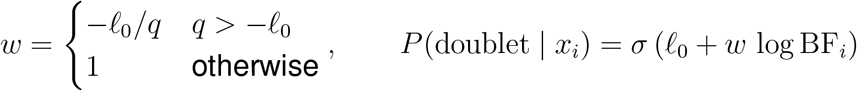

When *q* > −*ℓ*_0_, a log Bayes factor equal to the (1 − *ρ*_0_) quantile *q* mapped to a posterior probability of 0.5, and droplets with larger log Bayes factors exceeded this threshold. Otherwise, the evidence remained untempered, with *w* = 1. The score reported for ranking is the tempered log posterior odds, *ℓ*_0_ + *w* log BF*_i_*. A droplet is called a doublet when its posterior exceeds 0.5, so that the number of calls follows the loading of the run and the chromatin of each droplet decides which droplets are called.

When doublets of one pair of types are frequent, they can form their own cluster, and a cluster used as a cell type explains its own members better than any mixture of two types. Before droplets are scored, Epione therefore asks of each cluster how much of the advantage of its own profile over the other clusters is recovered by a doublet built from them. The test requires at least three clusters and is applied to every cluster of at least 10 droplets, all clusters being tested before any is removed.

A droplet *i* of cluster *k* is evaluated under three explanations. The first is its own cluster, log *P*(*x_i_* | *k*): the multinomial log-probability of the droplet under the profile of cluster *k* with the droplet itself left out, the profile being *C_k_* plus *c*_0_ droplets of the mean depth of all droplets with profile *g*. The second is a singlet of another cluster, log *P*(*x_i_* | singlet, −*k*): the singlet marginal likelihood taken over the other clusters, each weighted by its size among them, the profile of cluster *ℓ* being *C_ℓ_* plus *c*_0_ droplets of the mean depth of that cluster using the pooled profile of all clusters without the per-feature pseudocount. The third is a doublet of two other clusters, log *P*(*x_i_* | doublet, −*k*), computed with the mixture likelihood above from the same profiles and weights (three first parents, six candidate pairs). The advantage of the own profile, Δ*_k_*, is expressed in nats per accessible feature, and *R_k_* is the fraction of it that the doublet explanation recovers:

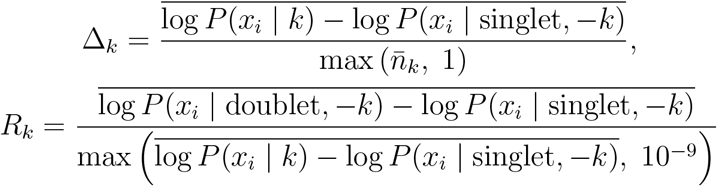

Overlines denote means over the droplets of cluster *k*, and *n̄_k_* is their mean number of accessible features. A cluster is removed from the cell types when Δ*_k_* ≥ 0.1 and *R_k_* ≥ 0.95; the two thresholds were set on a human–mouse mixture (10x hgmm 10k). Droplets from an excluded cluster did not contribute to the cluster-specific counts of the retained types but were still scored against those types. They remained included in the pooled profile used for prior smoothing.

The default model detects doublets formed from two distinct cell-type profiles. For each droplet, **epi.pp.bayes_doublets** stores the posterior probability, log-posterior-odds score, doublet call and most probable parent pair.

### CellScan peak calling by cellular support

The called peak set defines the feature space for peak-based analyses, including cell-by-peak matrices, motif deviations, marker-peak identification, peak-to-gene linking and variant–peak overlap. A peak should therefore be an element that a population of cells opens. ArchR, SnapATAC2 and Signac pool the insertions of a cell group and call peaks with MACS2 or MACS3.23 The pooled track discards cell-of-origin information: twenty insertions may come from two deeply sequenced cells or from twenty different cells, although these cases provide different levels of cellular support. CellScan treats individual cells as sampling units when assessing support for a candidate peak. CellScan uses the number of distinct cells with an insertion in a window as its test statistic and scans the genome with a fixed-width scan statistic.100,101 This number is tested against the number expected from the depth of each cell, the local background and the sequence preference of Tn5.

Each fragment [*s*, *e*) contributed Tn5 insertion sites at *s* and *e* − 1; the input fragment coordinates already incorporated the Tn5 offsets. Insertions at the same position within the same cell were counted once. The chromosomes of the genome table are scanned (chr1–22, chrX, chrY and chrM for hg38). The depth *d_c_* of cell *c* is its number of insertions on these chromosomes, and the depth of a group *g* of cells *𝒞_g_* is *D_g_* = ∑_*c*∈𝒞*g*_ *d_c_*. Each group of cells, for example a cluster, is scanned with its own cells and depths, so that the elements of a cell type are tested against the coverage of that cell type. Groups of fewer than 20 cells are not scanned. The genome is scanned on grid points *x_i_* spaced 10 bp apart along each chromosome, with the 300-bp window *W_i_* = [*x_i_* − 150*, x_i_* + 150). The statistic *K*(*W_i_*) is the number of distinct cells of the group with at least one insertion in the window. *K* is obtained at all grid points of a chromosome in one sweep over the position-sorted insertions with a per-cell occupancy counter, at a cost proportional to the number of insertions plus the number of grid points.

Tn5 inserts preferentially at certain sequences,102 so that windows rich in favored k-mers receive more insertions without being more accessible. CellScan therefore expresses every background rate per unit of Tn5 preference and estimates the preference outside candidate open regions, so that the sequence composition of regulatory elements is not mistaken for enzyme preference.103 To locate candidate open regions before the preference is known, the scan described below is first run on all cells pooled as one group, with a preference of 1 at every non-N base. Each grid point with −log10 *p* ≥ 3 is extended by 1 kb on each side, and insertions and genome positions inside the merged intervals are excluded. Outside them, fragment-start and fragment-end insertions are counted by the forward-strand 7-mer centered on the inserted base; the two sides are kept apart because they see the Tn5 site from opposite strands. For each side, a pseudocount of 1 was added to the count of each 7-mer among insertions and among background genomic positions. Preference was the ratio of the resulting insertion and background frequencies, normalized to a mean of 1 weighted by the background frequencies. The bias *b*(*x* ) at base *x* is the average of the two sides for the 7-mer centered on *x*, and it is 0 where the 7-mer contains N. The preference is fitted once on all cells and used for every group. The summed bias of a window *W* is *B*(*W* ), and the summed bias of all scanned chromosomes, *G*_eff_ , is the size of the genome in units of Tn5 preference.

Accessibility varies along the genome over kilobases, and cell depths differ by orders of magnitude, so both the local background and the depth of each cell determine how many cells are expected in a window by chance. For the background, CellScan takes the rule of MACS,23 the larger of the genome-wide and local rates, per unit of Tn5 bias. With *N* (*L_i_*) the number of deduplicated insertions of the group in the 10-kb window *L_i_* centered on *x_i_* (clipped to the chromosome), the background rate and the expected number of insertions in *W_i_* are:

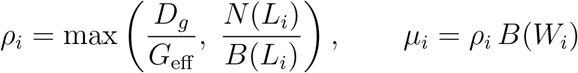

An expected number of insertions is not an expected number of cells: a deeply sequenced cell is more likely than a shallow one to have an insertion in any window, and one cell cannot be counted twice. Under the null, the cells of a group share the background insertions of a window in proportion to their depths. The insertions of cell *c* in *W_i_* are then Poisson with mean *µ_i_d_c_/D_g_*, and the cell is present with probability 1 − exp(−*µ_i_d_c_/D_g_*). For *m* expected insertions, the expected number of distinct cells is:

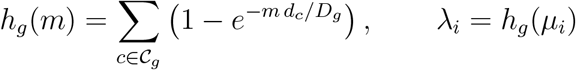

For small *m*, *h_g_*(*m*) is approximately *m* because repeated insertions in the same cell are rare. As *m* increases, *h_g_* approaches the number of cells with nonzero insertion depth in the group. *h_g_* is tabulated once per group on 3,000 log-spaced values of *m* between 10^−6^ and 10 *D_g_*, with cell depths grouped into 1,024 log-spaced bins, and interpolated linearly in log *m*. Under the null, *K*(*W_i_*) is Poisson-binomial, as a sum of independent Bernoulli variables, one per cell. Its upper tail was approximated by a Poisson distribution with mean *λ_i_*:104

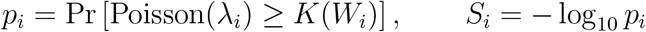

Each cell contributed at most one unit to *K*, while *λ_i_* accounted for the higher probability of observing an insertion from deeply sequenced cells. A grid window is kept as a candidate when *K*(*W_i_*) ≥ 3, *K*(*W_i_*) *> λ_i_* and *S_i_* ≥ 2.

Adjacent grid windows contain largely the same insertions, so that one open element produces a run of significant windows. Candidate grid points separated by at most 150 bp were merged into a candidate region, from which only the highest-scoring window was retained. The summit is then placed with the same statistic: among the insertion positions of the group within 150 bp of the center of the selected window, the summit *x* * is the position whose ±50-bp neighborhood contains insertions from the largest number of distinct cells. When several positions tie, *x* * is the midpoint of the first and the last of them, rounded down.

The maxima from the 10-bp genome scan were adjusted for multiple testing using an effective window count. Within a group, the *n* maxima are adjusted by the Benjamini–Hochberg procedure105 with the number of tests set to the larger of *n* and *G*_eff_ */w* for the window width *w* = 300 bp (about 10^7^ for hg38), and maxima with *q* ≤ 0.05 are kept.

Each group of cells is scanned separately, but all cells must be described in one feature space. By default, peaks were represented as summit-centered intervals [*x* * − 250, *x* * + 250), corresponding to 500 bp before clipping to chromosome boundaries, as in the peak sets of ArchR and SnapATAC2. The peaks of all groups are sorted by decreasing *S*, then by decreasing *K*, and a peak is accepted unless it overlaps a peak already accepted. Peaks that overlap a blacklist interval are removed after merging. CellScan is run by epi.single.call_peaks, and each peak is stored with its summit, *S*, −log10 *q*, *K*, *λ* and the group in which it was called.

The window width, the 10-kb local background and the single maximum per candidate region were selected on a development dataset (ENCODE K562 scATAC-seq, ENCSR332SXG; 30,181 cells) by the F1 score of the 50,000 strongest peaks against bulk ATAC-seq and DNase-seq peaks of the same cell line. The 50-bp half-width of the summit neighborhood was chosen on the same dataset, where it placed the summits of peaks at CTCF sites at a median of 14 bp from the motif, against 45 bp for a half-width of 25 bp.

### BiRMT embedding of sparse accessibility profiles

A cell in scATAC-seq reports a few thousand open sites of 10^5^ to 10^6^ peaks, so that its chromatin state is observed as a sparse binary pattern whose density depends on the number of fragments the cell yielded. To ask which cell populations exist and which regulatory programs separate them, the analysis needs the axes of variation that groups of cells share, separated from sampling noise, in coordinates in which distances reflect differences in programs and not in depth. Latent semantic indexing (LSI) keeps a number of components chosen in advance, whereas the number of distinguishable programs is a property of the sample. Biwhitened random-matrix dimensionality reduction (BiRMT) has three steps. It rescales the binary matrix to equalize average estimated noise variance across rows and columns (biwhitening106). It retains singular components above the predicted noise edge to determine the embedding rank. The retained components are then weighted using shrinkage optimized for estimating cell scores. The rank is the number of chromatin axes that the sample resolves above sampling noise (Table S2.5).

The cell graph, and through it clustering and UMAP, is built on the BiRMT embedding, which is also the input of Harmony integration, imputation weights, metacells for peak-to-gene and enhancer–gene linking, co-accessibility and trajectories.

Cells differ in the number of open peaks they report, and peaks in how often they are detected, so the noise of the binary accessibility matrix varies from entry to entry. TF-IDF and log transforms rescale rows and columns by fixed rules that do not equalize this noise, which leaves the number of components without a reference point. BiRMT applies the biwhitening procedure of Landa et al.,106 which finds one scaling factor per cell and one per peak such that every row and every column of the scaled matrix has the same average noise variance. The input *X* was binarized, and peaks detected in fewer than *c*_min_ = max (5, ⌈2 ln *m*⌉) cells were removed to limit sparse-feature effects on the estimated noise spectrum. *Y* denotes the resulting *m* × *n* binary matrix of *m* cells and the *n* retained peaks, and *d_i_* = Σ_*j*_ *Y_ij_* the number of open peaks of cell *i*. For binary entries, squaring an entry leaves it unchanged, so the adopted quadratic variance proxy reduces to a quantity proportional to that entry. Biwhitening therefore reduces to scaling *Y*, while *α* is estimated as a global noise-scale parameter. The Sinkhorn–Knopp algorithm finds positive vectors *x* (cells) and *y* (peaks) such that the scaled matrix with entries *x_i_Y_ij_y_j_* has row sums *n* and column sums *m*, and the biwhitened matrix carries the square roots of these factors, 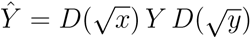, where *D*(·) is a diagonal matrix. The iteration alternates y_j_ ← m/Σ_i_Y_ij_x_i_ and x_i_ ← n/Σ_j_Y_ij_y_j_ from x = 1 and stops when every column sum is within a relative error of 10^−6^ or after 10,000 iterations. A cell can reach the row sum *n* only if *d_i_* ≥ *n*/*m*; cells below this bound are left out of the fit together with the peaks that they leave empty, and are placed afterwards by out-of-sample extension. *Ŷ* is never formed: its products with dense blocks are computed from the index arrays of *Y*, on CPU threads or on a GPU.

Each retained component should carry variation between cells, such as a cell type or a lineage program, and not the sampling noise of Tn5 insertions. Under the random-matrix noise model, the eigenvalue distribution of the normalized noise Gram matrix approaches the Marchenko–Pastur (MP) law. Its upper edge defines the corresponding singular-value threshold used for component selection.106 The noise variance *α* is estimated from a random subsample: with *N* = max(*m*, *n*), *M* = min(*m*, *n*) and *β* = *M*/*N*, min(2,000, *M*) cells (peaks when *n < m*) are drawn without replacement and form the rows of *Ŷ_S_*. With *γ* the number of rows drawn divided by *N*, *α* is the median eigenvalue of their Gram matrix *G* divided by *µ*_MP_(*γ*), the median of the MP law with aspect ratio *γ* and unit variance, obtained by numerical integration of the MP density:107

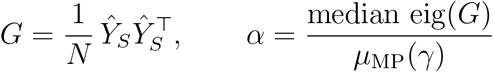

The largest singular value expected from noise is *τ* , and the rank *r* is the number of singular values *s*_1_ ≥ *s*_2_ ≥ *. . .* of *Ŷ* above it, capped at *k*_max_ = 128:

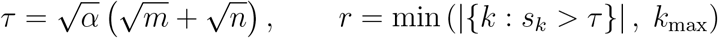

The number *r*_0_ of eigenvalues of *G* above 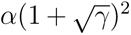 gives a first estimate of the rank, which sets the size of the decomposition. In nested subsamples of the GSE274113 tile matrix, the selected rank increased from 17 to 26, 33 and 37 as the number of cells increased from 9,835 to 49,048, 98,202 and 147,278, respectively.

The components that decide the rank lie just above the noise edge, where signal and noise singular values are close together, and a randomized method that underestimates them counts fewer components than the data contain. BiRMT computes the leading singular values and cell-side singular vectors of *Ŷ* with the randomized block Krylov method of Musco and Musco,108 which resolves singular values next to a dense noise bulk better than subspace iteration at a comparable number of matrix products. From a Gaussian start block Ω of 16 columns, the Krylov space is spanned by the blocks (*Y*^*Y*^*⊤*)*^h^ Y*^Ω for *h* = 0, . . . , *q*, with *q* = ⌈*n_v_*/16⌉, where *n_v_* is the requested number of vectors. Each new block is orthogonalized twice against the previous blocks and then by QR. With *Q* an orthonormal basis of this space, the eigendecomposition *Q^⊤^ŶŶ^⊤^Q* = *R*Λ*R^⊤^* gives the singular values *s* = √Λ and the cell-side singular vectors *U* = QR, with columns *u_k_*. In exact arithmetic, the Ritz approximations do not exceed the corresponding singular values of the full biwhitened data matrix; consequently, the number found above *τ* is a lower bound on the full-matrix count at the same threshold. The requested size starts at *n_v_* = min (max(48, 2*r*_0_ + 16), 2*k*_max_) and is doubled, up to 256, while *r* exceeds *n_v_* − 16. On 2,579 PBMCs (10x PBMC 3k), this decomposition counted 21 singular values above the edge, against 19 for subspace iteration and 32 for an exact decomposition; the 11 further components lay within 2.1% of *τ* and together carried 0.3% of the squared weights of the embedding.

Singular values above the noise edge are inflated by noise, and their singular vectors are only partly aligned with the true ones, the more so the closer they lie to the edge. The Frobenius-optimal shrinker of Gavish and Donoho109 is optimal for recovering the whole matrix, including the peak loadings, which a cell embedding does not use. BiRMT instead shrinks each component by the factor that minimizes the error of the cell scores alone, using the relations of the spiked model between empirical and true singular values and vectors.110 With *κ* = √(*αN*) and the normalized singular value *s̃_k_* = *s_k_/κ*, for a component with *s̃_k_ >* 1 + √*β*, the corresponding signal singular value was estimated using the spiked-model relation:

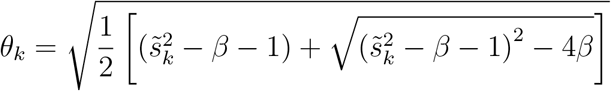

The corresponding asymptotic cell-side alignment cosine was *c*_cell_(*θ*), with the appropriate expression determined by whether cells formed the shorter matrix dimension:

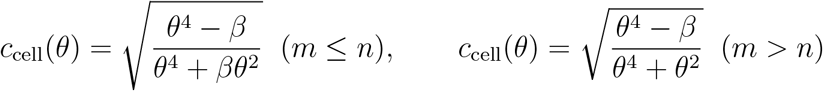

Using the spiked-model estimates, the MSE-optimal multiplier for the empirical vector *u_k_* was the estimated signal singular value on the original scale multiplied by this alignment cosine:

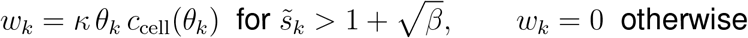

This is the Frobenius shrinker without the peak-side cosine, so that components near the edge keep more weight, most where the peak dimension is long, as in scATAC-seq. To obtain cell coordinates, we reversed the row scaling and divided each row by *d_i_*, expressing the denoised signal per detected accessible feature and reducing dependence on cell depth:

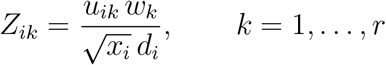

A cell *c* left out of the Sinkhorn fit is placed from its row *Y_c_* over the *n′* peaks of the fit: its scaling factor is *x_c_* = *n^′^*/∑*_j_ Y_cj_ y_j_*, its scores are 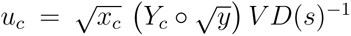, with *V* = *Ŷ^⊤^UD*(*s*)*^−^*^1^ the fitted peak-side vectors and ∘ the entry-wise product, and its coordinates follow as above with max(*d_c_*, 1) in place of *d_c_*.

Cell populations were identified from the BiRMT coordinates using Epione’s shared graph-construction and Leiden-clustering workflow,96 with the same resolution parameter across representations. For each cell, the 15 nearest points in *Z*, the cell itself included, are found by exact Euclidean search, and the distances to its 14 neighbors are converted into connectivities by the fuzzy simplicial set of UMAP,111 in which the directed weights were calibrated toward a target sum of log2 15 and are combined by the fuzzy union into a symmetric connectivity matrix. The Leiden algorithm of igraph is run on the undirected graph weighted by this matrix, with the modularity objective at resolution 1, iterated to convergence.

BiRMT is run by epi.tl.birmt, which stores the cell coordinates together with the rank, the noise variance, the noise edge and the singular values before and after shrinkage.

### OT-batch alignment across donors

A chromatin atlas combines donors, developmental stages and sequencing runs. The batch changes depth, nuclei preparation and the peaks that are detected, so that one cell state lands in different places of an embedding depending on where it was sampled. Batches also differ in cell-state composition: donors contain different proportions of cell types, and developmental stages can include states absent from other stages. A correction must therefore bring one state from different batches together without merging a state present in one batch with a different state of another. OT-batch first builds a joint embedding in which cell-state structure is separated from noise, and then aligns the batches in it by optimal transport. In the first step, each batch’s binarized accessibility matrix was biwhitened to equalize average estimated noise variance across cells and features, then normalized to unit noise scale.106

Counts are binarized, *Y_ij_* = 1 when cell *i* has a non-zero count in feature *j*, and features open in fewer than max(5, ⌈2 ln *n*⌉) of all *n* cells are removed. Each batch is then biwhitened separately, as in BiRMT (see BiRMT embedding of sparse accessibility profiles). Within batch *b* of *n_b_* cells, the retained feature set *P_b_* of *m_b_* features holds the features open in at least max(5, ⌈2 ln *n_b_*⌉) cells of the batch, a floor that is lowered only when a cell of the batch would otherwise be left without a feature. A cell with *d_i_* open retained features can be scaled to its row target only if *d_i_n_b_* ≥ *m_b_*; the fit uses these cells, *n_b_*^in^ in number, and the few other cells are scaled afterwards with the converged feature weights of their batch. For binary counts, the observed entry was used as a working variance proxy, so the Sinkhorn–Knopp algorithm was applied to *Y_b_*, the rows of *Y* in batch *b*: it finds positive cell weights *x_b_* and feature weights *y_b_* (zero outside *P_b_*) such that every fitted cell has the row sum *m_b_* and every retained feature the column sum *n_b_*^in^. The weights are updated alternately from *x* = 1 until every retained column sum is within a relative error of 10^−4^ of its target, for at most 10,000 iterations. The noise variance *α_b_* of the batch is estimated as in BiRMT from *n_s_* randomly sampled rows of the shorter dimension of the scaled matrix (*n_s_* is 500 or the length of that dimension, if smaller), and the batch matrix is brought to unit noise variance, *Ŷ_b_* = *D*(√*x_b_*) *Y_b_ D*(√*y_b_*)*/*√*α_b_*. A feature outside *P_b_* has weight zero in batch *b* only and stays in the joint matrix.

Batch alignment needs one coordinate system in which cells of all batches can be compared, with as many axes as the data resolve above noise. After normalizing the estimated noise scale of each batch, the stacked matrix *Ŷ* of *n* cells and *m* globally retained features was analyzed using a common Marchenko–Pastur-based singular-value threshold. *Ŷ* is factorized by one randomized singular value decomposition112 (51 components, 20 oversampling columns, 3 power iterations), which gives singular values *s_1_* ≥ *s_2_* ≥ … and left singular vectors *U*. The rank *r* is the number of singular values above the edge √n + √m, at least 1 and at most 50. The retained singular values are shrunk with the Frobenius-optimal shrinker of Gavish and Donoho109 for unit noise, which keeps all *r* retained components. The leading singular pair of a biwhitened non-negative matrix approximately follows the inverse square roots of the scaling vectors and captures a dominant scaling-related direction. Retaining this direction can compress angular differences between cell states. It is therefore removed, and the cell coordinates are the remaining *r* − 1 components scaled by their shrunk singular values, centered on the mean over all cells and scaled to unit length per cell. Below, *z_i_*^0^ denotes these uncorrected coordinates of cell *i*, and *ẑ_i_* = *z_i_*/‖*z_i_*‖ the unit-length version of any coordinates *z_i_*.

Batches differ in cell-state composition, so enforcing identical landmark proportions can force cross-state assignments when a state is absent or over-represented in a batch. OT-batch matches each batch to a common free-support Wasserstein barycenter113 with entropic regularization114 and relaxes the barycenter marginal of each batch with a Kullback–Leibler (KL) penalty.115 The barycenter has *K* = min(round(*n*/30), 100) support points *ξ_k_* on the unit sphere (landmarks), with weights *w_k_* that start at 1/*K*. The landmarks were initialized by *k* -means with at most 25 iterations, using up to ⌈50K/*B*⌉ cells sampled without replacement from each of the *B* batches to balance their contributions, then rescaled to unit length. The cost of assigning cell *i* of batch *b* to landmark *k* is the squared chordal distance, *C_ik_*^(*b*)^ = ‖*ẑ_i_* − *ξ_k_*‖^2^. The transport plan *π_b_* of batch *b* keeps the mass *a_i_* = 1*/n_b_* of every cell exactly and penalizes the deviation of its landmark marginal from *w*, with regularization *ɛ* = 0.05 and penalty *ρ* = 0.01, where KL is the generalized Kullback–Leibler divergence, a ⊗ *w* the product measure and **1** the vector of ones:

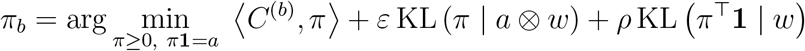

The plan is computed by generalized Sinkhorn iterations in the log domain,115 started from zero landmark potentials, warm-started thereafter from the previous landmark potentials of the batch, and stopped after 200 iterations or when no landmark potential changes by more than 10^−3^ *ɛ*. The soft assignment *R_ik_* of cell *i* to landmark *k* is its row of the plan normalized to sum to one. With *κ* = *ρ*/(*ρ* + *ɛ*), a value of *κ* = 1 corresponds to balanced transport, and *κ* → 0 to an entropic soft assignment of each cell to its nearby landmarks; here *κ* = 1/6, so that the landmark potential acts as a weak bias of each batch toward the landmarks it under-uses. With *ɛ* = 0.05 and other terms held fixed, a cost difference of 0.05 changes the relative assignment weight by a factor of e. On the unit sphere, a squared chordal distance of 0.05 corresponds to approximately 13°. The landmarks were updated from soft-assignment-weighted sums of unit-length cell coordinates, with each cell weighted by the inverse size of its batch, and then rescaled to unit length. Landmark weights were updated as the mean landmark proportions across batches. In each correction round, the plans of all batches are computed and the barycenter is then updated, twice in succession; landmarks, weights and potentials carry over between rounds.

The correction should remove the shift between batches and keep the relative positions of cells within a batch, which encode their differences in state. OT-batch uses the structure of the correction of Harmony,55 in which each cell is translated by a weighted sum of per-landmark offsets; the transport plan replaces the soft clustering of Harmony, and a ridge-shrunk difference of local means replaces its regression. With *S_bk_* denoting the soft cell count assigned from batch *b* to landmark *k*, *µ_bk_* the local center of batch *b* at landmark *k* in the uncorrected coordinates and *µ̄_k_* the center of all batches at landmark *k*, in which each batch is weighted by the fraction of its cells at *k* :

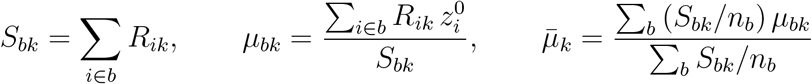

Each cell *i* of batch *b*(*i* ) is moved by the offsets of its landmarks, weighted by its assignments and shrunk toward zero by a ridge of *λ* = 1 cell where few cells of the batch support them:

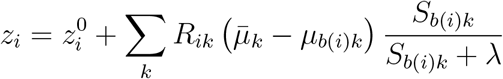

Within a batch, cells with identical assignment profiles received the same displacement. In each round, the plans are recomputed on the unit-length corrected coordinates *ẑ_i_*, while the correction always starts from *z_i_*^0^, which prevents displacements from accumulating across rounds. Rounds stopped when the root-mean-square Euclidean displacement per cell between successive rounds fell below 10^−4^, or after 10 rounds. The corrected coordinates are not rescaled to unit length.

The transport parameters (*ɛ*, *ρ*, *K* and the number of barycenter updates), the use of all features above the floor, the removal of the leading component and the correction from the uncorrected coordinates were selected on three development datasets by the overall integration score, 0.6 × bio-conservation + 0.4 × batch removal. The rank cap of 50, the single decomposition with 3 power iterations and the 500-row sample of the noise estimate were set by run time.

OT-batch is run by epi.tl.batch_correct, which stores the corrected embedding (*r* − 1 dimensions), the uncorrected joint embedding *z*^0^, the rank and the noise scale of each batch.

### Peak-independent enhancer–gene linking

Distal regulatory elements connect cell-state-specific chromatin accessibility to gene expression. Candidate elements may be defined independently of peak calling, such as CRISPR interference (CRISPRi) targets or windows around fine-mapped non-coding variants. Linkers that score only called peaks (ArchR, Signac, SnapATAC2 and Cicero) cannot score such an element when no peak was called on it. Of the 500-bp windows around the fine-mapped expression quantitative trait locus (eQTL) variants used for evaluation, 75% (OneK1K, PBMC peaks) and 73% (GEUVADIS, GM12878 peaks) overlapped no called peak. e2g therefore quantifies Tn5 insertions for each cell in candidate intervals directly from fragment files, allowing variant windows and perturbation targets to be evaluated alongside called peaks. The insertion sites of a fragment [a, *b*) are a and *b* − 1, and chromosomes 1–22 and X are read. *x_ce_* is the number of insertion sites of cell *c* in element *e*, and *τ_c_*, twice the number of fragments of the cell on these chromosomes, is its genome-wide insertion count. Overlapping candidate intervals are counted independently. In the same pass, insertions are counted in a 1-kb window centered on the transcription start site (TSS) *t_g_* of every gene *g*, the gene start on the plus strand and the gene end on the minus strand. For called peaks, *x_ce_* is read from the cell-by-peak matrix, in which counts are capped at 4 per cell and peak.

An enhancer that regulates a gene in a cell state is accessible in that state, so the accessibility of the element in the target cells is evidence for a link. The ratio of observed to expected insertions, however, is unstable for short elements and small groups of cells. e2g therefore estimates the enrichment of each element over the genome-wide background as the posterior mean of a Gamma–Poisson model. The target cells *T* are the cells in which links are sought, one group of cells or all cells. With *N* the summed genome-wide insertion count of the target cells, *n_e_* their insertions in element *e*, and *µ_e_* = *NL_e_/G* the count expected for an element of length *L_e_* under a uniform rate over a genome of length *G* (2.875 × 10^9^ bp, the autosomes of hg38), *n_e_* is taken as Poisson-distributed with mean *λ_e_µ_e_*, with a Gamma prior on the enrichment *λ_e_* of mean 1 and shape *κµ_e_* (*κ* = 1), and the accessibility of the element is the posterior mean:

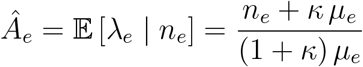

With *κ* = 1, the prior contributed a pseudocount equal to the expected count, shrinking the observed-to-expected ratio toward 1: *Â_e_* = 1 when *n_e_* = *µ_e_*, and *Â_e_* = 0.5 for an element without insertions. The same estimate for the 1-kb promoter window of gene *g* gives the promoter activity *Â_g_*^prom^ (for called peaks, the largest *Â_p_* of the peaks that overlap the window, or 1 when none does), and both enter the model as natural logarithms.

Most enhancers regulate nearby genes, and the contact frequency of two loci decays with their genomic separation approximately as a power law,116,117 from which loop extrusion and domain boundaries produce deviations at particular distances.118 e2g describes each candidate pair by its distance, through a learned spline and a polymer contact kernel, and by the rank of the gene among the genes near the element. With *m_e_* denoting the center of element *e*, candidate pairs on the same chromosome satisfied *s_eg_* = |*m_e_* − *t_g_*| ≤ 250 kb by default; the cutoff was 1 Mb for model training and evaluation. *r_eg_* is the rank of gene *g* by distance among all genes of the annotation within the window of the element (1 for the nearest; at equal distance, the gene with the smaller TSS coordinate first), and enters through the indicator [*r_eg_* = 1] and log *r_eg_*. The log10 distance in bp, floored at 1 kb, *u_eg_* = log_10_ max(*s_eg_,* 1000), enters through the four functions *h*(*u_eg_*) of a natural cubic spline basis119 with knots at 4.40, 5.22, 5.54, 5.77 and 5.96 (25, 166, 350, 589 and 921 kb), the 5%, 27.5%, 50%, 72.5% and 95% quantiles of log10 distance in the training pairs. The contact between element and promoter is the power law of the activity-by-contact (ABC) model,120 *C*(*s*) = (max(*s, s*_0_)*/s*_0_)*^−γ^*, with exponent *γ* = 1.024, flat below *s*_0_ = 5 kb.

Whether an accessible element regulates a gene depends on the share of the regulatory input of that gene that it provides: a strongly accessible element contributes less to a gene surrounded by many other accessible elements than to a gene with few. Following Fulco et al.120 and Nasser et al.,121 e2g normalized the candidate’s contact-weighted activity by the sum of its own contribution and the called-peak background defined below. The activity of the element, *A_e_* = max(*Â_e_* − 1, 0), and of every called peak *p*, *A_p_*, is its shrunken enrichment in excess of the background, in the target cells. For each gene, *D_g_* sums the contact-weighted activities of the called peaks whose center *m_p_* lies within 5 Mb of the TSS, and the ABC score of the pair is the share of the element:

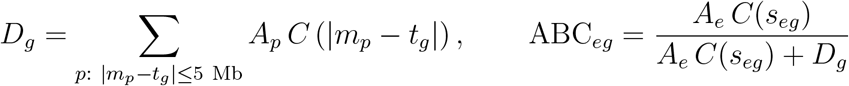

The activity of the element is thus computed for any interval, and the activity of its surroundings from the called peaks, as in the ABC model. The feature is log(ABC*_eg_* + 10^−4^).

Shared cell-state variation can induce accessibility–expression correlations between elements and genes that are not linked. When paired RNA was available, e2g therefore measured their covariation across metacells as partial correlations conditional on the selected cell-state axes. For the metacells, 500 anchor cells are drawn at random without replacement from all cells, and each metacell consists of an anchor and its 99 nearest cells by cosine distance in the chromatin embedding, the sizes used by ArchR. RNA counts and insertions are summed over the cells of a metacell; expression is the logarithm of 1 plus 10^4^ times the share of the gene among the RNA counts of the metacell, and accessibility the logarithm of 1 plus 10^6^ times the insertions in the element divided by the genome-wide insertions of the metacell. Each variable is standardized across metacells. The mean embeddings of the metacells are centered in each dimension, and *Q* is an orthonormal basis of the constant vector and the *K* = 10 leading left singular vectors of the metacell embeddings. Each standardized vector *v* of a gene or an element is projected out of this space, *ṽ* = *v* − *QQ^⊤^v*, and standardized again. The correlation *ρ_eg_* of the two residual vectors across metacells is the partial correlation of accessibility and expression given the *K* axes of cell state. It is computed for pairs within 250 kb and set to 0 for more distant pairs. The model used max(*ρ_eg_*, 0) to retain positive partial correlations after adjustment for the selected cell-state axes.

Distance-related prior information was combined with evidence from element accessibility, promoter activity, the ABC feature and RNA–accessibility covariation. Their coefficients were jointly calibrated by logistic regression on perturbation data. The full model, used when paired RNA is given, has the design vector:

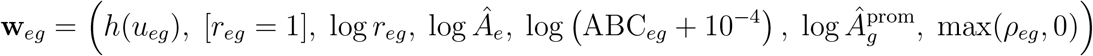

The ATAC-only model, used without RNA, omitted the promoter-activity and covariation terms. Each feature was standardized using the mean *w̄_j_* and standard deviation *σ_j_* of the training pairs. With intercept *b*_0_ and coefficients *β_j_*, the fitted logistic model returned an element–gene link probability:

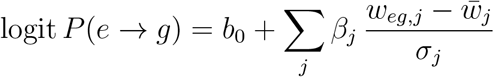

The coefficients of both models were fitted on CRISPRi element–gene pairs (see Benchmark enhancer–gene links, motif occupancy, and transcription factor activity) and are fixed in the package.

e2g is run by **epi.tl.link_peaks_to_genes,** which scores called peaks or supplied intervals against the genes within 250 kb, with the full model when RNA is given and the ATAC model otherwise, and stores for every pair the element, the gene and its TSS, the signed distance, the probability, *ρ_eg_* and each feature.

### Transcription factor occupancy at individual motif sites

The motif of a transcription factor (TF) occurs thousands of times in the open chromatin of any cell state, but the factor sits on a fraction of these matches. Per-site occupancy connects TFs to candidate regulatory elements in each cell population and provides a context for interpreting variants that create or disrupt motif matches. ATAC-seq measures the chromatin and not the protein, so the occupied subset has to be inferred from Tn5 insertions and sequence. Footprint methods (HINT-ATAC22; TOBIAS61; PRINT77) score the depletion of insertions that a bound protein leaves at its motif. Epione combines an accessibility proxy from Tn5 insertions with a binding-affinity term derived from the position weight matrix (PWM) score in an equilibrium occupancy model. The score is a closed-form function of the insertion counts and the PWM score, with four constants that are the same for all sites and factors.

The input is a table of motif sites, one row per motif and site, with coordinates and the PWM log-odds score *s̃_i_* in log base *b* (here *b* = 2), such as the output of a MOODS scan.63 The center *c_i_* of site *i* is the midpoint of its coordinates, rounded down. Each group *g* of at least 10 cells is scored as one pseudobulk.

The model assumes that a factor binds a site in its nucleosome-free state. Short fragments come from nucleosome-free DNA, whereas long fragments can span nucleosomes,122,123 so an insertion from a short fragment is stronger evidence that the site itself is free. Each fragment of a cell of group *g* contributes two Tn5 insertions, at its two ends. *n_gi_* is the number of insertions of the group within *h* = 50 bp of *c_i_*, and *n_gi_*^short^ the number of these that come from sub-nucleosomal fragments, of at most 120 bp. The accessibility of the site is estimated, up to a constant, as 1+*n_gi_*+*λn_gi_*^short^, with a pseudocount of 1 and an extra weight *λ* = 2 for sub-nucleosomal insertions, which thus count three times. Insertion counts were computed once for each unique genomic site center and reused for motif entries sharing that center. Overlapping site windows were merged into disjoint intervals for parallel reading from the tabix-indexed fragment file, and window counts were obtained from cumulative insertion tracks.

An accessible site is not necessarily bound, and weak motif matches in open chromatin are bound less often than strong ones. Epione combines the two in an equilibrium model with nucleosome competition.124–127 A site is wrapped in a nucleosome, free, or bound by the TF, with statistical weights *w_N_* , 1 and *q_i_*, where Δ*G_i_* is the binding free energy, *µ* the chemical potential of the free TF and kT the thermal energy. The probability that the site is free of nucleosomes is *a_i_*; local ATAC-seq insertions provide a proxy for this model quantity:

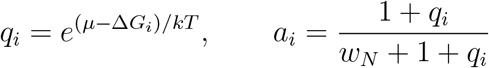

The binding probability was expressed as accessibility multiplied by a binding curve. In the dilute limit (*q_i_* ≪ 1), this was approximated by the product of accessibility and affinity:

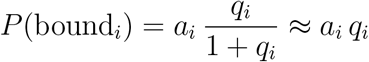

The binding energy is taken as linear in the PWM log-odds score in nats, *s_i_* = *s̃_i_* ln *b*,124,128 so that −Δ*G_i_/kT* is *β s_i_* plus a constant specific to the factor. To rescale PWM-derived energy differences,129,130 *β* was used as an inverse effective temperature and set to 0.5 per nat, making a two-unit increase in the log2 PWM score equivalent to a twofold increase in the accessibility factor. Combining both factors, with *a_i_* estimated by the accessibility proxy above, gives the weight of site *i* in group *g*, *W_gi_* = (1 + *n_gi_* + *λ n_gi_*^short^) *e^βs_i_^*, which is proportional to binding probability within a motif and cell group under the dilute-limit model.

ChIP-seq reference peaks can label multiple nearby sites of the same motif as bound. Epione therefore assigns each site a neighborhood occupancy score by aggregating evidence from nearby sites of that motif. With *R* = 150 bp and *𝒩_R_*(*i*) the sites of the same motif on the same chromosome whose centers lie within *R* of *c_i_*, including *i* itself, the occupancy score of site *i* in group *g* is:

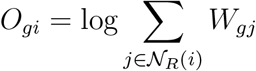

In the dilute limit, the probability that at least one site in the neighborhood is occupied was approximated by the sum of the site occupancies. Thus, *O_gi_* provides a log neighborhood occupancy score up to a motif- and group-specific constant. Sites are sorted by motif, chromosome and center, the neighbors of each site are found by binary search, and the sum is computed in the log domain.

The four constants were selected on ENCODE single-nucleus ATAC-seq of K562 cells (52,807 cells) with ENCODE ChIP-seq as the record of binding, by the median over TFs of the area under the receiver operating characteristic curve (AUROC), on the grid *h* ∈ {25, 50, 100} bp, *λ* ∈ {0, 1, 2, 4} or short fragments alone, *β* ∈ {0.3, 0.43, 0.55} and *R* ∈ {50, 100, 150} bp. All settings with *h* = 50 bp, *λ* of 2 or 4, *β* of 0.43 or 0.55 and *R* of 100 or 150 bp lay between 0.886 and 0.890. Within this plateau, *h* = 50 bp, *λ* = 2 and *R* = 150 bp are the values of the best setting, and *β* was set to 0.5, between its two plateau values.

Within each cell group, sites of the same motif were ranked by *O_gi_* using their neighborhood occupancy evidence. The ranked sites could then be intersected with variants, enhancer–gene links and perturbation targets. The chemical potential *µ* and the PWM constant are specific to each factor and are not estimated, and the accessibility term is a pseudobulk count that grows with the number of fragments of the group; scores are therefore compared between sites of one motif within one group. **epi.tl.tf_binding** returns the occupancy score, the site’s own log weight, and total and short-fragment insertion counts for each motif site and cell group.

### Transcription factor activity in single cells

We estimated TF-associated activity from motif accessibility enrichment within each cell, accounting for GC content and baseline peak accessibility. This measurement, made per cell and per motif, places lineage regulators on a cell map, such as GATA1, KLF1 and NFE2 in erythroid cells and SPI1 in myeloid cells. Single cells contribute few counts per peak, and their technical biases depend on the GC content and accessibility of a peak. The comparison must therefore be made against peaks that share these properties. chromVAR62 does so by drawing random sets of matched background peaks, which makes the score of a cell depend on the draw. Epione groups peaks into strata with similar GC content and overall accessibility, then conditions on each cell’s total count within each stratum. Under the Poisson model, the conditional counts are multinomial over peaks, eliminating the shared depth and stratum-specific nuisance factors and yielding a closed-form first-step activity estimate.

The 879 matrices of the JASPAR 2024 CORE vertebrate collection53 are scanned over every peak on both strands with MOODS.63 The scan uses log-odds matrices with a pseudocount of 10^−4^ and an even background of 0.25 per base, and a score threshold for each motif that corresponds to *p <* 5 × 10^−5^. Peak *i* is annotated with motif *m*, *w_im_* = 1, when one of its sites reaches the threshold, and *w_im_* = 0 otherwise. For peak *i*, with *y_ic_* the count of cell *c*, the two bias covariates are the GC content (the fraction of G or C among the non-N bases of the peak) and the accessibility log10(*N_i_* + 1), where *N_i_* is the total count of the peak over all cells. Each covariate was divided into 30 approximately equal-sized rank bins, breaking ties by peak order. The stratum *b_i_* of a peak was the corresponding bin in the 30 × 30 grid; empty bins were omitted. The counts are modeled as Poisson:

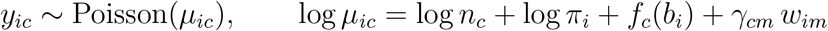

where *n_c_* is the depth of the cell, *π_i_* = *N_i_/*∑*_j_ N_j_* the share of all counts in peak *i*, *f_c_*(*b*) an unrestricted log-rate effect for each cell and stratum, and *γ_cm_* the activity of motif *m* in cell *c*. Given the total count of cell *c* in stratum *b*, *Y_cb_* = ∑*_i∈b_ y_ic_*, the counts are multinomial over the peaks of the stratum with probabilities proportional to *π_i_e^γw_im_^*, which removes *n_c_* and *f_c_*. Under the null *γ* = 0, the expected count is *µ_ic_* = *Y_cbᵢ_ π_i_/*Π*_bᵢ_*, with 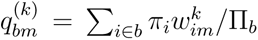With the stratum score *U_cm_* at *γ* = 0 and its Fisher information *I_cm_* are:

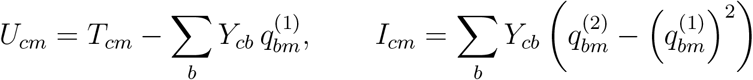

*U_cm_* equals ∑*_i_ w_im_*(*y_ic_* − *µ_ic_*), the motif-weighted excess of the observed over the expected counts of the cell, and the activity was approximated by one Fisher-scoring update from the null, *γ̂_cm_* = *U_cm_/I_cm_*,131 giving a first-order estimate. The computation needs the cells × strata matrix *Y*, the cells × motifs product *T* and two strata × motifs tables, and the count matrix is never densified. For fixed inputs and settings, the scoring procedure is deterministic and uses no random background sampling.

Counts in peaks are not independent Poisson draws: when a matrix counts Tn5 insertions, each fragment contributes two, and peaks vary in accessibility beyond what their stratum explains. As the shrinkage described below weighs cells by their standard errors, the scale of these errors must match the noise of the dataset. Epione estimates one quasi-Poisson dispersion *ϕ* from the Pearson statistic *X*^2^ of the conditional null and scales all standard errors by √*ϕ*.132 With *C* cells, *P* peaks and *B* non-empty strata, *φ* = *X*^2^*/*(*CP* − *CB*); because the fitted *µ_ic_* reproduce every *Y_cb_*, *X*^2^ is computed from the non-zero counts alone. *ϕ* was 1.21 to 1.64 on the development dataset and the three Spear-ATAC screens, in which most non-zero counts equal 2, and 0.63 and 0.86 on the two Perturb-ATAC screens, in which most equal 1. The calibrated score is *z_cm_* = *U_cm_/*√(*φ I_cm_*) and the standard error of the activity se*_cm_* = √(*φ/I_cm_*).

Not every element that carries a motif depends on the TF: many matches lie in elements controlled by other factors, and a motif matched a median of 11.8% of all peaks in the hematopoietic Perturb-multiome dataset on which the method was developed (GSE274113). With equal weights, elements that do not respond to the TF dilute the signal of those that do. Epione therefore extends the effect of a motif on a peak to *γ_cm_β_im_w_im_* and estimates a sensitivity *β_im_* for each motif peak from the first-pass activities, which is one alternating step of a rank-1 Poisson factor model restricted to the peaks of the motif. The sensitivities of each motif are then shrunk toward their mean.133 Peak sensitivities were estimated using first-pass activities centered within the supplied cell groups, for example groups defined by library and cell state. For each motif, the median activity within the cell’s group was subtracted to obtain *γ̄_cm_*. For each motif peak, the one-step Poisson regression of its counts on the centered activities has score *V_im_* and information *J_im_*:

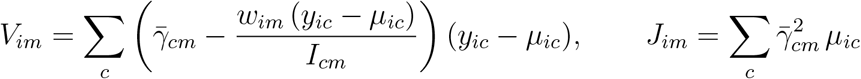

The term subtracted from *γ̄_cm_* removes the peak’s direct contribution to *γ̂_cm_* before estimating its sensitivity. The slope is *β̂_im_* = *V_im_/J_im_*, with sampling variance *s_im_*^2^ = *φ/J_im_*. For each motif, among peaks with *J_im_ >* 0, *β*_0*m*_ was the precision-weighted mean of the slopes. The prior variance *τ_m_*^2^ was estimated by subtracting the mean sampling variance from the mean squared deviation of the slopes around their unweighted arithmetic mean, with negative values set to 0. The posterior mean is clipped at 0 and divided by *β*_0*m*_, as only relative sensitivities matter:

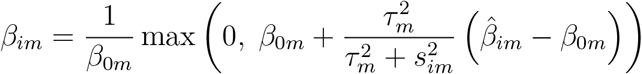

Motifs with fewer than 10 such peaks, *β*_0*m*_ ≤ 0 or *τ_m_*^2^ = 0 keep unit weights. The motif weights become *w_im_β_im_*, peaks with *β_im_* = 0 are thereby removed from the peak set of the motif, and the score, the information, the calibrated score, the standard error and the activity are computed again with these weights and the same *ϕ*.

The precision of the activity estimate of a cell depends on its depth, so shallow cells give noisy estimates with large apparent effects; *z*-scores mix effect size with precision, and raw fold changes rank shallow cells with large chance effects above deep cells with moderate real effects. For each motif, Epione fitted a symmetric, zero-centered unimodal prior to the activity estimates across all cells by penalized maximum marginal likelihood and reported posterior means and standard deviations (adaptive shrinkage134). Under the normal working likelihood *γ̂_cm_* ∼ *N* (*γ_cm_,* se_*cm*_^2^), the prior of motif *m* is a point mass at zero, *δ*_0_, and a mixture of zero-mean normal distributions with weights *ω_km_* on a grid of scales *σ_k_* shared by all motifs. The grid starts at *σ*_1_, one tenth of the smallest standard error, and doubles until it reaches the larger of 8 *σ*_1_ and twice the square root of the non-negative part of the largest value of *γ̂_cm_*^2^ − se_*cm*_^2^, which gives *K* scales:

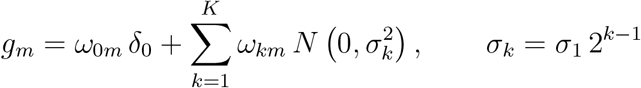

The weights maximize the penalized marginal likelihood over all cells, with *ϕ_N_* the normal density, *σ*_0_ = 0 and a Dirichlet concentration parameter *λ*_0_ = 10 on the null component:

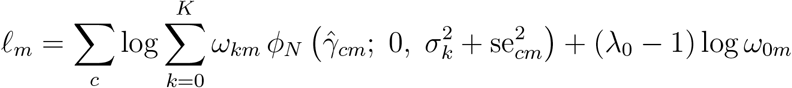

The fit uses expectation–maximization accelerated with SQUAREM,135 from uniform weights, until the gain falls below 10^−6^ (|*ℓ_m_*| + 1) or for at most 200 iterations. The reported activity *γ̃_cm_* is the posterior mean of *γ_cm_* under the fitted prior, and *s̃_cm_* its posterior standard deviation. *γ̃_cm_* is never larger in magnitude than *γ̂_cm_*, with shrinkage toward zero, the conditional model’s reference level, governed by the estimate’s precision and the fitted prior. epi.tl.tf_activity stores, for every cell and motif, the posterior mean *γ̃_cm_* and standard deviation *s̃_cm_*, the calibrated score *z_cm_* and the unshrunken estimate *γ̂_cm_*. The estimated activity is reported on the natural-log effect scale of the conditional model: zero denotes no motif-associated enrichment relative to the reference peak profile, positive values indicate relative enrichment, and negative values indicate relative depletion. TFs sharing the same motif annotation receive the same motif-level signal. Motifs are then ranked by the variance of their activity across cells, and candidate regulators are named by combining the difference of activity between clusters with the correlation, across groups of neighboring cells, between the activity of the motif and the gene score or expression of the TF.

The configuration (the 30 × 30 grid, binary motif weights, the dispersion, the peak-sensitivity step within groups and the posterior mean) was selected on a Perturb-multiome dataset of hematopoietic stem and progenitor cells (GSE274113; 25,318 cells, seven TFs with a loss-of-function perturbation; groups were library and cell state).

### AEGLE spatial domain identification from neighboring spots

A tissue section is organized into anatomical compartments, each with its own regulatory programs: in the embryonic head, for example, pallium, subpallium, diencephalon, hindbrain, cartilage and mesenchyme. To ask which compartments a section contains and where their boundaries run, spots must be grouped by chromatin state. A spot of a spatial ATAC-seq array reports a sparse binary sample of the open sites of the few cells it covers, so the programs that separate two compartments are often weaker than the sampling noise of a single spot. Neighboring spots within a compartment are expected to share regulatory programs, whereas this similarity can decrease across boundaries.

When spots are embedded first and the embedding is smoothed afterwards, by neighbor averaging or by the neighborhood aggregation of a given embedding as in CellCharter,84 the number of components is chosen before spatial pooling. A program below the noise edge of the unsmoothed matrix is then discarded before its neighbors can support it: on a MISAR-seq E11.0 section of 1,258 spots, five components exceeded the edge. Graph neural networks (STAGATE, GraphST, SpatialGlue) pool neighbors while learning the embedding, at the price of training a model on each section. AEGLE (Adaptive Edge-aware Graph-regularized Latent Estimation) instead smooths the noise-equalized spot-by-peak matrix itself over the spot graph, derives the noise edge that this smoothing implies and keeps the components above it. The neighbors of a spot thereby contribute to the decision of what is signal. The graph is then reweighted to reduce smoothing between spots with dissimilar chromatin states, and the domains are called by a Gaussian mixture in which neighboring spots favor the same domain. Every step is linear algebra or expectation–maximization, with no neural network.

AEGLE takes adjacency from the array itself and equalizes the noise with the biwhitening that BiRMT applies to cells (see BiRMT embedding of sparse accessibility profiles), applied here to spots. Each spot is linked to the up to four spots that share an edge with it on the array (epi.tl.spatial_neighbors). The adjacency matrix *A* is binary and symmetric, without self-loops.

With *D* the diagonal matrix of spot degrees, the normalized adjacency is *P* = *D^−^*^1*/*2^*AD^−^*^1*/*2^ and the normalized Laplacian *L* = *I* − *P*. The eigenvalues *ℓ_l_* of *L* lie in [0, 2], and small eigenvalues belong to patterns that vary slowly across the section. Every stored entry of the input matrix is set to 1 and peaks open in no spot are removed, which gives the *m* × *n* matrix *Y* of *m* spots and *n* peaks, with *d_i_* the number of open peaks of spot *i* ; counts and insertion multiplicities are not used. *Y* is biwhitened as in BiRMT, with scaling vectors *x* (spots) and *y* (peaks), which gives *Ŷ*; spots with *d_i_ <* 1.05 *n*/*m*, the cutoff used to exclude low-depth spots, are left out of the fit and receive their scaling afterwards from their own row. The noise variance *α* of *Ŷ* is estimated as in BiRMT from up to 2,000 spots drawn at random. The section is thereby reduced to the two objects that every later step uses: which spots are adjacent, and a biwhitened matrix with a common reference noise variance *α*.

The accessibility profile of a spot can borrow information from surrounding spots while balancing spatial smoothness against fidelity to the observed profile. Averaging a precomputed embedding with its neighbors smooths components that have already been selected. AEGLE instead applies a smoothing operator with a closed-form solution directly to the matrix. It replaces *Ŷ* by the matrix closest to it that varies smoothly over the spot graph, minimizing the squared distance to *Ŷ* plus a penalty on differences between adjacent spots. Related graph-Laplacian regularization is used by GraphPCA for spatial transcriptomes.136 With *X* a spot-by-peak matrix, the penalty tr(*X^⊤^LX*) is the summed squared difference of the degree-normalized profiles of adjacent spots. The minimizer *X̂* is linear in *Ŷ* and is obtained in closed form with the symmetric smoothing operator *S*, a graph low-pass filter of strength *λ* = 8:

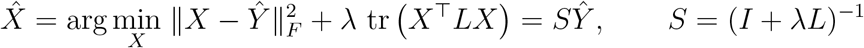

*S* multiplies the spatial pattern that is the eigenvector of *L* with eigenvalue *ℓ_l_* by 1/(1 + *λ ℓ_l_*): a pattern with *ℓ_l_* = 0 passes unchanged, and a pattern with *ℓ_l_* = 1/*λ* is halved. In the interior of the four-neighbor grid, a wave along one array axis with a period of *p* spots has *ℓ* = (1 − cos(2*π*/*p*))/2. With *λ* = 8, a period of 8.7 spots is halved and a period of 20 spots keeps 84% of its amplitude, and a pattern that alternates from spot to spot along one axis or along both is reduced 9-fold or 17-fold. Spatial patterns spanning many spots are therefore attenuated less than spot-to-spot fluctuations.

*S* is applied without being formed. For a block *B*, the product *X* = *S B* is obtained for all columns at once by conjugate gradients on the system (1 + *λ*) *X* − *λ PX* = *B*, started from *X* = *B*/(1 + *λ*) and run until the residual of every column is below 10^−6^ of the norm of that column of *B*, for at most 200 iterations. The leading singular values *s*_1_ ≥ *s*_2_ ≥ *. . .* and spot-side singular vectors *u_k_* of *SŶ* are computed by the randomized block Krylov method used by BiRMT,108 with a Gaussian start block of 16 columns; the number of requested values starts at 48 and is doubled, up to 128, while the rank *r* defined below exceeds it minus 16. Neighbors are pooled at the level of the peak matrix, before any component is discarded, so that the evidence of a whole neighborhood enters the decision of which chromatin programs are present.

Smoothing lowers the noise of every spot, and it also makes the noise of adjacent spots alike. The smoothed noise therefore has spatial structure of its own, which is to be separated from the chromatin programs. The edge √α(√m + √n) that BiRMT uses holds for noise that is independent between spots, and the smoothed noise is correlated between them. Under the independent-noise working model, treating *S* as fixed gives the reference covariance of the smoothed noise between spots as *α S*^2^. The generalized Marchenko–Pastur law describes the limiting noise spectrum under this covariance model,137 whose upper edge has a closed characterization.138 AEGLE uses the upper edge of this reference noise spectrum, computed from the graph Laplacian, to select components, subject to the rank bounds specified below. For the reweighted graph, this edge is a plug-in reference calculated by treating the data-derived graph as fixed.

Treating *S* as fixed and writing *Ŷ* as signal plus noise *E* with independent entries of variance *α*, the *n* columns of *S E* are independent with covariance *α S*^2^ over the *m* spots, whose eigenvalues are *t_l_* = *α/*(1 + *λℓ_l_*)^2^. For sections of up to 6,000 spots, all *ℓ_l_* are obtained by subtracting the eigenvalues of *P* from 1, using a dense eigendecomposition, and carry equal weights *ϖ_l_* = 1/*m*. For larger sections the spectral distribution is estimated by stochastic Lanczos quadrature139 with 24 random sign vectors and 60 Lanczos steps each, with full reorthogonalization. With *γ* = *m*/*n*, the noise edge *τ_λ_* is found from the function *z*(*v* ):

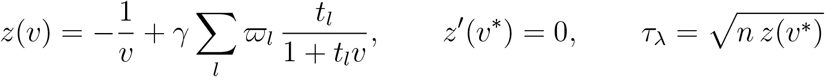

The derivative of *z* has one root *v^∗^* in (−1*/* max*_l_ t_l_,* 0), located by 200 bisection steps. *z*(*v^∗^*) is the upper edge of the limiting eigenvalue distribution of (1*/n*)(*SE*)(*SE*)*^⊤^*, and *τ_λ_* is the corresponding reference upper edge for singular values of smoothed noise; without smoothing (*λ* = 0), it equals the edge of BiRMT. The rank *r* is the number of computed singular values above *τ_λ_*, at most 64 and at least 1. On the E11.0 section, *r* was 5 without smoothing and 10 with the full procedure. Each retained component is weighted by *w_k_* = √(*s_k_*^2^ − *τ_λ_*^2^), the square root of the excess of its squared singular value over the squared edge, used as a heuristic component weight so that a component just above the edge contributes little. As in BiRMT, each spot is divided by its scale to reduce depth-dependent differences between spots with similar programs. The scale of spot *i* before smoothing is *c_i_* = √*x_i_ d_i_*; since the rows of *SŶ* are smoothed, the scale is passed through the same filter. With *c̄* the mean of *c* over spots, the coordinates *Z* of the spots are:

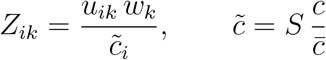

Compartments meet at boundaries, and some are a few spots wide, such as a cell layer or a sheet of cartilage. Across a boundary, adjacent spots can have different regulatory programs. *A* filter that treats all edges alike averages across boundaries, and the stronger the smoothing, the more a thin compartment is absorbed by the tissue around it. As in bilateral image filtering,140 AEGLE lets an edge count in proportion to the similarity of the two spots it joins. Edges joining spots with similar first-pass profiles retain more smoothing weight than edges joining dissimilar spots. The smoothing, the decomposition and the rank decision are first run on the unweighted graph *A*, giving the first-pass coordinates *Z*^(0)^, with *Z_i·_*^(0)^ the row of spot *i*. For every edge (*i*, *i′*) of *A*, the weight is a Gaussian function of the squared distance between the first-pass coordinates of its two spots, with a bandwidth *σ*^2^ equal to the median of these squared distances over all edges of the section:

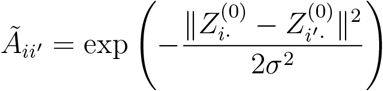

The weights are therefore independent of the overall scale of the embedding, and at least half of the edges receive a weight of at least *e^−^*^1*/*2^ ≈ 0.61. The Laplacian of *Ã*, its spectrum, the smoothing operator, the decomposition of *SŶ*, the edge *τ_λ_*, the rank *r* and the coordinates *Z* are then computed again with *Ã* in place of *A* and the same *λ*; the biwhitened matrix and *α* are unchanged. The second-pass coordinates are divided by their Frobenius norm, which gives *Z̄*. With *P̃* the weighted graph normalized to unit row sums, the feature vector *f_i_* of a spot, row *i* of *F* = [*Z̄, P̃Z̄*], joins its coordinates and the weighted mean of its neighbors’ coordinates, following the neighborhood averages that BANKSY141 and CellCharter append to their features; *F* has 2r columns. Edges between spots with similar profiles support spatial pooling, whereas edges between dissimilar spots are downweighted, helping preserve compartments only a few spots wide.

A compartment is a contiguous piece of tissue, so the domain of a spot is informative about the domains of the spots next to it. A spot with an ambiguous profile is most plausibly part of the compartment that surrounds it. BayesSpace142 and BASS143 express this by a Potts prior on the labels and fit the model by Markov chain Monte Carlo. AEGLE incorporates a Potts-type spatial term into the E-step of a Gaussian mixture through mean-field-style updates, as in hidden Markov random field models.144 Each iteration thereby adds products with the sparse graph to an ordinary mixture fit. Given its domain *g*, the feature vector *f_i_* of a spot is Gaussian with mean

*µ_g_* and a full covariance Σ common to all domains (the EEE model of mclust145), with mixing proportions *π_g_*. The number of domains *K* is an input. The responsibilities *ρ_ig_*, the approximate probabilities that spot *i* belongs to domain *g*, are initialized as the hard assignment of k-means on *F* with *K* clusters (scikit-learn, best of 10 initializations). In the M-step, proportions, means and the shared covariance are updated from the responsibilities, and a ridge of 10^−6^ times the mean variance of the weighted scatter keeps Σ invertible. In the E-step, the responsibility of a spot combines the likelihood of its features with the responsibilities of its neighbors, averaged with the weights *P̃* of the reweighted graph and scaled by the spatial coupling weight *β* = 2:

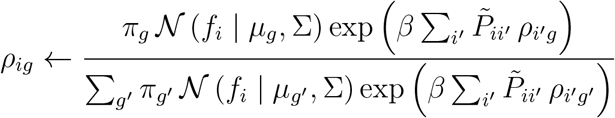

This update is applied three times in each E-step, to all spots at once, starting from the responsibilities of the previous iteration. Because the rows of *P̃* sum to 1, *β* is the gain in log-odds of a domain that holds all neighbors of a spot over a domain that holds none. Edges assigned low weights in *P̃* contribute weakly to the spatial term. M- and E-steps alternate until the mixture log-likelihood changes by less than 10^−6^ of its value, for at most 200 iterations, and each spot receives the domain with the largest responsibility. Each spot is thereby assigned to the compartment that its own chromatin and its neighbors jointly support, encouraging spatially coherent domains with boundaries supported by differences in chromatin state. *λ*, the edge-aware weights and their bandwidth, the single neighbor feature and *β* were selected on three development sections (MISAR-seq E11.0 and E13.5 and a P22 mouse brain section; three seeds each) by the mean adjusted Rand index (ARI) against anatomical annotation. *λ* = 1, 2, 4, 8, 16 and 32 gave 0.412, 0.422, 0.385, 0.462, 0.427 and 0.380. With unweighted edges, *λ* = 8 gave 0.370 against 0.462 with the weighted graph, and the gain came from the two embryo sections (0.532 against 0.355 on E11.0 and 0.415 against 0.315 on E13.5). Bandwidths of 0.5 *σ*^2^, *σ*^2^ and 2 *σ*^2^ gave 0.441, 0.462 and 0.413; zero, one and two neighbor orders in *F* gave 0.430, 0.462 and 0.459; and *β* = 0, 2 and 5 gave 0.456, 0.462 and 0.461, indicating that the additional label-level spatial term provided only a small ARI improvement once spatially informed features were included on these development sections.

AEGLE is run by epi.tl.spatial_domains, which takes the spot-by-peak matrix and the spot coordinates of a section and stores for every spot its domain label together with the features on which the domains were called. The random seed sets the spots drawn for the noise level, the start block of the decomposition and the k-means initialization. The domain label is the grouping variable for the analyses that describe a compartment, such as group-wise peak calling and TF activity summarized per domain.

### Reimplementation and integration of established R and Python algorithms

Each established tool is available in Epione in one of the four forms defined in Epione’s capabilities compared with existing epigenomic approaches. For every tool, this section names the function, the original implementation and its version, the computations preserved by the Epione function and its implementation differences. The outputs compared, the datasets and the measured agreement of every comparison are listed in Table S2.7.

### Read processing and fragment generation

**epi.upstream.fastq_to_fragments** turns the FASTQ files of a single-cell ATAC-seq library into a fragment file with one of three aligners, bwa-mem2, bowtie2 or chromap. The orientation of the barcode read is determined from up to 200,000 reads by comparing the whitelist-match fractions in the original and reverse-complement orientations. On the bwa-mem2 and bowtie2 paths, exact whitelist matches are retained, and other barcodes are corrected using a Cell Ranger-style posterior rule:146 whitelist sequences at Hamming distance 1 are the candidates, each weighted by its exact-match count across the run plus a pseudocount of 1 and by the error probability of the differing base (Phred qualities clipped to [0, 93], with a floor of 5 × 10^−4^ on the error probability), and a read pair is assigned to the candidate with the largest posterior probability when that probability is at least 0.975. Unassigned pairs are aligned and are excluded at fragment calling. On the chromap path, chromap 0.3.2 corrects barcodes itself, with at most one mismatch and a minimum correction probability of 0.9. For Multiome libraries, ATAC barcodes are translated to the paired gene-expression barcodes when the fragment file is written.

All three paths use a minimum mapping quality of 30 and a maximum fragment length of 2,000 bp. bwa-mem2 aligns untrimmed reads locally, so that adapter sequence is soft-clipped at the 3*′* ends; for bowtie2, reads are first trimmed with fastp147 and aligned end to end (--very-sensitive -X 2000). On the bwa-mem2 and bowtie2 paths, alignments are coordinate-sorted and indexed with samtools.148 For these BAM-based paths, a fragment is built from the unclipped 5*′* ends of a read pair, following the Cell Ranger ATAC convention. Both mates must be primary, pass the QC flag filter and form a proper pair on opposite strands of the same chromosome, and the pair must carry a valid barcode, either matched exactly or corrected. The Tn5 offsets of +4 and −5 bp149 define the fragment in 0-based half-open coordinates, the convention of Cell Ranger ATAC and SnapATAC2 fragment files,9 and the two insertion positions used downstream are its start and its end minus 1. As two nuclei can carry fragments at the same coordinates, duplicates are defined within each barcode: records with the same chromosome, start, end and barcode are collapsed into one record whose fifth column holds the number of read pairs. The fragment file is compressed with bgzip and indexed with tabix,150 and the count column is used to calculate the duplicate fraction for each barcode as one minus the number of unique fragment records divided by the sum of their read-pair counts.

Barcode correction was compared read by read with Cell Ranger ATAC 2.2.0. Fragment files from all three paths were compared with Cell Ranger ATAC using unique fragments per cell, per-cell Jaccard indices of fragment coordinates, per-cell TSS enrichment and cluster agreement. Comparisons used one dataset to establish the fragment-end rule and a second dataset processed after that rule was fixed. **epi.upstream.bam_to_fragments** was also compared with make_fragment_file of SnapATAC2 2.8.0 on the same alignments, with max_fragment_length=None for the Epione call, using the Jaccard index of unique fragment records and count agreement among shared records. Differences in soft-clipped 5*′*-end handling were assessed separately.

### Quality control and doublet detection

Three published doublet detectors are provided next to the Bayesian detector described above, for analyses defined on their scores. epi.pp.archr_doublets computes the doublet enrichment of addDoubletScores of ArchR 1.0.3,7 in which synthetic doublets are projected into the embedding of each sample; the workflow and corresponding parameter settings follow ArchR. Singular value decomposition, clustering, UMAP and random sampling use Python libraries. Both implementations involve stochastic steps, so agreement is assessed relative to variation across random seeds. epi.pp.scdblfinder scores cells with the classifier of scDblFinder56 in its configuration for scATAC-seq, in which features are aggregated into 25 meta-features and samples specified by sample_key are scored separately, through pyscdblfinder (version 0.3.0 or later), our Python port of the R package. The Python port was compared with R scDblFinder 1.16.0 on 3,000 cells of a mixture of cell lines with genotype-based doublet calls (GSE162690). epi.pp.amulet calls the pyscdblfinder port of R scDblFinder’s amulet() implementation of AMULET,45 which counts the positions of a cell covered by three or more fragments, exceeding the two-copy expectation of the diploid model, and can therefore also detect doublets of two cells of the same type; on 2.1 million fragments of 4,500 barcodes, its fragment and locus counts matched those of R scDblFinder’s amulet() across the tested configurations. **epi.pp.combine_doublet_scores** combines the AMULET *p*-value and one minus the scDblFinder score using Fisher’s method, after flooring both inputs at 0.001, following the scDblFinder authors’ recommended score-combination procedure. **epi.pp.filter_doublets** removes cells according to the selected method and calling criteria.

### Feature matrices and gene activity

**epi.pp.add_tile_matrix** builds per-cell counts in 500-bp windows of the genome, the feature space of addTileMatrix of ArchR 1.0.3, which exists before any peak is called. The tile width follows ArchR. The default paired-insertion mode uses both fragment ends, counts a fragment only once within a tile and weights each contribution by the fragment-file read-pair count. Epione stores the counts for every chromosome of the chromosome table, without insertions on the mitochondrial chromosome, whereas ArchR stores a binarized matrix excluding chrM and chrY by default; steps that need presence or absence binarize the matrix themselves.

**epi.tl.add_gene_score_matrix** computes the gene score model of ArchR (addGeneScoreMatrix of ArchR 1.0.3), in which accessibility in the gene body and its upstream extension receives the full distance weight, accessibility farther away is downweighted with distance, and neighboring genes constrain the regulatory domain subject to minimum and maximum extension limits. The distance-weighting function and corresponding default parameter settings follow ArchR, with the implementation differences described below. The fragment-store implementation is written in Python and has the following implementation differences: a fragment with both ends in one tile counts once, a tile belongs to a domain by its center, and the range of inverse region lengths that scales the gene-size weight is taken within each chromosome.

**epi.tl.contact_gene_score** uses power-law contact weights and competition between genes in place of the ArchR model’s distance-weighting and boundary rules. Counts in each 500-bp tile, capped at 4 per cell as in the ArchR model, are weighted by a power-law contact prior based on the distance from the tile center to each gene body within 100 kb (the kernel *C* of the enhancer–gene linker, with *γ* = 1.0 and a floor of 500 bp). For each tile, weights are normalized by their sum over genes within this range. Weighted counts are then summed per gene and scaled to 10,000 per cell. The parameters were selected on a 10x PBMC multiome dataset using the median, across 2,000 highly variable genes, of the per-gene correlations between gene scores and RNA expression across metacells.

### Cell-state embedding, clustering and batch integration

**epi.tl.iterative_lsi** follows the iterative scheme of ArchR7 on the binarized cells × features matrix without forming a full normalized copy of it. For a binary input, the normalized matrix is determined by the positions of the non-zero entries, one number per cell and one per feature; Epione stores these numbers and regenerates bounded row blocks of the normalized matrix inside every product that the decomposition requires, on CPU threads or on a GPU. With *r_i_* the number of selected features open in cell *i*, *c_j_* the number of fitted cells in which feature *j* is open, *n_t_* the number of fitted cells and *λ* = 10^4^, the normalized value of an open entry is:

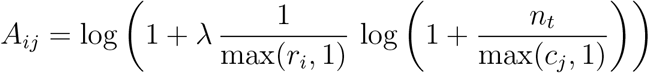

This normalization, termed TF-logIDF here, places the logarithmic inverse document frequency inside the outer logarithm, whereas the default log(TF–IDF) variants of ArchR (LSIMethod = 2) and Signac (method = 1) use the ratio *n_t_/c_j_*. The additional logarithm compresses the range of feature weights. Each round computes 30 components with the randomized singular value decomposition of Halko et al.112 using the scikit-learn algorithm and its matrix-free CPU/GPU implementations (10 oversampling columns; automatic power-iteration selection: seven when the requested rank is below 10% of the smaller matrix dimension, otherwise four; LU normalization). The first round uses up to 500,000 of the most frequently open features at or below the 0.995 quantile of non-zero feature frequencies; its cells are clustered (20 nearest cells by cosine distance, fuzzy connectivities as in UMAP, Leiden at resolution 0.2), and the next round uses the 25,000 features with the largest variance, across these clusters, of the log-transformed fraction of cells in which the feature is open, each cluster weighted equally. When there are more than 10,000 cells, each non-final round is fitted on a random sample of 10,000 cells, and all cells are projected onto the fitted singular vectors; the final round is fitted on all cells. Components whose Pearson correlation with log10(depth + 1) exceeds 0.75 in magnitude are dropped, and the retained components are centered and scaled to unit variance across cells. The listed numbers of components and variable features, frequency quantile, non-final sampling limit, *λ* and depth-correlation threshold match the corresponding ArchR defaults. The final round defines a projection model with which new single-cell or bulk profiles are placed among the cells of an atlas; for bulk ATAC-seq, each profile is turned into 250 pseudo-cells as in projectBulkATAC of ArchR (**epi.tl.project_bulk_atac**). The matrix-free reduction was compared with the earlier implementation that formed the matrix, on tile matrices of 49,048 to 147,278 cells of GSE274113 and on a matrix of 10^6^ cells.

In addition, Epione implements the LSI of ArchR with its three TF-IDF variants, its projection of new profiles and its per-cell scaling in an ArchR-compatible model that preserves ArchR’s normalization and LSI projection rules, so that a reduction fitted in ArchR can be used from Python. **epi.tl.combined_dims** joins several reduced dimensions of the same cells as addCombinedDims does. **epi.tl.harmony** is a port of R harmony 1.2.455 as addHarmony of ArchR calls it. The port emulates the Mersenne-Twister generator of R, its sample.int and the shuffle of the C++ library, and, with matching input embedding, settings and seed, reproduced the R embedding within numerical tolerance in the reported comparisons.

**epi.tl.add_impute_weights** and **epi.tl.impute_matrix** smooth a sparse per-cell signal, such as gene scores, with the diffusion operator of MAGIC151 in the block-wise form of ArchR; with rng=”R”, the block permutations reproduce R’s sample function for the single-threaded ArchR reference setting. With matching input signals, embeddings, parameters and block assignments, the imputed values agreed with ArchR within numerical tolerance in the reported comparisons. **epi.tl.add_module_score** scores each cell for a set of features relative to background features of matched overall signal, as addModuleScore of ArchR does, with the random numbers of R for the given seed. **epi.tl.add_trajectory** is the supervised trajectory of addTrajectory of ArchR: a smooth curve is fitted through at least three groups in a given order, and cells are projected onto the curve by nearest-neighbor matching. Cells retained after distance filtering receive rank-based pseudo-times in (0, 100]; cells outside the specified groups are considered only when use_all is enabled.

### Motif analysis and transcription factor activity

Motif matches annotate candidate recognition sequences for transcription factors (TFs) in regulatory elements and provide sequence annotations for the TF activity, occupancy and regulon analyses described here. **epi.tl.add_motif_matrix** scans every peak on both strands with the log-odds matrix of each motif (pseudocount 10^−4^, uniform background) and annotates a peak with a motif when a window meets the score threshold corresponding to a nominal background tail probability of 5 × 10^−5^; matrices and thresholds are computed with MOODS,63 and the function stores the binary peak-by-motif matrix. On a GPU, the score of a matrix at a position is obtained as the cross-correlation of the one-hot encoded sequence with the matrix, so that all matrices of one length are applied to a batch of peaks at once by a one-dimensional convolution in single precision. As a match is a threshold decision, the convolution decides only the windows whose score lies farther from the threshold than a margin above its rounding error (16 times the first-order bound of a single-precision sum, plus 10^−6^), and the remaining windows are rescored in double precision in the column order and with the early-termination test of MOODS. Windows containing N or other non-ACGT bases, or extending beyond a peak boundary, are not scored, and peaks with an uninterrupted A/C/G/T run shorter than 7 bp are scanned by MOODS on the CPU. In the reported comparisons, the GPU and CPU scans produced identical binary peak-by-motif annotations (see Measure runtime and memory use at atlas scale).

epi.tl.compute_deviations computes chromVAR-style deviation *z*-scores for each cell and motif:62 accessibility deviations relative to counts expected from the aggregate peak profile and each cell’s depth, corrected and standardized using background peaks matched for GC content and accessibility. Epione uses nearest-neighbor background peers, held fixed during deviation computation. The default analytical mode approximates the background moments, whereas the sample mode explicitly computes deviations for the supplied background peak sets. Three downstream analyses from ArchR were ported and compared with ArchR 1.0.3 using matched input matrices from its tutorial project (10,660 cells): **epi.tl.var_deviations** ranks motifs by the variance of their *z*-scores across cells (getVarDeviations); **epi.tl.correlate_matrices** correlates group-mean motif *z*-scores with group-mean gene scores or expression of the corresponding factors across groups of 100 neighboring cells; and **epi.tl.positive_tf_regulators** retains the gene–motif pair with the largest absolute correlation for each factor and flags it as a candidate positive regulator when this correlation exceeds 0.5 with a Bonferroni-adjusted *p* below 0.01 and the largest difference of its mean motif *z*-score between two clusters lies above the 0.75 quantile over factors.

### Enhancer–gene linking and gene regulatory networks

**epi.tl.peak_to_gene** follows addPeak2GeneLinks of ArchR 1.0.3: cells are pooled into up to 500 neighbor groups in the embedding, and candidate peak–gene associations within 250 kb of the gene’s transcription start site are scored by correlations between peak accessibility and gene expression or gene scores across these groups. The requested number and size of the groups, distance window and Pearson correlation test follow the corresponding ArchR settings. Epione averages the values of the two matrices as they are stored, finds neighbors by cosine distance and retains all generated groups without overlap filtering, whereas ArchR scales each group to 10^4^, takes the logarithm, uses Euclidean neighbors and drops groups that share more than 80% of their cells with an earlier group.

epi.tl.contact_links scores the called peaks around a gene by the activity-by-contact share,120,121 computed with the contact kernel of the enhancer–gene linker and the share of in-peak counts of the target cells as activity, and, in the abc_pcor mode requiring paired RNA, multiplies this share by 0.05 plus the positive part of the gene–peak partial correlation, conditioning on the other peaks within 250 kb of the gene’s transcription start site. The abc mode uses the activity-by-contact share alone. The partial correlations are read from a sparse estimate of the precision matrix of the gene and its peaks across 500 metacells (graphical lasso with an L1 penalty of 0.05^152^), so that each gene–peak association is evaluated conditional on the other local peaks, which can help distinguish peaks with similar pairwise correlations. The form of the score and its constants were selected on K562 CRISPR interference pairs (9,700 pairs closer than 1 Mb, 466 positives).

epi.tl.fit_contact_gamma estimates the exponent of the contact kernel for the profiled sample using excess co-accessibility as a proxy for contact frequency. Peak-pair correlations are summarized in 14 equally spaced log-distance bins between 5 kb and 1 Mb, and the mean interchromosomal correlation is subtracted. The exponent is fitted in log–log space using bins with positive excess, or from the distance-dependent expected contact frequency of a Hi-C map when available.

epione.scenic is an independent reimplementation of the SCENIC+ 1.0 pipeline10 in numpy and numba that contains no code of pycisTopic, pycistarget or scenicplus and runs independently of the original packages’ reference environment. The reference comparisons used numpy 1.26.4, pandas 1.5 and scikit-learn 1.3.2; several outputs depend on the scikit-learn version, numpy build and Python process hash seed. epi.scenic.run_topic_models fits the latent Dirichlet allocation models of pycisTopic153 to the binarized cells × regions matrix; epi.scenic.run_cistarget and epi.scenic.run_dem test region sets for motif enrichment against a rankings database (cisTarget154) and against the other sets of a collection, and unite the hits into one cistrome per TF; epi.scenic.region_to_gene and epi.scenic.tf_to_gene fit the gradient-boosting models of SCENIC+ and GRNBoost2;155 and eRegulons are assembled by gene set enrichment analysis and scored per cell with AUCell156 and per cell type with the regulon specificity score,157 as in SCENIC+. Topic modeling and tree fitting each provide fast and reference-matching modes. The backend used in the workflow has a multithreaded topic sampler and histogram-based tree models that bin the predictors once for all genes; these use the same model families as SCENIC+ with implementation-specific sampling and tree-fitting choices, and are evaluated against the reference’s variation across random seeds. The reference-matching backend of these two steps and the implementations of the remaining steps were evaluated against the original outputs under matched inputs, parameters, random-number streams and ordering conventions. The comparisons used pycisTopic 2.0a0 (lda 3.0.0), pycistarget 1.1 with ctxcore 0.2.0 and scenicplus 1.0a2 (arboreto 0.1.6, scikit-learn 1.3.2) on the 10x Multiome human cerebellum dataset of the SCENIC+ tutorial (2,392 annotated cells and 436,234 consensus regions for the topic-model comparisons). The downstream eRegulon assembly and scoring comparisons used 2,313 multiome cells and matched reference inputs; the gene-based, region-based and specificity scores of 199 eRegulons in 16 cell types were identical to those of scenicplus. For genomes or regions without an official database, epi.scenic.motif_score_db builds the rankings from the best MOODS match of each region.

epi.grn.pando runs the four-step Pando workflow,76 whose default model regresses the expression of each target gene on products of the expression of a TF and the accessibility of a nearby region that carries its motif, through pypando (version 0.1.2 or later), our function-by-function Python port of Pando 1.1.1. The function prepares from AnnData objects the inputs that Pando reads from Seurat and Signac objects. The port re-implements the R routines that determine the result (the pivoted QR decomposition and coefficient summary of glm, p.adjust, the elastic-net path of glmnet with the fold assignment of R’s random number generator, and the interval operations of Signac and GenomicRanges) and covers the model classes of Pando other than those fitted through Stan. On 2,000 cells of the 10x PBMC multiome dataset with 150 target genes, the 8,127 candidate regions, their assignment to genes and all 1,240,962 motif matches were identical to Pando 1.1.1 (R 4.4.3), and, in this comparison, the linear model returned matching sets of 24,642 terms and 104 modules.

### Cross-modal integration and RNA–ATAC prediction

epi.tl.wnn implements weighted nearest neighbor analysis from the STAR Methods of Hao et al.81 for cells measured in two or more modalities. The kernel, the bandwidth, the affinity ratio, the modality weights and the weighted similarity follow the definitions of the paper. In Epione, a cell is a member of its own neighbor set, and with more than two modalities the cross-modality affinity is averaged over the other modalities. It was compared with FindMultiModalNeighbors of Seurat 5.4.0 on the same embeddings of the 9,631 cells of the 10x Multiome PBMC dataset.

epi.tl.peakvi embeds the cells of a cell-by-peak matrix with PeakVI59 by calling the implementation of its authors in scvi-tools58 and reimplements no part of it. On the PBMC dataset (9,631 cells, 29,542 peaks; scvi-tools 1.4.2), the latent representation stored by the function was identical in every element to that of a direct call to scvi-tools with matching inputs, model and training settings, and seed.

Five published translators between RNA and accessibility are implemented behind one interface, epi.translate.prepare, epi.translate.fit and the predict method of the fitted model. In the comparison, all five methods were trained on the same cells, the same 3,000 highly variable genes and the same peaks (peaks open in at least 0.5% of the prepared cells), each in the representation that its original expects. scButterfly,25 scPair72 and multiDGD74 are adapted from their MIT-licensed code with network, losses and schedule unchanged, and JAMIE73 from its GPL-3 code, with the geodesic distances of its correspondence search computed by Dijkstra’s algorithm. The reference checkout of BABEL24 used in this comparison did not include a license file, so Epione implements the architecture and objective given in the Materials and Methods of the paper; the placement of batch normalization, the clipping norm and the epoch limit, for which the paper gives no value, are choices of this implementation. For multiDGD, which has no encoder, the latent vector of a new cell is fitted on the source modality alone before the other modality is decoded, so that the predicted modality of a held-out cell is never part of the input. Predictions are scored against the measured profiles of held-out cells with thirteen metrics in four categories following the evaluation framework of the scTranslation benchmark:158 whether predicted cells still separate into cell types, whether each cell and feature is predicted accurately, whether predicted cells are distributed like measured cells, and whether open and closed features are ranked correctly (epi.translate.evaluate and epi.translate.summarize). Reference agreement was evaluated on the pre-specified metric–direction pairs against the implementation of each method distributed with the benchmark (commit 8bf1d63), on the 10x Multiome PBMC dataset (9,631 cells; fold 0 of five folds stratified by cell type as test set, 6,933 training cells) with seeds 0, 1 and 2 for both implementations. For each metric–direction pair included in the agreement test, the criterion was met when the absolute difference between the two seed-averaged values was at most the larger of twice the reference-seed standard deviation and a metric-specific floor.

### Tn5-bias correction and transcription factor footprinting

epi.tl.hint_footprints, epi.tl.hint_match_motifs and epi.tl.hint_differential are a direct port of the footprinting, motif-matching and differential commands of HINT-ATAC22 in the Regulatory Genomics Toolbox (RGT 1.0.2, commit 66f5fbb3), as functions that take BAM files and data frames; they use the trained hidden Markov models and bias tables of RGT. Two default settings differ from the RGT command-line defaults: the paired-end model is selected automatically for paired-end data, and the differential analysis uses the bias-corrected signal. The port was compared with RGT 1.0.2 on human B-cell and T-cell ATAC-seq (chromosome 4; 6,007 peaks; 83 JASPAR motifs).

epi.tl.multi_scale_footprint_region computes the multi-scale footprint score of PRINT77 for footprint sizes from 4 to 200 bp. It keeps the window geometry, the statistic and the smoothing of scPrinter, the implementation of PRINT, and computes them from three separately supplied inputs: the insertions of the region read from the fragment file, a bias track from a bias model, and a null distribution of the insertion ratio, where scPrinter reads a genome-wide cell-by-base-pair insertion matrix and a precomputed genome-wide bias track. With matching insertion and bias tracks and the published PRINT dispersion-model weights, the function reproduces scPrinter’s footprint-scoring operations, and epi.tl.tf_binding_score applies the binding model of PRINT to these scores. With a hexamer table estimated from the dataset and a normal approximation to the binomial null, footprint scores can be computed without pretrained bias or dispersion networks. epione.models.seq2print uses the network blocks and the training objective of seq2PRINT77 unchanged and adapts its data-loading and training pipeline, so that the network is trained from the fragments of a dataset: for each peak summit, 1,840 bp of sequence and a 1,000-bp window of insertions and bias are read from the genome and the fragment file, and cell groups are modeled by low-rank updates of the frozen network (LoRA159).

### Sequence-to-function models and variant effects

epione.models.chrombpnet is a PyTorch rewrite of ChromBPNet13 (official code at commit 09938fd): layers, initialization, region filters, loss weights, augmentation and stopping rule follow it. It differs in three points. The signal is read from the fragment file of a cell population instead of a bigWig, regions are held as tables in memory, and on a CPU the 75-bp profile convolution is computed in double precision. The ChromBPNet models released by ENCODE are read into the PyTorch networks without TensorFlow and used through the same functions as models trained in Epione. Agreement was measured with identical weights (the three ENCODE GM12878 models of fold 0 on 512 sequences), with identical data, and after training both implementations from scratch on the 10x Multiome PBMC granulocyte-sorted 3k dataset with three seeds each.

epi.tl.scbasset is a PyTorch rewrite of scBasset14 (official code at commit aed3a6f), which predicts from the sequence of each peak the cells in which it is accessible and gives the weight vector of each cell in the final layer as its embedding. The network, the initialization, the peak split, the early-stopping metric and the optimizer follow the official code, and its weight files load into the PyTorch network. Batches are drawn from a random permutation of all training peaks in each epoch, where the official pipeline shuffles genome-ordered peaks within a buffer of 2,000. The two implementations were compared on the 10x Multiome PBMC 10k dataset (9,631 cells; 29,542 peaks) with matched peaks, reference sequences, targets and splits, for up to 200 epochs with three seeds per implementation.

epione.models.scooby prepares the sequence windows, cell embeddings and insertion targets of scooby15 from an Epione dataset, reading the insertions of each training window from the fragment file; the model, its adaptation and its loss are imported from the scooby package. The targets were compared with those that the data loader of scooby computes from its genome-wide insertion matrix, on a mouse brain spatial ATAC-seq sample (GSE308623; 7,131 spots).

epione.models.grelu wraps a ChromBPNet model, a seq2PRINT model or any PyTorch module that takes one-hot sequence in the model container of gReLU78 and calls gReLU for variant scoring, in silico mutagenesis and base attribution; no gReLU function is reimplemented. The effect of a variant is the difference between the model output for the sequence with the alternative allele and for the sequence with the reference allele. In the CPU comparisons with gReLU 1.1.0, the output of a wrapped model equaled that of the Epione model for all ten combinations of model and output, and the variant effects, mutagenesis scores and attributions equaled those of direct calls to gReLU.

### Chromatin contacts and three-dimensional genome organization

The functions of epi.bulk.hic compute insulation, boundaries, domains, compartments and loops from a .cool file by the definitions of either HiCExplorer or cooltools, allowing samples to be compared using the same selected algorithm and parameter settings. With the HiCExplorer definitions, they run a port of hicFindTADs, hicPCA and hicDetectLoops, and compare_matrices, correlate_matrices and differential_tads are ports of hicCompareMatrices, hicCorrelate and hicDifferentialTAD.67,68 The port performs the operations of HiCExplorer 3.7.6 and of its matrix library HiCMatrix 17.2 in the original order, without importing HiCExplorer, and was compared with them in the same Python environment. Differential TAD analysis follows the single-threaded reference semantics. With the cooltools definitions, the functions are wrappers: they build the chromosome view and the expected values, call cooltools69 and cooler160 and pass on their tables; they were compared with direct calls to cooltools 0.7.1 (cooler 0.10.4) on GM12878 contacts at 25 kb (chromosomes 17–22).

For single-cell Hi-C, epi.single.hic.impute_cells and its embedding function include a direct PyTorch port of Higashi70 (official code at commit 42702a8), which predicts contact counts for triplets consisting of one cell and two bins with a hypergraph neural network trained on all cells jointly. The port covers intra-chromosomal contacts; the batch-effect correction and the co-assay signals of the original are outside its scope. As in the original code, the parameter list given to Adam in the first two training stages names the node-embedding auto-encoders twice, and Epione passes this list unchanged. The port (PyTorch 2.6.0) was compared with the original (PyTorch 2.0.1) on 1,430 mouse embryonic stem cells161 at 1 Mb with three seeds per implementation: the hyperedges, their split and their counts were identical, and, when supplied with both the original trained weights and the reference cell-node attributes, Epione gave identical cell embeddings and imputed values with a maximum absolute difference of approximately 1.3 × 10^−6^.

### Spatial epigenomics and copy number

epi.tl.spatialglue is a direct port of SpatialGlue 1.1.5^75^ (commit 7c976d8), which learns one embedding per pixel of a spatial ATAC–RNA-seq or CUT&Tag–RNA-seq section from both modalities and the pixel positions, with learned per-pixel weights for combining the modalities. The network, graphs, loss, optimizer and preprocessing follow the reference implementation. The port replaces a deprecated sparse-tensor constructor, sets the random seed inside the function and runs mclust through pymclustR, a Python port of the R package. On the postnatal day 22 mouse brain dataset released with SpatialGlue (9,196 pixels after filtering) with three seeds, the joint embeddings and the modality weights were identical to those of the original package, and the 18 domains agreed with an adjusted Rand index of 1.

epi.tl.cnv calls, for each retained cell and 100-kb genomic window, a loss, a normal state or a gain from the fragment depth of the cell, with the algorithm of epiAneufinder:66 the depth profile of each cell is corrected for GC content, cut into segments where the distribution of counts changes, and segment states are assigned from trimmed segment means after within-cell normalization. Epione re-implements the functions of epiAneufinder 1.1.5 step by step in Python with the same parameter names and values; epi.tl.cnv_subclones groups the cells by Ward clustering of their state profiles, and epi.tl.cnv_karyotype_measures summarizes aneuploidy and heterogeneity.162 On the 16-cell sample data of the package and on the SNU601 gastric cancer cell line (3,160 cells and 26,003 windows after filtering), the state of every cell in every window and the subclones for 2 to 6 groups were identical to those of epiAneufinder 1.1.5 (R 4.4.3).

### Dataset-specific analyses

#### Analysis details of the human and mouse reference multiome datasets

The human reference multiome corpus used for ACESO comprised 2,038,905 nuclei from 147 samples in which RNA and chromatin accessibility were profiled in the same nucleus. To represent developing and mature cell states, we combined a fetal multi-organ atlas with adult-tissue datasets: the Human Development Multiomic Atlas (HDMA; SHARE-seq), with 566,274 nuclei from 50 samples of nine organs at post-conception weeks 10–23 (heart, skeletal muscle, brain, liver, eye, skin, thymus, spleen and thyroid), and 97 ENCODE 10x Multiome samples of 13 organs from donors aged 16–69 years, with 1,472,631 nuclei, including 66 heart samples (accessions in the key resources table). Heart contributed 1,219,072 nuclei (59.8%) from 74 samples and was represented in both cohorts. HDMA nuclei retained the original study’s cell-type annotations, grouped here into 29 classes; for the adult arm, a publicly released cell-type annotation of the same ENCODE libraries was matched by library accession and barcode (key resources table) and provided labels for 359,098 adult nuclei.

For sparse-panel cross-modal prediction, we used multiome profiles from mouse embryos at the stages of gastrulation and early organogenesis, which precede the earliest human fetal samples and at which cell states change within hours. We used a subset of the 10x Multiome dataset GSE205117 comprising 43,123 nuclei from nine samples at E7.5, E7.75, E8.0, E8.5 and E8.75. Nuclei and cell-type labels were taken from the original study’s quality-controlled set, with genomic coordinates referenced to mm10. The replicate 2 samples of E7.5, E8.5 and E8.75 (16,110 nuclei) were withheld from fine-tuning of the reference-state model and from training of the RNA encoder, whose training and validation pool comprised the other six samples (27,013 nuclei; 25,663 for training and 1,350 for validation). The sequence decoder was trained on all 43,123 nuclei.

RNA counts and ATAC fragments were matched using the assay-specific barcode scheme for nuclei called as cells by the data providers. For the ENCODE 10x Multiome libraries, ATAC barcodes were reverse-complemented and translated to the RNA barcode space using the paired 10x ARC inclusion lists, which paired 99.96% of the RNA-called ENCODE nuclei with fragments. To define held-out nuclei and genomic target regions for evaluation, the 147 samples were divided into 123 training samples (1,742,354 nuclei), 12 validation samples (129,362 nuclei) and 12 test samples (167,189 nuclei), with each library assigned entirely to one split. Each genome was divided into windows of 196,608 bp assigned to eight folds of contiguous blocks, of which fold 3 was kept for testing and fold 4 for validation; each window was predicted from a 524,288-bp input centered on it. Pairing, gene vocabulary and partitions are detailed in Table S7.1.

### Align RNA profiles to chromatin-defined cell states

Reference chromatin states were computed with EpiAgent (see Encoding cellular regulatory states from RNA). For the human corpus, the pretrained model was used without fine-tuning, so that nuclei from fetal and adult tissue of 19 organs and from two assays were embedded in a common space learned by EpiAgent from human single-cell ATAC-seq data, providing a shared target representation across donors, organs and assays; 97.5% of the nuclei received a state. For the mouse corpus, mouse fragments were placed into the human cCRE vocabulary by liftover (654,033 of 1,355,445 cCREs retained), preserving the pretrained token embeddings, and the model was then adapted to mouse embryos by fine-tuning on the 27,013 nuclei of the six training samples with its unsupervised feature-extraction objective. With the fine-tuned states, nearest-neighbor transfer of cell-type labels to the withheld samples reached an accuracy of 0.689, compared with 0.569 for the pretrained model.

The RNA encoder was trained to map each nucleus’s RNA profile to its reference chromatin state. In the human configuration, each batch was presented through a gene subset of 50 to 1,200 genes drawn at random at every step, to train the encoder to infer cell state from gene sets that differ in size and content, as targeted panels do, including panels built around the marker genes of one tissue and applied to cells of another. Half of the subsets were drawn uniformly from the 39,028 genes of the corpus, and half were expanded around seed genes in the alphabetically ordered gene list, which groups gene families that share a name prefix (for example HOX, KRT, RPL). Nuclei were drawn by corpus and organ with a probability proportional to the square root of the size of the stratum, so that heart received 28.7% of draws instead of 61.7% under uniform sampling.

In the mouse configuration, each batch simulated imaging-panel RNA measurements, with fewer genes and fewer molecules per cell than single-nucleus RNA-seq. The template was the MERFISH atlas of mouse embryos (see Map predicted regulatory element accessibility onto embryonic anatomy): the MERFISH input panel comprised the 480 of its 500 genes that have a one-to-one human ortholog in the scGPT vocabulary, and MERFISH depth was defined by the distribution of counts per cell in its embryos up to E8.75. Half of the batches used the MERFISH panel, and half used a random panel of 100 to 1,000 genes drawn from the 5,000 most variable genes, with a depth in proportion to the size of the panel. With *x_c,g_* the count of gene *g* in cell *c*, *n_c_* the panel count of the cell and *d_c_* the depth drawn for it, the thinned count was drawn as *x̃_c,g_* ∼ Binomial (*x_c,g_,* min (1*, d_c_/n_c_*)), so that cells already below the drawn depth kept their counts.

Both encoders were optimized with Adam, and checkpoints were selected by the lowest loss on validation nuclei excluded from training. Each encoder was trained before its decoder, which used the encoder-derived states. Reference-state computation, subset construction, sampling, optimizer settings and the selected checkpoints are listed in Table S7.1.

### Train ACESO on full transcriptomes and sparse gene panels

The selected encoders produced the states on which the decoders were trained. To accommodate platform-dependent gene coverage at inference, the human encoder was applied to every nucleus in four views (all detected genes, the Xenium Human 5K panel, 2,000 random genes and the human orthologs of the MERFISH panel), and one view was randomly selected for the nuclei in each training window; the mouse configuration used one view, the MERFISH panel at the MERFISH depth. Each training window was paired with 16 nuclei (human configuration) or 64 nuclei (mouse configuration) drawn uniformly from all training nuclei regardless of sample or tissue. The adapters and readouts were trained with AdamW and the parameter groups and learning rates of scooby, on the accessibility loss and, in the human configuration, the expression loss with a weight of 10^−5^ (see Predicting chromatin accessibility and gene expression in each cell state). The human configuration was trained for 14,000 steps; for the mouse configuration, the checkpoint with the highest correlation between predicted and observed insertions on windows of fold 4 was used (step 14,500).

The decoder was then fine-tuned with a contrast term that compares two groups of nuclei of the same cell type that differ along a named axis, such as developmental stage or cell cycle. For a subset of training windows, nuclei were sampled in two equal-sized groups, *E* and *L*, differing along one axis. Predictions and observed insertions of each half were summed over its nuclei and over adjacent bins, which gave *P_E,k_*, *P_L,k_* and *T_E,k_*, *T_L,k_* for pooled bin *k*. The predicted total of each half was rescaled to its observed total over the window, *µ_E,k_* = *P_E,k_* ∑_*k′*_ *T_E,k′_* / ∑_*k′*_ *P_E,k′_* and likewise *µ_L,k_*, and the predicted and observed split proportions were the shares of group *L* in the pooled bin, *p_k_* = *µ_L,k_/*(*µ_E,k_* + *µ_L,k_*) and *q_k_* = *T_L,k_/*(*T_E,k_* + *T_L,k_*). The split loss is the Kullback–Leibler divergence between the observed and the predicted split, weighted by the insertions of the pooled bin and averaged per insertion:

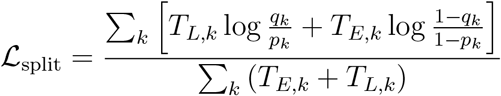

On each window, this term was rescaled to the magnitude of the accessibility loss, ℒ_axis_ = (sg [ℒ_ATAC_] */* sg [ℒ_split_]) ℒ_split_, where sg denotes the stop-gradient operator. In the mouse configuration, the two halves were two embryonic stages of one cell type, or the lower and upper halves of an RNA-derived axis within the cell type (the G2/M score and the first two components of the transcriptome within the cell type). In the human configuration, they were the lower and upper third of the cell-cycle score within one sample and cell type (225 contrasts) or two post-conception ages of one organ and cell type (353 contrasts).

The human configuration was also trained on cell-type and organ contrasts, because the regulatory elements that distinguish cell types within an organ, and the same cell type between organs, can inform the cellular and tissue contexts of variant effects. The insertions of the labeled training nuclei of each organ and cell type were pooled into 125 reference accessibility profiles, and on half of the training windows nuclei were drawn from a pair of groups: two cell types of the same organ (415 pairs) or the same cell type in two organs (145 pairs). Two terms were added on these windows: a profile term ℒ_profile_, the Poisson–multinomial loss between the two group-mean predictions and the two pooled profiles, and a contrast term ℒ_contrast_, the split loss between the two group-mean predictions with the pooled profiles as observations, each rescaled as ℒ_axis_. The total loss was ℒ = ℒ_ATAC_ + ℒ_RNA_ + ℒ_axis_ + ℒ_profile_ + ℒ_contrast_, with each contrast term evaluated on its corresponding window type.

The mouse checkpoint after contrast fine-tuning was selected by its agreement with measured within-cell-type accessibility changes on the validation genomic fold: the Pearson correlation between predicted and measured log2 fold changes between E8.75 and E8.0 at 1,228 differential peaks of fold 4 was highest at step 4,000 of an 8,000-step run. The human configuration was fine-tuned for 7,937 steps. These are the final mouse and human configurations of ACESO; the settings of decoder training and of fine-tuning are listed in Table S7.2.

### Analysis details of the Epione benchmark datasets

The reference measurements and primary metrics for each benchmark task are described in Epione’s capabilities compared with existing epigenomic approaches; the datasets and the scoring of each task follow here. The primary metric of every tool was averaged over the datasets of the task (for peak calling, HepG2 and MCF-7; for enhancer–gene links, the PBMC dataset), and each tool’s result on each dataset is listed in Table S2.1. The tools compared, the settings shared by all tools of a task, filters, seeds and threads are listed in Table S2.9, and software versions in the key resources table.

### Compare Epione outputs with reference implementations

The comparisons with the original tools used public datasets or the tutorial and test data of the original tool, among them the ArchR hematopoiesis tutorial (10,660 cells), the SNU601 cell line for copy number, the single-cell Hi-C data of Nagano et al.161 (1,430 cells) and, for the RNA–ATAC translators, the 10x Multiome PBMC dataset (9,631 cells). Integer-valued outputs, discrete sets and tables, and replayed random-number streams were assessed for exact agreement. Floating-point outputs were compared by the maximum absolute difference, against a threshold of 10^−13^, 10^−8^ or 10^−6^ according to the computation; partitions by the adjusted Rand index, embeddings by the Procrustes similarity, and rankings by the Jaccard index of the top entries and the Spearman correlation. For training comparisons, models were trained with three seeds per implementation using the same data split, and for every evaluation metric the means over seeds, *m̄* _E_ for Epione and *m̄* _R_ for the original, were evaluated against the agreement criterion |*m̄*_E_ − *m̄*_R_| ≤ max(2*s*_R_, *f*), with *s*_R_ the standard deviation of the seeds of the original and *f* a floor specific to the metric. The criteria of every class of output are listed in Table S2.8 and every comparison in Table S2.7.

Of the 483 comparisons with 24 original tools or tool groups, 135 were classified as exact (identity was required, or the measured difference was 0), 284 met their threshold, 56 did not, and 8 were reported as measured values without a threshold. The single Epione environment occupied 8.23 GB with 467 packages, compared with 40.3 GB for the 14 distinct environments in which the original tools were run.

### Detect doublets in genotype- and species-labeled mixtures

The likelihood model and the ranking score of the Bayesian detector were developed on the GSE162690 cell-line mixtures (genotype labels7) and the 10x hgmm 10k mixture (species labels), on which the two thresholds of the cluster test were set. The detector was evaluated on three further datasets: a 10x snATAC-seq pool of PBMCs from three donors (GSM545717145; 300 doublets and 5,134 singlets by genotype), and the human–mouse mixtures 10x hgmm 5k (4,347 droplets, 114 species doublets) and hgmm 10k Next GEM (8,993 droplets, 381 species doublets). Doublets formed by nuclei from the same donor or species are not distinguished by these reference labels and were treated as negatives for every tool. Each detector was run with three seeds, and the AUPRC of each dataset, averaged over seeds, was averaged over the three datasets; differences between detectors were assessed by a paired bootstrap of 1,000 resamples of droplets within each dataset.

### Call peaks in cell lines and compare them with bulk reference profiles

The datasets for peak calling were ENCODE single-nucleus ATAC-seq of HepG2 (10,335 cells) and MCF-7 (16,877 cells), with A549 as a third, secondary dataset. The peaks of every caller were centered on the summit, set to 500 bp and made non-overlapping in the order of the caller’s own score, and the 50,000 strongest peaks were scored. Precision *P* was the fraction of these predicted peaks that overlapped the union of the bulk ATAC-seq peaks and the DNase-seq peaks of the cell line, and recall *R* was the fraction of DNase-supported bulk ATAC-seq peaks recovered by at least one predicted peak; the primary metric was *F*_1_ = 2*PR/*(*P* + *R*). CellScan, MACS3 in Epione and SnapATAC2 were also compared on GM12878 cells from human–mouse mixtures (249 to 4,395 cells), at a peak width of 150 bp.

### Resolve hematopoietic populations and align donors across batches

For the clustering comparison, four 10x Multiome datasets (human brain, lymph node, E18 mouse brain and PBMCs) were labeled from the paired RNA, and for the hematopoiesis data of Satpathy et al.41 (18,803 cells) each label was the FACS gate from which the cells were sorted (16 gates). Every tool received the cell-by-peak matrix released with the dataset, and each embedding was scored with the procedure of the SnapATAC2 benchmark: Leiden clustering of an exact 50-nearest-neighbor graph, with the resolution scanned to match the number of label classes, and the AMI against the labels, averaged over three repeats and then over the five datasets. With the cell-score shrinker of BiRMT, the mean AMI was 0.709, compared with 0.682 with the Frobenius shrinker and 0.691 without shrinkage (Table S2.5).

The datasets for batch alignment were the SEA-AD multiome of the middle temporal gyrus (12 donors, 70,312 nuclei), the adult multiome of the Heart Cell Atlas v2 (10 donors, 139,835 nuclei) and four 10x PBMC Multiome runs (34,328 cells), with labels from the paired RNA and the donor or the run as batch. Corrected embeddings were scored with scib-metrics60 from the unscaled metric values, and the primary metric was the overall score *S* = 0.6 *S*_bio_ + 0.4 *S*_batch_ of the mean bio-conservation and the mean batch-removal score, averaged over the three datasets.

### Identify spatial domains in embryonic mouse brain sections

The sections were the E15.5 and E18.5 sections of the MISAR-seq dataset,42 with the anatomical annotation of contiguous regions released with the data as reference. Every method received the 50,000 most accessible peaks of the section and the number of annotation categories and was run with five seeds on each section; the ARI against the annotation was averaged over seeds and then over the two sections.

### Benchmark enhancer–gene links, motif occupancy, and transcription factor activity

The two e2g models were fitted on four sets of CRISPRi element–gene pairs with matched single-cell multiome data from IGVF: K562 pairs of the ENCODE-rE2G benchmark51 and HCT116 and WTC11 pairs, 13,275 pairs with 600 positives in total. Model terms and the strength of the L2 penalty were selected by the AUPRC of out-of-fold predictions, with genes assigned to five folds within each set, and both models were then refitted on all pairs without class weights, retaining the observed label prevalence of the assayed CRISPRi pairs, of which 4.5% were positive, in model fitting. In this selection, the AUPRC rose from 0.369 with the distance terms to 0.454 with accessibility and ABC, and to 0.485 with promoter activity and covariation.

For external evaluation using evidence distinct from the CRISPRi training pairs, e2g was assessed against natural genetic variation: fine-mapped eQTL variant–gene associations provide external genetic evidence for candidate regulatory relationships involving the variant-containing element. A pair was positive if the variant had a posterior inclusion probability of at least 0.5 in a 95% credible set of the gene; comparison negatives were the protein-coding genes with a TSS within 1 Mb of a positive variant and no credible set containing it. The datasets were ENCODE GM12878 single-nucleus ATAC-seq with GEUVADIS lymphoblastoid eQTLs (33,636 pairs, 1,236 positives) and a 10x PBMC multiome with OneK1K eQTLs of seven cell types pooled (38,742 pairs, 1,499 positives), scored by AUPRC with a paired bootstrap of 1,000 resamples of pairs.

To assess whether occupancy scores added information beyond local accessibility, each score was compared with the plain number of Tn5 insertions within 100 bp of the site, as an accessibility-only baseline. The datasets were ENCODE single-nucleus ATAC-seq of GM12878 (36 eligible TFs), HepG2 (131) and MCF-7 (38). Sites were MOODS matches of JASPAR 2024 CORE matrices53 in peaks called on the pooled fragments, labeled bound when their center lay in the conservative IDR peaks of the ENCODE ChIP-seq of the factor; a TF was eligible with at least 200 bound and 200 unbound sites and a bound fraction of at least 5%. AUROC was computed for each TF, and the primary metric was the median over eligible TFs, with a paired bootstrap of 1,000 resamples of TFs.

In CRISPR screens with an accessibility readout, the guide assigns each cell to a perturbed TF or to the non-targeting control; reduced activity of the targeted TF’s own motif was used as the benchmark expectation. The datasets were Spear-ATAC CRISPRi screens (GSE168851) in K562, GM12878 and MCF-7 cells (25 TFs each) and Perturb-ATAC knockout screens (GSE116249, GSE116285) in GM12878 cells (5 TFs) and keratinocytes (4 TFs). Comparisons were made within strata *s* (library and cell state), with weights *w_s_* ∝ *n*_KO*,s*_, proportional to the number of perturbed cells in each stratum and normalized to sum to 1. With *x̄_m_* the mean activity of motif *m* over the perturbed (denoted KO) or non-targeting (NT) cells of a stratum, the change of a motif is Δ*_m_* = ∑*_s_* *w_s_*[*x̄_m_*(KO*_s_*) − *x̄_m_*(NT*_s_*)]. The rank score of a perturbed TF is 1 − (rank(Δ_own_) − 1)*/*(*M* − 1), with the rank of its own motif among the *M* motifs taken in ascending order of Δ*_m_*, so that the score is 1 when the targeted TF’s own motif shows the largest decrease, and its AUROC is ∑*_s_* *w_s_* AUC*_s_*(−*x*_own_), the area under the ROC curve for separating the perturbed from the control cells of each stratum by the negative of their own-motif activity.

Each metric was averaged over the perturbed TFs and then over the five datasets (Table S2.6).

For gene activity, the gene scores of Epione, ArchR, SnapATAC2 and Signac were compared on two 10x Multiome datasets, human brain (3,020 cells) and lymph node (12,073 cells): for each of 2,000 highly variable RNA genes, the Pearson correlation between gene score and RNA was computed across metacells, and the primary metric was the median of these correlations.

### Measure runtime and memory use at atlas scale

Wall-clock times for the reimplemented tools and their original implementations were recorded during the output comparisons described above, for 57 computational steps of ten tools, and each new method was timed against the procedure that it replaced in a single run of each on inputs of about 100,000 cells (Tables S2.2 and S2.9). For the workflow from fragments to gene scores, the fragments from 13 libraries of GSE274113 contained 149,989 barcodes with at least 1,000 fragments, from which random subsets of 10,000, 25,000, 50,000 and 100,000 barcodes were drawn. Each tool ran five steps in one process (import and quality control, the 500-bp tile matrix, dimensionality reduction, the nearest-neighbor graph with clustering and UMAP, and gene scores) on 8 cores, with a memory limit of 110 GB and a time limit of 12 h (Tables S2.3 and S2.4).

The GPU and CPU implementations were compared on the hematopoiesis peak matrix of ArchR (10,705 cells × 232,272 peaks) and on 128,509 cells × 250,000 candidate cis-regulatory elements of GSE274113. The LSI embeddings of the two devices agreed at an absolute cosine similarity of at least 0.999999, and the nearest-neighbor sets, the 11,593,234 peak–motif matches of the motif scan and the Leiden partitions computed from the BiRMT embeddings were identical, demonstrating agreement between the CPU and GPU paths on these test datasets. Agreement and wall time of every function are listed in Table S2.10.

### Analysis details of the held-out mouse embryo multiome dataset

#### Predict lineage-specific accessibility from downsampled RNA panels

The mouse configuration of ACESO was evaluated on a mouse embryo multiome dataset not used in any ACESO training step, in which each nucleus’s RNA provided the sparse input, and its paired ATAC profile provided the reference measurement. GSE280587 comprises 10x Multiome profiles of six wild-type mouse embryos, two each at E7.75 (whole embryo), E8.5 and E9 (heart-enriched dissection); with the RNA quality thresholds of the original study, 48,270 nuclei were kept. Cell-type labels were transferred from the training nuclei of GSE205117 by a nearest-neighbor vote in RNA space. Up to 1,500 labeled nuclei per embryo were drawn at random, of which 8,606 had enough insertions to be scored. Accessibility was evaluated at the 4,476 peak intervals of 143 genomic windows: 28 windows of the test fold, 28 drawn at random from the training folds, and 87 around chamber marker genes. Results are reported for E7.75 and E8.5, within the stage range of the training corpus (E7.5–E8.75), for E9, beyond it, and for all nuclei pooled.

For each test nucleus, counts from a random 1,000-gene panel were thinned to the MERFISH depth scaled in proportion to panel size (see Align RNA profiles to chromatin-defined cell states), producing an imaging-panel-like sparse RNA input for nuclei with measured chromatin accessibility: a median of 210 counts per nucleus. ACESO was compared with scooby, which predicts single-cell accessibility from sequence and a cell embedding and received the same count matrix through its own scVI encoder, with its decoder trained on the same samples and genomic folds. Two reference predictors estimated the accessibility of a test nucleus from the measured ATAC of training nuclei, those with the cell-type label of the test nucleus (type mean) or the 30 nuclei with the most similar full transcriptome (Closest k30), providing reference predictions based on cell identity or full-transcriptome similarity.

For evaluation, predicted profiles were rescaled to each nucleus’s measured insertion total within the evaluation windows and compared with observed regional counts. For nucleus *c* and region *p*, the expected count *µ_c,p_* = *F_c_ λ_c,p_/*Λ*_c_* distributes the measured insertions *F_c_* of the nucleus in the 143 windows in proportion to the predicted rate *λ_c,p_* summed over the bins of the region, relative to the rate Λ*_c_* summed over all bins of the windows. For single nuclei, the AUROC and the AUPRC of *µ_c,p_* over the regions were computed for each nucleus, with the regions that carry a measured insertion as positives, and the median over nuclei was reported. For cell types, expected and measured counts were summed over the nuclei of each cell type and transformed to *v_t,p_* = log2(CPM*_t,p_* + 1) for cell type *t* and region *p*. For the across-peak correlation, CPM was normalized by the cell type’s insertions across all bins of the 143 windows, and Pearson correlations across regions were averaged over cell types. For the across-type differential correlation, regions with at least 20 measured insertions were retained and CPM was normalized over the evaluated regions. The across-type differential correlation *r*_diff_ summarizes agreement in cell-type-specific deviations from the across-type mean: values were centered across the *T* cell types, 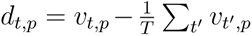, and the Pearson correlation over regions between the predicted values *d̂_t,p_* and the measured values *d_t,p_* was averaged over cell types. The type-difference amplitude is the standard deviation over regions of *d̂_t,p_* divided by that of *d_t,p_*, averaged over cell types, so that 1 corresponds to the measured amplitude. Differential accessibility between each cell type and the others was tested on pseudobulks per embryo and cell type with pyedger, with the identical procedure on measured and on expected counts, and the Pearson correlation between predicted and measured log fold changes was reported.

The within-type correlation measures agreement in variation among nuclei of the same cell type: the profile of each nucleus was normalized to sum to one over regions, the mean of its cell type was subtracted, and *r* is the Pearson correlation between predicted and measured residuals over all nucleus–region entries. This correlation was expressed relative to the reproducibility of the measurement. Each fragment was assigned at random to one of two halves, and the correlation *r_h_* between the residuals of the two halves defines an estimated reliability-based ceiling *r*_max_ = √(2*r_h_*/(1 + *r_h_*)); the within-type correlation was reported as *r/r*_max_.

To evaluate prediction accuracy as RNA input became sparser, the benchmark was repeated with random panels of 100, 250 and 500 genes, with the MERFISH panel, and with the 1,000-gene panel at 50%, 25% and 10% of its depth. Intervals were computed from percentiles of bootstrap resamples of nuclei or regions, and differences between predictors were computed on identical resamples. The values of every measure, predictor and stratum are listed in Table S3.1, those of the sweeps in Tables S3.2 and S3.11, and the settings of cohort, predictors, measures and display in Table S7.3.

### Identify motifs underlying lineage-specific predictions

For cell-type-specific elements, the contribution of each base to the predicted accessibility of the element in its cell type relative to the other cell types was computed as gradient times input, providing a local sensitivity attribution for the model’s cell-type-specific prediction. The elements were the 60 regions most specific to each of eight cell types in measured accessibility (cardiomyocytes, endothelium, erythroid cells, spinal cord, gut, paraxial mesoderm, neural crest and surface ectoderm), 480 elements in total. The differentiated quantity was the sum over the bins of the element of the log ratio of the mean predicted rate over 64 nuclei of the cell type to that over 64 nuclei of the other cell types; as it is a log ratio between cell types, a base that changes the predicted rate by the same factor in both does not contribute. Attribution was kept within ±150 bp of the element center and divided by its standard deviation over the elements of the cell type.

Attribution was summarized over the sites of transcription factor motif families, found by consensus patterns on both strands, summarizing motif-family-associated attribution for each cell-type contrast: the value of a family in a cell type was the attribution summed over all bases of its sites, divided by the number of elements of the cell type, and the mean attribution of a site was computed for 19 families (Table S3.7). The same analysis was applied to all 22 cell types (Table S3.12). For the leading 7-mer of each cell type, 7-mers were counted over all positions of the sequences and ranked by summed attribution (Table S3.8). Consensus patterns and settings are listed in Table S7.3.

### Analysis details of the mouse embryo and heart MERFISH datasets

#### Map predicted regulatory element accessibility onto embryonic anatomy

A MERFISH cell carries the RNA of the panel genes and a position in the embryo, but no chromatin measurement. Predicting accessibility from these RNA profiles maps predicted regulatory-element accessibility onto measured anatomical coordinates. The MERFISH atlas of mouse embryos used here comprised 226,083 cells with three-dimensional coordinates and population labels, imaged on a 500-gene panel in embryos at E7.8, E8.0, E8.2, E8.3, E8.5, E8.75, E9.25, E9.5, E10.5 and E12.5.26 Two whole embryos were mapped cell by cell, at E8.5 (16,989 cells) and at E8.75 (17,885 cells). Populations were compared over the 154,808 cells with a population label in the embryo at E8.75 (17,884 cells) and in dissected hearts at E9.5 (18,769 cells), E10.5 (26,844) and E12.5 (91,311, from two hearts).

The state of each cell was computed by the encoder of the mouse configuration of ACESO from the measured counts of the MERFISH panel, without thinning (see Encoding cellular regulatory states from RNA). Neither the position nor the population label of a cell entered its state, and every cell of the two embryos received one. Three example regions were mapped: the region at the *Myh6* promoter (chr14:54,966,268–54,967,214, mm10), a region in the *Sost* locus (chr11:101,952,541–101,953,506) and an intronic region of *Pax3* (chr1:78,167,427– 78,168,397). The predicted value for each cell was the share of the predicted insertions of the 196,608-bp window that fall in the region, a within-window accessibility fraction (see Predict lineage-specific accessibility from downsampled RNA panels).

For cells included in the opened-embryo view (Table S7.5), the predicted value was compared between the cells of the population in which the region is open in the sequenced embryos and all other cells, using its mean in each group and the AUROC for identifying the cells of the population from the predicted value. The populations were myocardium for the *Myh6* region (atlas labels A-CM, V-CM, OFT-CM and SV-CM; 1,297 cells in view at E8.75), endothelium for the *Sost* region (957 cells) and neural tube, the population annotated as spinal cord in the sequenced embryos, for the *Pax3* region (1,434 cells).

To compare the predicted maps with measured chromatin accessibility, the mean predicted value over all cells of a population of the E8.5 embryo was compared with the measured share in the multiome nuclei of the corresponding cell type: the insertions in the region divided by the insertions in its window, both summed over the benchmark nuclei of the cell type. Nine cell types had corresponding labels in the two datasets (cardiomyocytes, endothelium, spinal cord, neural crest, paraxial mesoderm, pharyngeal mesoderm, surface ectoderm, gut and erythroid cells, with Erythroid1 of the multiome annotation matched to the blood progenitors of the atlas), and the Pearson correlation over the nine was computed for each region (Table S3.13).

Across stages, each cell type of the sequenced embryos that has a population of at least 500 cells under the corresponding label of the atlas was represented by a set of regions. These were nine cell types: cardiomyocytes, endothelium, paraxial mesoderm, pharyngeal mesoderm, neural crest, spinal cord, surface ectoderm, gut and erythroid cells (Erythroid2 of the multiome annotation). Each cell-type set contained its ten most specific regions in measured accessibility, taken from the cell-type-specific regions of the benchmark that lie in the 87 marker-gene windows and overlap a candidate region (90 regions in total). For each cell, the predicted insertions in the candidate regions that overlap a region were expressed as log2(CPM + 1) relative to the predicted insertions of the cell in all 87 windows, and this value was taken for the single most specific region of a cell type or averaged over its ten regions. The values were averaged over the cells of each of the 15 populations of the atlas, and the populations were ranked by this mean. The rank of the corresponding population was reported; when several populations corresponded, as for the four cardiomyocyte populations, the best rank was used.

The composition of a stage is the share of its labeled cells that carry the labels of a lineage, computed for myocardium, endothelium, paraxial mesoderm and neural tube.

### Analysis details of the human caQTL and GTEx eQTL datasets

#### Score allelic effects across matched and unmatched cell states

The predicted effect of a variant in each cell state was computed from the predictions of the human configuration of ACESO, given that cell state, for the sequence carrying the alternate allele and the sequence carrying the reference allele, on chromatin accessibility and on gene expression. To account for context-dependent regulatory effects, predictions were evaluated separately for each cell state; because the allele enters through the sequence and the cell state through the readout, the same two sequences were scored in any number of states.

For the accessibility readout, the prediction window was centered on the variant or, for chromatin accessibility QTLs (caQTLs), on the midpoint of the QTL peak; for the expression readout, it was the window assigned to the target gene. Allele and strand conventions are listed in Table S7.5.

The predicted accessibility *ŷ^a^_c,i_* of allele *a* in nucleus *c* and bin *i*, with negative values set to zero, was summed over the region *R_v_*, ±1,024 bp around the variant *v* or, for caQTLs, the QTL peak, and averaged over the nuclei of the cell state *s*. The predicted effect on accessibility was the log2 ratio of these averages, with a pseudocount *ɛ* = 10*^−^*^4^ added to both alleles (for caQTLs, values were floored at 10^−12^):

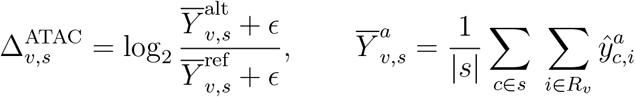

For expression QTLs (eQTLs), the predicted effect was computed using the gene-expression readout. Trunk features of the 524,288-bp window of the target gene *g* were averaged over the 32-bp bins of the central 196,608 bp that overlap exons of the gene, which gave *h_g_*^ref^ and *h_g_*^alt^ for the reference and the alternate sequence. The predicted change in log expression in cell state *s* was computed as the dot product of the gene readout weights *w*_RNA_ (*z_c_*), the output of the cell-state network of the readout for the state *z_c_* of nucleus *c*, and the difference between the alternate- and reference-allele feature vectors, averaged over nuclei in the state:

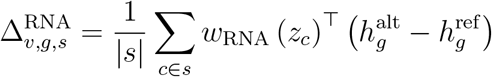

Each cell state was represented by 64 nuclei drawn at random. caQTLs were scored in 13 organ and cell-type groups of HDMA, and eQTLs in 24 fetal groups of HDMA and 23 adult groups of the ENCODE samples. Two controls of 64 nuclei drawn at random regardless of cell type were added to each set (Table S4.1).

Predicted effects were compared with reported QTL effect estimates from caQTLs of three cell populations and from fine-mapped eQTLs of GTEx. Heart caQTLs were 256 primary single-nucleotide caQTLs of cardiovascular progenitor cells from iPSCORE. Neuron and glia caQTLs were the fine-mapped caQTLs of Zeng et al.52 with a posterior inclusion probability (PIP) of at least 0.8 (673 in neurons and 809 in glia). The reference effect for a caQTL was its reported effect size. eQTLs were GTEx v10 fine-mapped single-nucleotide eQTLs of protein-coding genes with PIP ≥ 0.9; the reference effect was the reported eQTL slope. The number of tissues sharing an eQTL is the number of the 50 tissues in which the variant is fine-mapped, and eQTLs fine-mapped in exactly one tissue were classified as tissue-restricted for this analysis. GTEx tissues were matched to organs of the corpus by anatomy: 11 tissues against fetal states and 12 against adult states (Table S4.2).

Variants mapped in one tissue were scored in every cell state of a state set, and the agreement of each cell state was compared with that of the other cell states of the set. For each cell state and each QTL set, agreement was measured by the Pearson correlation between predicted and measured effects across the variants of the set, with the effect on accessibility for caQTLs and the effect on expression for eQTLs. A cell state was highlighted when the 2.5th percentile, over 500 bootstrap resamples of variants, of its correlation minus the mean correlation of the other states (for eQTLs including the two controls) exceeded 0. For neurons, the absolute predicted effect on accessibility was also used to separate the 673 fine-mapped caQTLs from the 1,096 other tested variants with PIP below 0.01, by the AUROC in each cell state (Table S4.14). To test whether motif insertion increased predicted accessibility in the corresponding cell state, motifs were introduced into sequence tiles with low predicted accessibility across the evaluated states. Forty 196,608-bp windows were drawn at random from the genomic fold reserved for testing, and each was divided into 512-bp tiles. The accessibility of a tile in a state was its percentage of the predicted insertions of the window, averaged over the 64 nuclei of the state. Excluding the 32 tiles at each end of a window, the 120 tiles with the lowest maximum over the 22 states (20 cell states and two control states) were selected.

One or three copies of a motif (GATA, ETS, MEF2, SOX, HNF4, TFAP2 or a shuffled motif) were written into each tile by substitution, preserving sequence length. The fold change was the mean accessibility of the 120 edited tiles divided by that of the unedited tiles in the designated cell state for that motif, and the normalized motif gain was its fold change divided by that of random sequence of the same length and copy number in the same state (Tables S4.12 and S7.5).

#### Compare shared and tissue-restricted eQTLs across promoter distances

eQTL variants were stratified by tissue sharing and by distance to the transcription start site (TSS) of the target gene, and the contribution of cell state was measured by comparing predictions made with the matched cell states, with randomly drawn nuclei and with the cell states of other organs. For 7,194 variant–gene pairs fine-mapped in 14 tissues, the cell-type concentration of a variant–gene pair was defined as the coefficient of variation of the absolute predicted effect on expression across the 47 cell states. Variant–gene pairs were binned by tissue sharing (1, 2, 3–5, 6–15, 16–30, 31 or more), and the median per bin was computed with a bootstrap interval (1,000 resamples); the share of variants within 1 kb of the TSS was computed per bin with the same bootstrap.

For the comparison of cell-state conditions, 25,337 tissue–variant pairs (11,097 variants, 19 tissues) were scored for the effect on accessibility, and annotated accessible regions were the 1,032,273 global candidate elements of HDMA. Each pair was predicted under three cell-state conditions: matched, the mean effect over the cell states of the organ of the tissue; random nuclei, the second of the two controls of the same state set; and other organs, the mean over all other states of the same state set, excluding the two controls (Table S4.8).

The Spearman correlation of the predicted effect with the signed slope was computed per condition within distance-to-TSS bins (below 0.5, 0.5–2, 2–10, 10–50, 50–200 and above 200 kb) containing at least 30 pairs, with intervals from 400 bootstrap resamples, and the matched and random-nuclei conditions were compared by a paired bootstrap (400 resamples) over all pairs and over the pairs inside and outside annotated accessible regions. The share of tissue–variant pairs for which the sign of the slope equals the sign of the matched minus the other-organ effect was computed in bins of tissue sharing (1, 2–5, 6–20, more than 20), separately for pairs less than 2 kb and at least 2 kb from the TSS, with a bootstrap over pairs (1,000 resamples).

The selection of the example variants and loci, the scan of their alleles for motifs and the measured accessibility at the example loci (Table S4.9) are detailed in Table S7.5.

#### Analysis details of the human fetal heart MERFISH and multiome datasets

##### Map cardiac variant effects onto fetal heart anatomy

Cell states were assigned to cells in a MERFISH atlas of the human fetal heart, so that variant effects could be predicted at the position of each imaged cell in an anatomy that resolves chambers, valves, conduction system and vessels. The atlas profiled a human heart at 13 postconception weeks by MERFISH,16 with 238 genes, three sections and 228,635 cells, and with the 27 cell populations and 13 spatial communities of the authors; raw counts were taken from the per-section tables. Counts were calibrated gene by gene against fetal heart nuclei of the corpus, with detection-efficiency factors estimated from five anchor cell types (cardiomyocytes, fibroblasts, endothelial and endocardial cells, pericytes and epicardial cells), and each cell received the mean state and RNA axis channels of its 30 nearest fetal heart nuclei (see Encoding cellular regulatory states from RNA). For each population of the atlas, the share of the nearest nuclei annotated as each cell type of the corpus was computed; for the 11 largest populations, the most frequent cell type accounted for 37%–66% of the neighbors. The calibration was repeated with the anchor of cardiomyocytes, of fibroblasts or of endothelial cells left out, and the shares were computed again (Table S4.3).

Heart eQTL and caQTL variants were scored in every cell of the atlas for the effect on accessibility, each cell with its own state (see Score allelic effects across matched and unmatched cell states). The variants were the fine-mapped GTEx heart eQTLs (left ventricle and atrial appendage, PIP *>* 0.9, one entry per variant) whose target gene is on the MERFISH panel (17 variants) and the heart caQTLs within 100 kb of the TSS of a panel gene (4 variants) (Table S4.4). The spatial association between predicted variant-effect magnitude and target-gene RNA was assessed across cells. The predicted effect magnitude for a variant in a cell was the absolute difference between the alternate and the reference prediction, and its Spearman correlation across cells with the log-normalized RNA of the target gene was compared with its correlations with the other 237 panel genes, by the rank of the target gene among the 238 genes and against the 95th percentile of the other genes. The Spearman correlation was also computed across the 27 populations, from the population means of the effect size and of the RNA, and for the eQTL variants the sign of the median log2 ratio over cells was compared with the sign of the eQTL slope.

### Link variant-containing elements to target genes

Associations between variant-containing elements and eQTL target genes were evaluated in the fetal heart nuclei of the training corpus, each of which has ATAC fragments and RNA counts. Elements were the annotated accessible regions within 250 kb of the 21 variants, and genes were those of the RNA matrix of the corpus; an element and a gene formed a pair when the center of the element lay within 250 kb of the TSS (74,591 pairs of 6,115 elements and 484 genes). Accessibility and expression were compared across 500 metacells of the 120,254 fetal heart nuclei, built as in epi.tl.peak_to_gene (Table S7.5).

For every pair, the Pearson correlation between element accessibility and gene expression across the 500 metacells was tested with a nominal two-sided t test with 498 degrees of freedom, *P* values were adjusted with the Benjamini–Hochberg procedure over all pairs, and pairs with FDR *<* 0.05 were called correlated. For comparison, the RNA profiles were permuted among the nuclei before the metacells were formed, and the same procedure was applied. For each variant, the element that contains it, or the nearest element where none contains it, was taken, the genes within 250 kb were ranked by their correlation with this element, and, where an eQTL target-gene annotation was available, its rank was recorded (Table S4.11).

### Identify regulatory regions from cellular responses to variants

To group the cells of the atlas by their predicted responses to variants, all 1,694 fine-mapped heart eQTLs were scored in every cell, and the 748 variants with log2(alternate / reference) *>*0.03 in the median cell or in at least 5% of cells were kept. Effects were standardized per variant across cells and reduced to 20 principal components, and cells were clustered by mini-batch k-means into eight groups (Table S7.5). Neither the position nor the population label of a cell entered the clustering.

The clusters were then named according to their population composition. The 27 cell populations of the atlas were grouped into nine cell classes: compact ventricular, trabecular or proliferating, atrioventricular or conduction, atrial, endocardium or valve, vascular endothelium, fibroblast or epicardial, immune, and mural cells. Clusters were processed in decreasing order of maximal enrichment and assigned to the most enriched cell class not already used; they were numbered R1–R8 in class order. For each region, the share of its cells in each class was computed, together with its enrichment in each of the 13 spatial communities, the share of the cells of the region that lie in the community divided by the share of all cells that lie in it, and its share of the cells of each of the three sections (Table S4.5).

To define variant programs, the standardized effect of each variant was multiplied by the sign of its median effect and averaged per region, yielding the region-level profile of the variant, and the 748 variants were grouped into six programs by *k*-means on these profiles (*k* = 6, 10 initializations) (Table S4.6).

### Analysis details of the GWAS datasets

#### Test for enrichment of trait-associated variants across cardiac regions

Variants associated with cardiac traits in genome-wide association studies (GWAS) were scored in the regulatory regions of the heart atlas, and each trait was tested for region-specific predicted effects relative to the scored variant pool. Associations of the GWAS Catalog (downloaded on 29 October 2026) with *P* ≤ 5 × 10^−8^ were collected for 11 cardiac traits and two traits outside the heart, schizophrenia and inflammatory bowel disease, by the terms of the mapped trait, keeping one entry per variant (the smallest *P*; traits in Table S7.5). The alternate allele was the reported risk allele and the reference allele was the hg38 base; single-nucleotide variants for which the two differ were kept, at most 400 per trait, drawn at random. Variants were scored for the effect on accessibility in 400 cells of each region R1–R8 (3,200 cells), and of 2,862 scored variants, the 675 that passed the effect filter of the regulatory regions (see Identify regulatory regions from cellular responses to variants) entered the test.

The region profile of each variant was computed over the 3,200 cells, so that the predicted effects of the variants of a trait in each region could be compared with those of trait-associated variants in general. For each trait with at least 15 such variants and each region, the statistic was the mean over the trait’s variants minus the mean over the 675 variants, and the null distribution was obtained by drawing the same number of variants from the 675 without replacement 2,000 times. The *z*-score was the statistic divided by the standard deviation of the null, the two-sided *P* value was (number of null draws at least as extreme + 1)/2,001, and *P* values were adjusted by the Benjamini–Hochberg procedure over all trait–region pairs (Table S4.7). Congenital heart disease had 22 catalogued variants, of which 11 could be scored and one passed the predicted-effect filter, so the test covered 10 cardiac traits and the two traits outside the heart.

The same 2,862 variants were scored in the cell states of the corpus, to compare predicted effects across cell types and organs. The states were the 188 groups of one organ and cell type with at least 64 annotated nuclei, in 19 organs, each represented by 64 nuclei, together with two control states, one of nuclei drawn at random and one the mean state of 50,000 nuclei of the corpus. The effect on accessibility was read within ±256 bp of the variant and averaged over both strands. For each trait with at least 15 scored variants and each state, the mean absolute effect of the variants of the trait was compared with that of the variants of all other traits in the same state: the *z*-score was the difference of the two means, divided by the standard deviation over the variants of the other traits and multiplied by the square root of the number of variants of the trait (Table S4.10).

### Analysis details of the infant and adult heart multiome datasets

#### Define endothelial state axes in EFE and control hearts

Paired RNA and chromatin accessibility of left-ventricle nuclei from six infant hearts, three with endocardial fibroelastosis (EFE) and three controls, were used to ask which regulatory elements follow a change in RNA state within one cell type, for example in endothelial cells between a capillary and an arterial program; the cohort was outside the original reference corpus and provides nuclei in which RNA state and chromatin were measured together. The data were GSE311511, 10x Multiome of the left ventricle of three EFE hearts (EFE1–EFE3; 8, 22 and 34 months) and three control hearts (CTRL1–CTRL3; 7 weeks, 6 and 7 months), comprising 54,913 nuclei. The RNA counts of each nucleus were encoded by the encoder of the human configuration of ACESO from all detected genes, and cell-type labels were transferred from the annotated adult nuclei of the corpus by nearest neighbors in state space. Droplets with mixed-lineage accessibility were flagged as putative doublets and excluded: a droplet holding two nuclei of different types carries the RNA of both, which can produce an apparently intermediate RNA state, and lineage-specific accessibility provides a separate signal for flagging such droplets. This retained 32,665 nuclei for downstream analysis.

Endothelial RNA states were identified by clustering the single endothelial nuclei, and each state was turned into a named RNA axis, the difference in expression between its marker genes and capillary marker genes, so that a change in RNA state is a quantity defined in every heart and can be scored in nuclei with the required RNA measurements. The arterial, venous, angiogenic and endocardial axes each contrast the 12 marker genes of the state with the 12 capillary genes (Table S5.1), and the fibroelastic axis contrasts the 12 genes with the largest and the 12 with the smallest fold change between the fibroblasts of two EFE hearts and of two control hearts. The score of an axis in a nucleus was the mean log(1 + CPM) of the positive genes minus that of the negative genes.

### Predict accessibility changes along endothelial and fibroblast state axes

The human configuration of ACESO was first fine-tuned for 600 steps on four of the six infant hearts (CTRL1, CTRL3, EFE1 and EFE2), because the corpus contains fetal and adult hearts and no infant hearts, and fine-tuning on nuclei from the new cohort was used to adapt the sequence representation; CTRL2 and EFE3, together with genomic folds 3 and 4, were kept out. On the frozen sequence representation of the adapted model, a linear head was then fitted that predicts, for every element, how its accessibility varies along a named within-cell-type RNA axis at a fixed DNA sequence. The accessibility *y_e,m_* of element *e* in a group of nuclei *m* is its base accessibility *β_e_* multiplied by an exponential response to the axis score *a_m_* of the group, where the response *S_e_* is linear, with head weights *w*, in the standardized trunk representation *ẽ_e_* of the element:

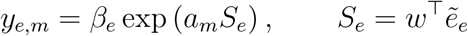

*S_e_* is thus the predicted change in log accessibility of element *e* per unit of the axis. Elements were 64,930 tiles of 512 bp with sufficient insertions in endothelial cells or fibroblasts. The head was fitted on differences between RNA states of the same heart: nuclei of one donor and lineage were grouped into metacells by their RNA, and the insertions of the metacells in an element were modeled as multinomial, conditioning on the element’s total insertions within each donor–lineage group so that the shared multiplicative baseline cancels under the model. With *N_m_* the library size of metacell *m* and *a_m_* its mean axis score, the probability that an insertion in element *e* falls in metacell *m* is:

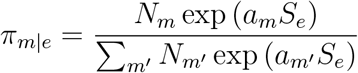

The weights were fitted by maximizing this likelihood with a ridge penalty, one weight vector for each axis, on the elements outside folds 3 and 4. A donor–lineage group with fewer than two metacells provides no within-donor contrast, so the main-head fit used EFE1 and EFE2; a second head was fitted on the other five donors, leaving out EFE2, on the representation before fine-tuning (Tables S5.8 and S5.9). The head predicts the accessibility of an element at a specified position along an axis: relative to a reference position *a*_0_, the predicted accessibility at position *a* is *y_e_*(*a*)*/y_e_*(*a*_0_) = exp ((*a* − *a*_0_) *S_e_*).

### Validate sequence-dependent responses in held-out hearts

The measured chromatin difference along an axis was obtained within each infant donor and each adult heart sample of the corpus by comparing the nuclei in the top 30% of the axis score with those in the bottom 30% at matched RNA depth; between donors, chromatin differs with age, disease and sample preparation, and within-heart comparisons reduce confounding by shared donor-level factors while contrasting RNA states. With *h_i_* and *l_i_* the insertions of the high and the low group in element *i*, the measured difference is *δ_i_* = log_2_ ((*h_i_* + 0.5)/∑_*i*′_ *h_i′_*) − log_2_ ((*l_i_* + 0.5)/∑_*i*′_ *l_i′_*). The infant measurement covers five donors, For the trajectory along the arterial axis, endothelial nuclei were ranked within each donor-by-depth stratum and grouped into ten quantile bins of matched donor composition, and the value plotted for an element set is its share of all insertions in the bin, referenced to the position of the mean control endothelial state. Its uncertainty is the 2.5th to 97.5th percentile of 2,000 resamples of the five infant donors with replacement, the pooled curve being recomputed from the counts of the resampled donors. The prediction drawn at the same ten positions is the per-element response averaged over the nuclei of each bin, each nucleus taken at its own axis score.and the adult samples numbered 27 for the endothelial axes and 40 for the fibroblast axis.

Predicted responses were compared with the measured differences by their correlation over elements, separately for elements on the folds used for fitting and on the other folds (Table S5.2). Measurement noise can attenuate correlations between a single-heart log ratio and predictions; measurements were split into two halves by alternating adult samples in accession order or nuclei within a donor, and the correlation of the prediction with a half was set against the correlation between the two halves and against the estimated reliability-based ceiling *r*_max_ (see Predict lineage-specific accessibility from downsampled RNA panels) (Table S5.10). In the explicitly described held-out comparisons, the evaluated donor was excluded from head fitting: CTRL2 and EFE3 used the main head, and EFE2 used the second head. The pooled infant measurement included EFE2, which contributed to the main-head fit.

To turn predicted responses into hypotheses about regulation, sequence features associated with the predicted response were examined by attribution, the gradient of *S_e_* with respect to the input sequence multiplied by the input, for the 500 elements with the largest predicted increases and the 500 with the largest predicted decreases along each endothelial axis. Recurrent 7-mers in the stretches of highest attribution were summarized as motifs and assigned to transcription factor families (Table S5.13), and the motifs were set against the RNA change, along the same axis, of the corresponding candidate factors and of the genes nearest to the responding elements. The settings of all steps are listed in Table S7.4.

### Relate baseline and state-response attributions to the Dynamo Jacobian

Two attributions were computed for the example elements (Figure 5L). With *X_p,b_* the entry of the one-hot encoded sequence *X* for base *b* at position *p*, the baseline attribution is the gradient of the log accessibility that ACESO predicts for element *e* at the mean endothelial state *z̄*, multiplied by the input:

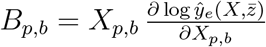

It reports which bases support or oppose the accessibility of the element in endothelial cells as a whole. The response attribution is the gradient of the state response *S_e_*, multiplied by the input and by the distance Δ*a* between the mean axis positions of the arterial and the capillary groups. Because the state-response head gives the log accessibility at axis position *a* as log *y_e_* = log *β_e_* + *aS_e_* (see Predict accessibility changes along endothelial and fibroblast state axes), *S_e_* is the derivative of log accessibility with respect to the axis position, and the response attribution is a mixed second-order derivative with respect to sequence and cell state:

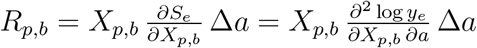

It reports which bases make the element open or close as cells move from the capillary toward the arterial state: a positive value marks a base that favors opening along the axis, and a negative value a base that favors closing. A motif can therefore support the baseline accessibility of an element without contributing to its response, or contribute to the two with opposite signs, as at the ETS and E-box sites of the second *PCSK6* element.

These attributions are the sequence-space counterparts of the Jacobian analysis that Dynamo applies to RNA velocity vector fields.30 Dynamo learns a continuous vector field *v* = *f* (*x*) that maps the expression state of a cell to its RNA velocity, and the entries of its Jacobian give the change in the velocity of gene *i* caused by a small change in the expression of gene *j* at that state:

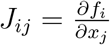

In silico perturbation in Dynamo propagates a change in the expression of one or more genes through this Jacobian to predict the resulting change in velocity. In ACESO, the differentiated function maps a DNA sequence and a cell state to accessibility, and the gradient in the baseline attribution gives the change in the accessibility of an element caused by a change of one base. The predicted effect of a variant (see Score allelic effects across matched and unmatched cell states) is the finite-difference form of the same derivative, obtained by scoring the alternate and the reference sequence. Both derivatives depend on the cell state at which they are evaluated, so that the same perturbation, of a gene in Dynamo or of a base in ACESO, can have different predicted consequences in different cells. The two analyses differ in what is perturbed and what is read out: Dynamo perturbs the expression of a gene and reads out the rate of change of expression, whereas ACESO perturbs the DNA sequence and reads out the level of accessibility. The response attribution adds a second order to this comparison, measuring how the sequence modulates the sensitivity of accessibility to a change in cell state. All of these quantities are local sensitivities of fitted models and are interpreted as model-derived attributions, not as measured causal effects.

### Analysis details of the human fetal heart and mouse embryo cross-species datasets

#### Transfer regulatory predictions between human and mouse cardiac lineages

The human corpus begins at post-conception week 10 and does not directly sample the earliest stages of heart formation, whereas the mouse multiome reference spans E7.5–E8.75. We therefore kept the sequence representation of the human configuration of ACESO frozen and fitted on measured mouse chromatin a linear head that predicts, from DNA sequence, the accessibility of each of 29 mouse embryo populations relative to the other nuclei of the same sample, allowing population-specific predictions for input DNA sequences. The measurement was the mouse multiome GSE205117 (nine samples, E7.5–E8.75) with the cell-type labels of the authors, in which Tn5 insertions (both fragment ends) were counted in 512-bp tiles that hold a peak center, in genomic windows with at least 10 peaks (148,182 tiles). Tiles of chromosomes 1–3 and 8–19 (107,132 tiles) were embedded as the elements of the state-response head (see Predict accessibility changes along endothelial and fibroblast state axes), from a single forward-strand pass of each 196,608-bp window of the mouse sequence, which gave *ẽ_t_*. Within sample *s*, the log-odds *x_t,s,c_* that an insertion in tile *t* belongs to population *c* rather than to the other nuclei of the sample is the sum of a sample offset *b_s,c_* and the head output *ẽ^⊤^w_c_*, the sequence-dependent part, where *k_t,s,c_* and *n_t,s_* are the insertions of the population and of all nuclei of the sample in tile *t* and the offset is taken over the tiles of the sample:

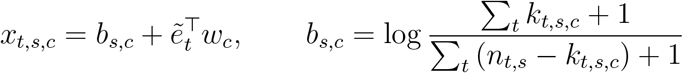

The weight vector *w_c_* was fitted by minimizing the binomial negative log-likelihood, normalized by the total number of insertions, plus a ridge penalty whose strength *λ* was chosen per population from 0.1, 1, 10 and 100 by the loss on the tiles of chromosome 1:

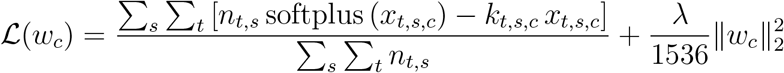

Optimization followed the procedure used for the state-response head. The 29 of 37 populations with sufficient insertions were fitted on the tiles outside chromosomes 8 and 9, and the tiles of these two chromosomes were kept for evaluation, on which the prediction was compared with the measurement, log2((*k* + 0.5)/(*n* − *k* + 0.5)), computed in two halves of the samples (Table S7.6).

To assess cross-species transfer of sequence features associated with corresponding cell populations, the mouse-fitted head was evaluated on human DNA against measured human fetal chromatin, and a human-fitted head on mouse DNA against measured mouse embryonic chromatin. HDMA fetal nuclei of 26 samples (heart 8, muscle 8, brain 7, skin 3) were pooled into five populations: heart cardiomyocytes, heart endothelial cells, brain radial glia and neurons, skin keratinocytes, and muscle myogenic progenitors. The measured contrast of myocardium against endothelium was the log2 ratio of the insertion shares of the two populations in each tile, computed in two halves: alternate samples within an organ in human, and replicate 1 against the other samples in mouse. The mouse head was evaluated, as cardiomyocytes minus endothelium, on the 26,880 best-covered human tiles, and on the 9,961 of these tiles in folds 3 and 4 a human head was evaluated, fitted in the same way on the five human populations.

On mouse DNA, a nine-population mouse head fitted in the same way and the human head were evaluated on 2,542 tiles of chromosomes 8 and 9. To relate populations across species, four further human populations were counted in the same tiles: liver erythroblasts, neural-crest-derived cells of skin and eye, heart fibroblasts, and liver hepatocytes. For the nine human populations, the measured specificity, the log2 insertion share minus the mean log2 insertion share of the other populations, was correlated across the 26,880 tiles with each mouse head output on the same human sequences, and mouse populations with the same human counterpart were averaged (Table S6.9).

### Map human regulatory elements onto the developing mouse embryo

To place the populations of the head in the embryo, each cell of the MERFISH atlas of mouse embryos (see Map predicted regulatory element accessibility onto embryonic anatomy) was described by the composition of its 30 nearest mouse multiome nuclei over the 29 populations. The MERFISH counts were calibrated gene by gene and matched to the nuclei of GSE205117 as described in Encoding cellular regulatory states from RNA. The calibration factors were computed from four anchor populations, cardiomyocytes, endothelium, neural tube and surface ectoderm among MERFISH cells from E7.8 to E8.75, matched to the cardiomyocyte, endothelium, forebrain/midbrain/hindbrain and surface ectoderm populations of the reference, and applied to the cells of all stages; genes with a reference standard deviation above 0.02 entered the search for neighbors. For this population-head analysis, the representation of cell *j* was defined by the share *π_j,c_* of its 30 neighbors in each population *c*, and the predicted value of a sequence in the cell was the sum over the 29 populations of this share times the head output, 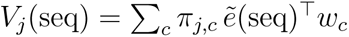

These population-composition representations were derived from mouse embryo nuclei, included one cardiomyocyte population, and contained no explicit developmental-stage term. Embryos were rendered in three dimensions with Spateo and PyVista, with one camera for all stages.

### Analysis details of the ClinVar cardiac variants and orthologous sequences

To investigate predicted chromatin effects of clinically reported cardiac variants across embryonic cell states, we collected ClinVar single-nucleotide variants annotated with cardiac phenotypes. From the ClinVar variant summary (downloaded 11 November 2026; GRCh38), we took single-nucleotide variants with a cardiac phenotype term and an aggregate classification of pathogenic, likely pathogenic, pathogenic/likely pathogenic, or conflicting classifications of pathogenicity, which yielded 29,317 variants on chromosomes 1–22 and X in 433 genes. All 29,317 variants were first scored with the human configuration of ACESO for the effect on accessibility within ±1,024 bp of the variant in 92 combinations of cell type and stage of the MERFISH atlas (64 cells each). The analyzed set combined the 2,556 variants with a maximum |log2(alternate/reference)| *>* 0.05 over the 92 states and 357 variants in untranslated, intronic and other non-coding positions; 26 variants were in both subsets, and the union held 2,887 variants (1,538 coding, 1,098 intronic, 203 in untranslated or near-gene regions, 46 identified by genomic coordinates alone, and 2 other). Coding and non-coding variants alike were scored for predicted changes in chromatin accessibility. The classification of every variant is given in Table S6.1.

Phenotype groups were assigned by terms in the ClinVar phenotype, and a variant could belong to more than one group: cardiomyopathy (1,471 of the 2,887 variants), arrhythmia (479), valve disease or RASopathy (90), conotruncal defects (27), septal defects (24) and aortopathy (16). Phenotype comparisons used the 2,556 variants passing the predicted-effect filter in the initial scoring, in which the groups held 1,240, 413, 87, 27, 20 and 12 variants, and the four congenital groups contained 146 assignments of 140 distinct variants. For this comparison, absolute effects were evaluated in 53 states of 18 cell types from E7.8 to E8.75 and divided first by each state’s median effect across the 2,556 variants and then by each variant’s mean across the 53 states. States were averaged within cell types, and the myocardial score was the equal-weight mean over the three cardiomyocyte cell types (Table S7.6). The mean myocardial score of the 1,240 cardiomyopathy variants (83 genes) was compared with that of the other 1,316 variants using 1,000 permutations of genes (Table S6.3). Separately, the population readout was applied to all 2,887 variants; the 29-population analysis and the comparisons between species used human effects from one scoring run.

### Map predicted cardiac variant effects across embryonic cell states

The predicted effect of a human variant in a mouse embryo population was computed as the change in head output between the alternate and the reference allele on the human sequence. A 196,608-bp window around the variant on hg38 was encoded with the reference and with the alternate allele, forward and reverse-complement passes were averaged, and the trunk features were averaged over the 512 bp around the variant, which gave *e_v_*^ref^ and *e_v_*^alt^. For population *c*, the effect Δ*_v,c_* is the difference of the two representations divided by the standard deviation *s* used to standardize the representation for the head, projected on *w_c_* and divided by ln 2, giving the predicted log2 alternate-to-reference odds ratio for population-specific accessibility relative to the other nuclei of the same sample; the cell-level predicted effect Δ*_v,j_* in atlas cell *j* was obtained from the population effects with the population shares *π_j,c_* of the cell:

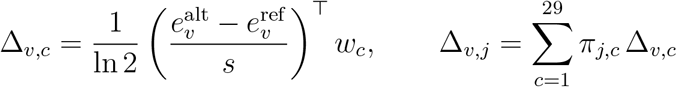

For each variant, the population with the largest absolute effect was recorded, and variants with an absolute effect of at least 0.3 in that population were retained as variants exceeding the predicted-effect threshold (689 variants). For the two example variants, *JAG1* c.3290G*>*A in endothelium and *DSP* c.2227C*>*T in cardiomyocytes, attribution was computed as gradient times input around the variant for each allele (Table S7.6).

*Compare allelic effects in orthologous sequence contexts*

Cross-species modeling tested whether the same base substitution produced similar predicted effects in orthologous human and mouse sequence contexts. We therefore determined the orthologous mouse position and base of each of the 2,887 variants and scored the same substitution with the same model and head on the mouse sequence, so that differences in predicted effects reflect sequence context under a fixed model and head. Positions were mapped through the UCSC hg38-to-mm10 chain, taking the highest-scoring chain block covering the base; mouse sequence was read in human orientation, and sequence identity was computed within ±10 and ±50 bp. Of the 2,887 variants, 2,414 had the human reference base in mouse, 162 the alternate allele, 187 a third base, and 124 no orthologous position. The substitution was written into mm10, with alleles complemented for minus-strand alignments, and scored as on human DNA. Human and mouse effects were compared for all 2,414 variants that carry the human reference base in mouse.

For the 606 of these 2,414 variants with an absolute effect of at least 0.3 on human DNA, the prediction category was defined by the ratio of the mouse to the human effect in the population *c^∗^* with the largest absolute human effect, *ρ_v_* = Δ^mouse^*/*Δ^human^. The four prediction categories were 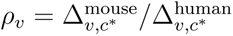 reproduced (*ρ_v_* ≥ 0.5), weaker (0.1 *< ρ_v_ <* 0.5), lost (−0.1 *< ρ_v_* ≤ 0.1) and reversed (*ρ_v_* ≤ −0.1). Results per gene covered the 22 genes with at least six such variants (Table S6.6).

To follow the same substitutions across vertebrates, the mapping and scoring used for the mouse were applied to the genomes of chimpanzee, macaque, rat, pig, dog, chicken and zebrafish. Assemblies and chain files were taken from the UCSC Genome Browser (Table S7.6), and all nine genomes were scored in one run. Predicted effects were classified in each species using the same criteria as for mouse, and the 689 variants with an effect on human DNA were scored with the same model and the same mouse-fitted head in each species that carries the human reference base: chimpanzee 687, macaque 668, pig 620, dog 613, rat 610, mouse 606, chicken 495 and zebrafish 357 (Tables S6.5 and S6.7). Reference chromatin data were available for human and mouse; the cross-species variant effects reported here were sequence-based predictions, including those for the other seven species.

### Quantification and statistical analysis

#### Correlations and bootstrap intervals

Agreement between predicted and measured quantities is reported as a correlation over the biological unit at which the question is asked: regulatory elements for accessibility, variants for allelic effects, and nuclei for single-cell accuracy. For every analysis, the coefficient, the unit over which it is computed and the number of units are stated, and n in a figure legend is the number of these units. Pearson correlations were used for log-transformed accessibility and for effect sizes on a log scale, and Spearman correlations where the measured quantity is compared by rank. Values over nuclei are summarized by the median and values over cell types by the mean, and error bars are 95% bootstrap intervals unless the legend states the standard deviation or the standard error.

Confidence intervals are percentile bootstrap intervals over the unit of the statistic: for a statistic *θ* computed on *n* units, *B* resamples of *n* units were drawn with replacement, and the 95% interval is [*Q*_0.025_ ({*θ^∗^_b_*}) *, Q*_0.975_ ({*θ^∗^_b_*})], with *θ^∗^_b_* the value of the statistic on resample *b* and *Q_p_* the *p*-quantile. The difference between two predictors was computed on each resample from the same resampled units, and its percentile interval is reported. Where a measured contrast comes from a limited number of nuclei, the correlation of a prediction with the measurement is reported next to the reproducibility of the measurement, the correlation between two halves of the data, and to the ceiling *r*_max_ derived from it (see Predict lineage-specific accessibility from downsampled RNA panels). The resampled units and the number of resamples of every analysis are listed in Table S7.7.

#### Permutation tests and multiple testing

Variants with a predicted effect on chromatin are not a random sample of the genome: they lie in regulatory sequence, are more often active in some cell populations than in others, and many of them belong to a few genes. Whether the variants of a trait, a disease group or a gene act preferentially in a cell population was therefore tested against sets of equally many variants drawn from the scored variants themselves, so that the null distribution carries their regulatory context. For a statistic *T* and *K* random sets with values *T^◦^_k_*, the z-score is *T* divided by the standard deviation of the *T^◦^_k_*, and the two-sided P value is (1 + |{*k* : |*T^◦^_k_*| ≥ |*T* |}|) */*(*K* + 1). For trait-associated variants in the regions of the heart, 2,000 sets were drawn from the 675 variants with an effect (see Test for enrichment of trait-associated variants across cardiac regions). For each of the 56 genes with at least eight scored ClinVar variants, the largest absolute mean effect of its variants over eight cell populations was compared with that of 2,000 sets of equally many variants (Table S6.4). For the ClinVar phenotype groups, the variants of one gene share their sequence context and their phenotype, so group membership was permuted at the level of genes (1,000 permutations; Table S6.3).

P values were adjusted by the Benjamini–Hochberg procedure105 within each analysis, over the 96 pairs of trait and region and over the 56 genes; the 18 comparisons of disease group and heart structure are reported unadjusted. Statistics were computed with NumPy and SciPy, differential accessibility with pyedger and heritability with LDSC (key resources table).

#### Partitioned heritability

A lead variant of a genome-wide association study is rarely the causal variant, so the cell states in which a trait acts cannot be read from the predicted effect of single lead variants. Stratified LD score regression65 was therefore used to test whether the heritability of cardiac and brain traits is concentrated in sequence that the mouse configuration of ACESO predicts to be accessible in cardiac or in neural cell states. Accessibility was predicted genome-wide on hg38 for the cell states of the mouse embryo and averaged over the cardiac and over the neural states, and a variant belongs to an annotation if its 32-bp bin is among the top 1% of bins genome-wide for that group; two further annotations were built from cells drawn at random and from the union of the two. The four annotations were fitted together with the baseline model for four cardiac traits, four stroke traits and two brain traits, and the statistic per trait and annotation is the z-score of the regression coefficient *τ* , the heritability carried by the annotation beyond the baseline annotations.

An annotation that marks regulatory sequence in general carries heritability of any trait, so the test is whether each annotation carries more heritability in its own trait group. The coefficients of each trait were divided by its heritability and combined within the cardiac and the brain trait group by inverse-variance weighting. With *τ_C_* and *τ_N_* the combined coefficients of the cardiac and the neural annotation in a trait group, the interaction *I* and its z-score *z_I_* are:

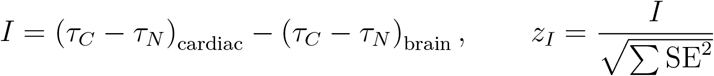

The sum runs over the squared standard errors (SE) of the combined coefficients that enter *I*, and the P value of *z_I_* is two-sided from the normal distribution. Annotations, traits and regression settings are listed in Table S7.7.

## Notes

https://github.com/aristoteleo/epione

### Competing Interest Statement

The authors have declared no competing interest.

