## Supplemental Figures for "Decoding context-dependent regulatory landscapes across cells, tissues and species"

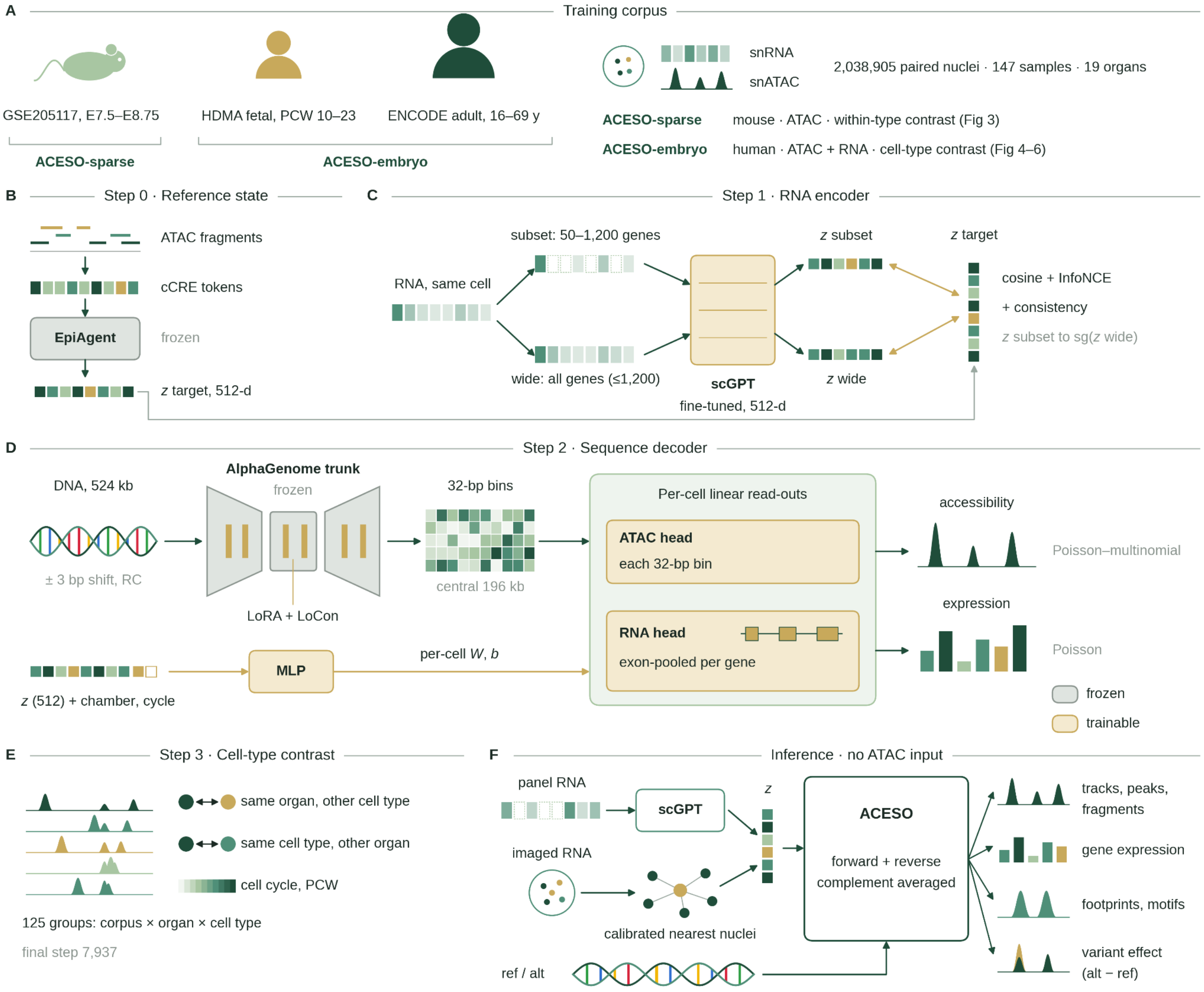


#### Figure S1. Architecture, training, and inference workflow of ACESO, related to Figure 1

(A) Schematic of the training corpora. ACESO-sparse was trained on mouse embryo nuclei (GSE205117; embryonic days 7.5 to 8.75), and ACESO-human on human fetal (HDMA; post-conception weeks 10 to 23) and adult (ENCODE; 16 to 69 years) nuclei (2,038,905 nuclei from 147 samples of 19 organs). RNA and chromatin accessibility were measured in the same nucleus.

(B) Schematic of the reference chromatin state (step 0). The ATAC fragments of each nucleus are converted to candidate cis-regulatory element (cCRE) tokens and encoded by EpiAgent into a 512-dimensional reference state (z target).

(C) Schematic of the RNA encoder (step 1). The RNA of the same nucleus is presented as a random subset of 50 to 1,200 genes and as a wide view of up to 1,200 genes. scGPT is fine-tuned to place both views at the reference state with cosine and InfoNCE terms, and a consistency term draws the state of the subset view toward that of the wide view (sg, stop gradient).

(D) Schematic of the sequence decoder (step 2). A 524-kb DNA sequence, shifted by up to 3 bp and reverse-complemented at random, is encoded by the AlphaGenome trunk with LoRA and LoCon adapters into features at 32-bp bins over the central 196 kb. A multilayer perceptron (MLP) maps the cell state z, together with chamber and cell-cycle scores, to the weights (W) and bias (b) of two linear readouts for each cell: an ATAC head that predicts accessibility in each 32-bp bin (Poisson-multinomial loss) and an RNA head that predicts the expression of each gene from features pooled over its exons (Poisson loss). Gray, frozen components; tan, trainable components.

(E) Schematic of the cell-type contrast (step 3). The decoder is fine-tuned on the pooled accessibility profiles of 125 groups of nuclei (corpus by organ by cell type) to reproduce the difference between two groups: two cell types of the same organ, the same cell type in two organs, or nuclei of one cell type that differ in cell cycle or post-conception week (PCW).

(F) Schematic of inference without ATAC input. The cell state is obtained from panel RNA through the scGPT encoder, or from imaged RNA through calibration and the nearest reference nuclei. With this state and a reference or alternative DNA sequence, ACESO predicts accessibility tracks, peaks, and fragments, gene expression, footprints and motifs, and variant effects (alternative minus reference allele), averaged over the forward and reverse-complement strands.

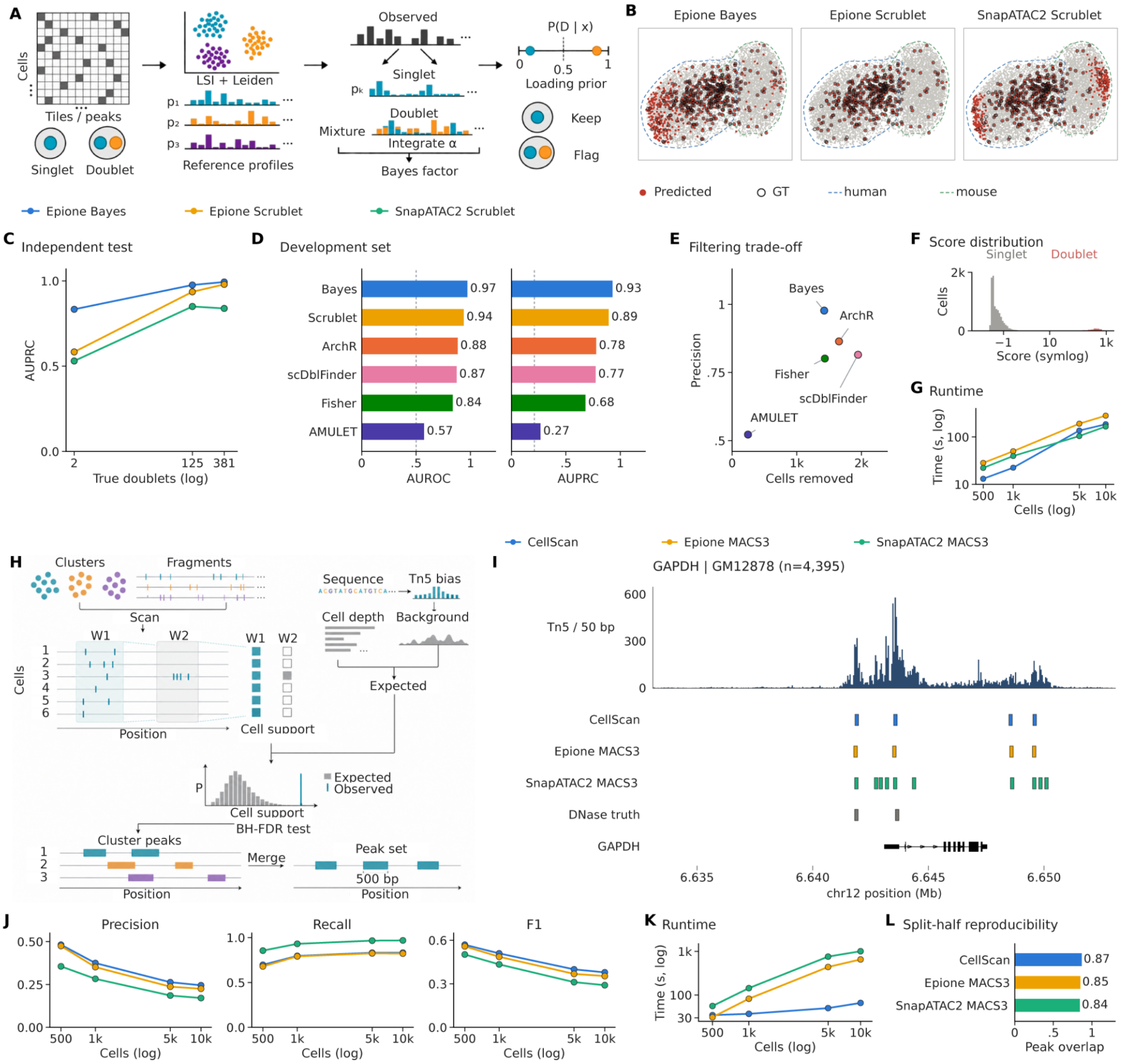



#### Figure S2. Bayesian doublet detection and cell-support-based peak calling in Epione, related to Figure 2

(A) Schematic of Epione’s Bayesian doublet-detection workflow. Cell-by-tile or cell-by-peak profiles are grouped using latent semantic indexing (LSI) and Leiden clustering to construct reference accessibility profiles. Observed profiles are evaluated under singlet and doublet-mixture models, integrating over the mixture proportion, $\alpha$. Bayes factors are combined with a loading-based prior to estimate posterior doublet probabilities.

(B) Embedding plots of the doublets predicted by Epione Bayes, Epione Scrublet, and SnapATAC2 Scrublet in a human–mouse mixture. Red points: predicted doublets; open black circles: ground-truth doublets; dashed outlines: human and mouse populations.

(C) Line plot of the area under the precision–recall curve (AUPRC) for the three methods on independent test datasets. The x-axis is the number of ground-truth doublets. Blue line: Epione Bayes; orange line: Epione Scrublet; green line: SnapATAC2 Scrublet.

(D) Bar plots of the development-set performance of Epione Bayes, Scrublet, ArchR, scDblFinder, Fisher, and AMULET, measured by area under the receiver operating characteristic curve (AUROC) and AUPRC. Values are indicated beside the bars.

(E) Scatter plot of the filtering trade-off at the evaluated operating point for each method. The x-axis is the number of cells removed, and the y-axis is the doublet-detection precision. Each dot represents a method.

(F) Histogram of the doublet scores for ground-truth singlets and doublets. The x-axis is the doublet score on a symmetric logarithmic scale. Gray bars: singlets; red bars: doublets.

(G) Line plot of the runtime of Epione Bayes, Epione Scrublet, and SnapATAC2 Scrublet. The x-axis is the number of cells in each dataset (500–10,000). Lines are colored as in (C).

(H) Schematic of CellScan peak calling. Genomic windows are scanned within cell clusters to quantify cell support. Sequence-dependent Tn5 bias, cell depth, and background accessibility inform expected support, against which observed support is tested with Benjamini–Hochberg false discovery rate correction. Cluster-level calls are merged into a peak set represented by 500-bp intervals.

(I) Genome tracks of a representative accessibility profile and peak calls at the GAPDH locus in GM12878 cells (n = 4,395). The upper track shows Tn5 insertion counts in 50-bp bins; lower tracks show peaks called by CellScan, Epione MACS3, and SnapATAC2 MACS3, together with DNase reference peaks and the gene annotation.

(J) Line plots of the precision, recall, and F1 scores of the three peak-calling workflows relative to the reference peak set. The x-axis is the number of cells in each dataset (500–10,000). Blue line: CellScan; orange line: Epione MACS3; green line: SnapATAC2 MACS3.

(K) Line plot of the runtime of the three peak-calling workflows. The x-axis is the number of cells in each dataset, and lines are colored as in (J).

(L) Bar plot of the split-half reproducibility, quantified by peak overlap between calls from two halves of the data. Values are indicated beside the bars.

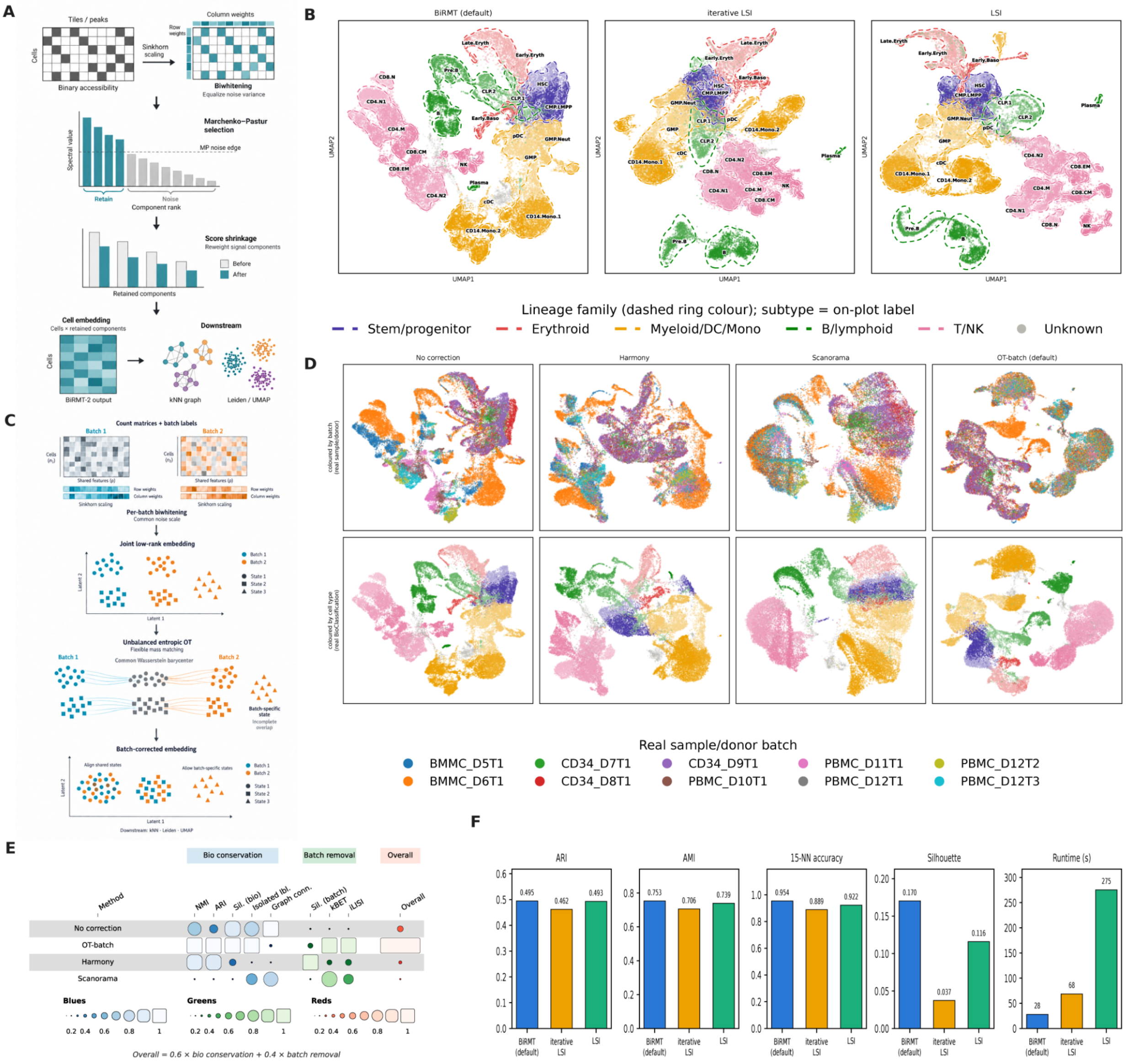


#### Figure S3. Biwhitened random matrix dimensionality reduction (BiRMT) and optimal-transport-based batch correction (OT-batch) in Epione

(A) Schematic of the BiRMT dimensionality-reduction workflow. Binary accessibility matrices are row- and column-scaled by Sinkhorn biwhitening to equalize noise variance across cells and features. Component ranks are selected by comparison to the Marchenko–Pastur noise edge, and retained components are reweighted by score shrinkage before downstream k-nearest-neighbor graph construction, Leiden clustering, and UMAP embedding.

(B) UMAP visualizations of healthy human hematopoiesis scATAC-seq data[1] (GSE139369; n = 35,038 cells) embedded with BiRMT (default), iterative LSI, and LSI. Dashed outlines denote lineage families; subtypes are labeled directly on each plot.

(C) Schematic of the OT-batch workflow. Count matrices from each batch are independently biwhitened to a common noise scale and jointly embedded in a shared low-rank latent space. Batches are aligned by unbalanced entropic optimal transport (OT), which permits batch-specific states to remain unmatched, yielding a batch-corrected embedding.

(D) UMAP visualizations of the dataset in (B) after no correction, Harmony, Scanorama, or OT-batch (default), colored by sample/donor (top) or cell type (bottom, using the same lineage-family color scheme as in B).

(E) Dot plot of the integration benchmark of no correction, OT-batch, Harmony, and Scanorama, summarizing bio-conservation metrics (normalized mutual information [NMI], adjusted Rand index [ARI], silhouette width for cell identity [Sil (bio)], isolated label score, graph connectivity) and batch-removal metrics (silhouette width for batch [Sil (batch)], k-nearest-neighbor batch effect [kBET], integration local inverse Simpson's index [iLISI]). Dot size indicates the scaled metric value (0–1). An overall score, computed as $0.6 \times$ bio conservation $+ 0.4 \times$ batch removal, is shown at right.

(F) Bar plots of the ARI, adjusted mutual information (AMI), 15-nearest-neighbor (15-NN) label-transfer accuracy, silhouette width, and runtime of BiRMT (default), iterative LSI, and LSI embeddings of the dataset in (B). Values are indicated beside the bars.

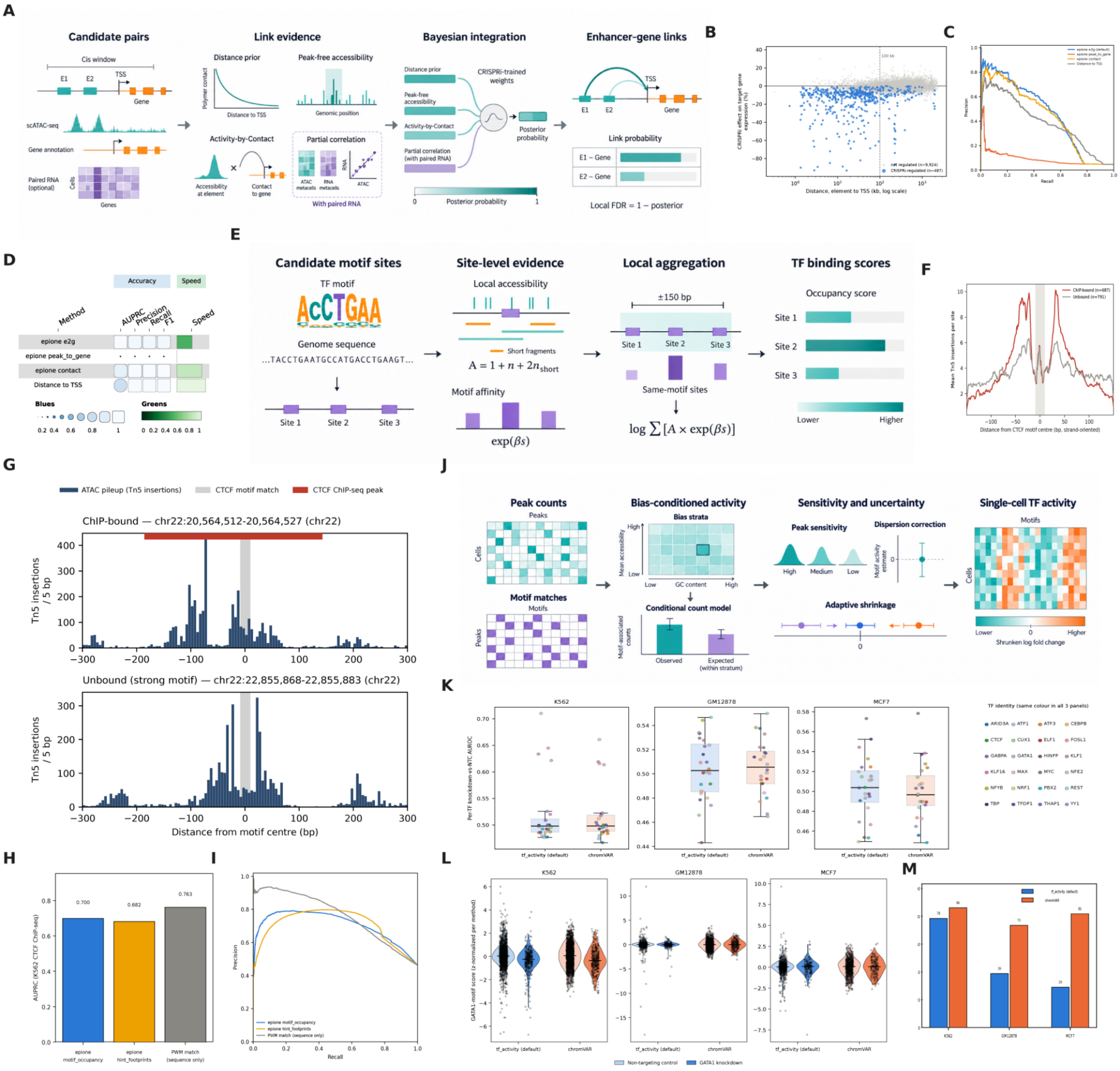


#### Figure S4. Enhancer-gene linking, TF occupancy scoring, and single-cell TF activity estimation in Epione

(A) Schematic of the e2g enhancer-gene linking workflow. Candidate element-gene pairs are described by distance to the TSS, element and promoter accessibility, activity-by-contact, and, with paired RNA, covariation of accessibility and expression across metacells. These features are combined by a logistic model, with coefficients fitted on CRISPRi-tested element-gene pairs, to predict the probability of each link.

(B) Scatter plot of the measured CRISPRi effect on target gene expression for regulated and non-regulated element-gene pairs in K562 cells. The x-axis is the distance to the transcription start site (TSS).

(C) Precision-recall curves for e2g (default), peak-to-gene correlation, contact links, and distance to the TSS, evaluated against the CRISPRi pairs in (B).

(D) Dot plot of the AUPRC, precision, recall, F1, and speed of the four methods in (C). Circle size indicates the value of each accuracy metric, and shading indicates relative speed.

(E) Schematic of TF occupancy scoring. Tn5 insertions within 50 bp of each motif site, with fragments of 120 bp or shorter counted three times ($A = 1 + n + 2n_{\mathrm{short}}$), are combined with the motif log-odds score s into a weight $A \cdot \exp(\beta s)$, which is summed over sites of the same motif within $\pm 150$ bp; the logarithm of this sum gives the occupancy score of each site.

(F) Line plot of the aggregate Tn5 insertion footprint profiles around CTCF motif centers ($\pm 100$ bp, strand-oriented) for ChIP-bound (n = 687) and unbound (n = 791) sites.

(G) Genome tracks of representative Tn5 insertions at a ChIP-bound CTCF site and an unbound control site.

(H) Bar plot of the area under the precision-recall curve (AUPRC) for motif occupancy (Epione), HINT footprint scores, and PWM sequence match alone, benchmarked against K562 CTCF ChIP-seq peaks.

(I) Precision-recall curves for the three methods in (H).

(J) Schematic of single-cell TF activity estimation in Epione. Peak-level accessibility counts and motif matches are combined in a bias-conditioned model that propagates measurement uncertainty to yield a single-cell TF activity score with an associated uncertainty estimate.

(K) Box plots of the area under the receiver operating characteristic curve (AUROC) for distinguishing TF-knockdown from non-targeting control (NTC) cells using Epione TF activity and chromVAR, across K562, GM12878, and MCF7 CRISPR knockdown screens. Each dot represents a TF.

(L) Violin plots of the GATA1 motif activity scores in NTC and GATA1-knockdown cells across the three cell lines in (K). Light violins: NTC cells; dark violins: GATA1-knockdown cells.

(M) Bar plot of the runtime of Epione TF activity and chromVAR across the three cell lines. Blue bars: Epione TF activity; orange bars: chromVAR.

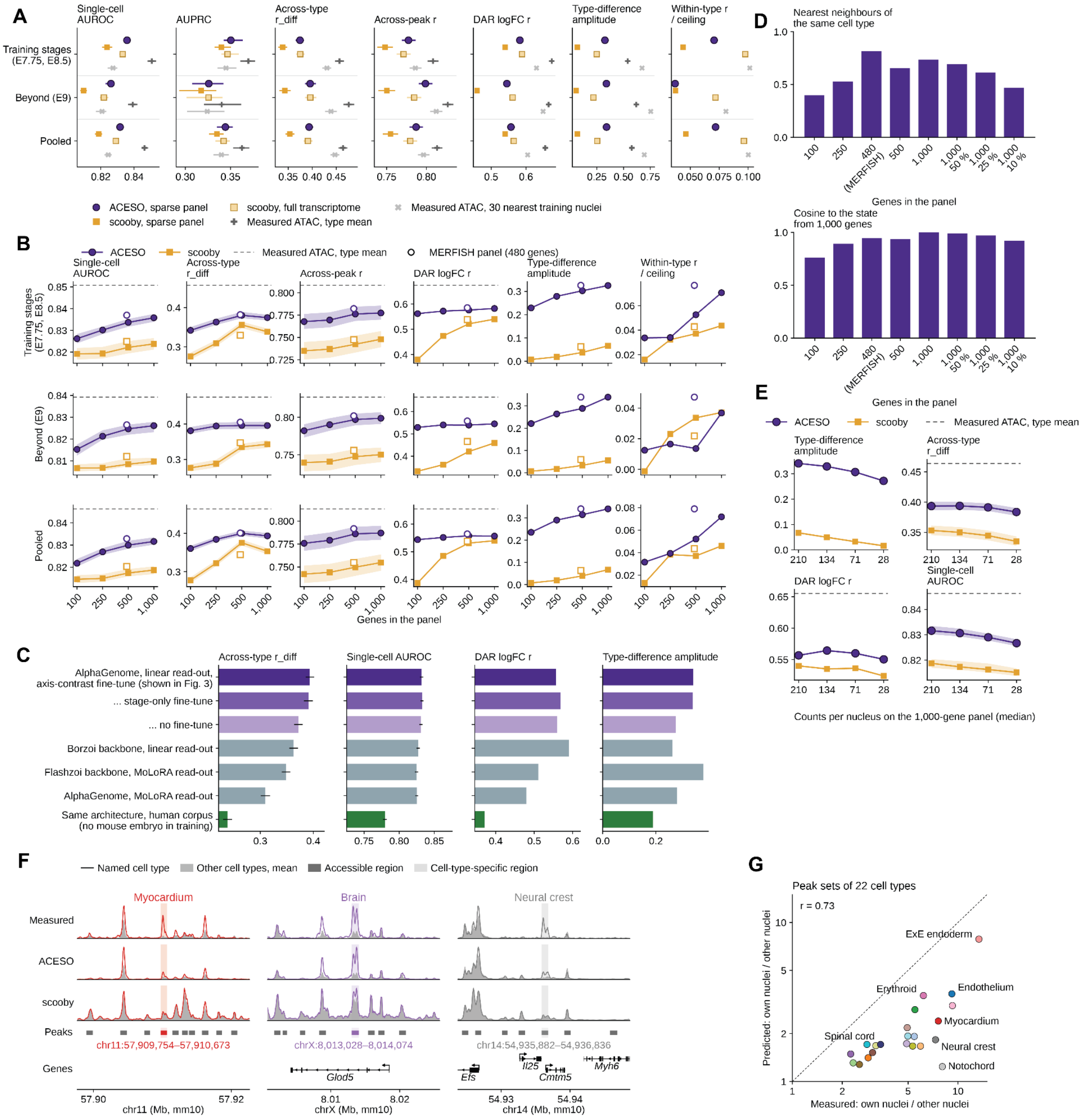


#### Figure S5. Benchmarking of ACESO across metrics, input panels, sequencing depths, and model variants, related to Figure 3

(A) Dot plots benchmarking ACESO and scooby on the same 1,000-gene panel input in GSE280587 across seven metrics, stratified into stages inside the training range (E7.75, E8.5), a later stage (E9), and all nuclei pooled. scooby, full transcriptome refers to the scooby decoder conditioned on the scVI embedding of the full transcriptome of each nucleus. Type mean and 30 nearest training nuclei refer to references that read measured accessibility of training nuclei, as in Figure 3C. Error bars denote 95% bootstrap confidence intervals.

(B) Line plots of the prediction performance for six metrics in the three strata in (A). The x-axis is the number of randomly selected genes in the input panel (100, 250, 500, and 1,000 genes). Purple line: ACESO; orange line: scooby. Open symbols indicate the 480-gene MERFISH panel. The dashed line indicates the mean of measured accessibility for each cell type. The shaded region represents a 95% bootstrap confidence interval.

(C) Bar plots of the prediction performance of model variants on the same 1,000-gene panel input, all nuclei pooled. Variants differ in the sequence model (AlphaGenome, Borzoi, or Flashzoi), in the readout (a linear readout or a mixture of low-rank adapters, MoLoRA), and in the cell-state contrast fine-tuning (developmental stage and RNA axes, developmental stage only, or none). The bottom variant is the ACESO configuration trained on human fetal and adult tissues without mouse embryo data. Error bars denote 95% bootstrap confidence intervals. The horizontal axes of the first three metrics do not start at zero.

(D) Bar plots of the stability of the cell state under sparser input, showing the fraction of nuclei whose 15 nearest neighbors in state space most frequently carry the cell type label of the nucleus (top) and the median cosine similarity between the cell state from each input and the cell state from the 1,000-gene panel (bottom). Inputs are panels of 100 to 1,000 genes at matched depth and the 1,000-gene panel down-sampled to 50%, 25%, and 10% of its depth (n = 9,000 nuclei).

(E) Line plots of the prediction performance on the 1,000-gene panel, all nuclei pooled. The x-axis is the sequencing depth (median 210, 134, 71, and 28 counts per nucleus). The lines, the dashed line, and the shaded region are as in (B).

(F) Genome tracks of the aggregated chromatin accessibility profiles of the named cell type (colored line) and the mean of the other cell types (gray) in 25-kb windows around three additional cell-type-specific peaks in myocardium, forebrain, midbrain, and hindbrain (Brain), and neural crest, displayed as in Figure 3F.

(G) Scatter plot showing the accessibility of the 22 cell-type-specific peak sets in Figure 3A in nuclei of the corresponding cell type relative to all other nuclei, measured (x-axis) and predicted by ACESO (y-axis). Each dot represents a cell type. The dashed line indicates $y = x$. r, Pearson correlation coefficient of log-transformed values.

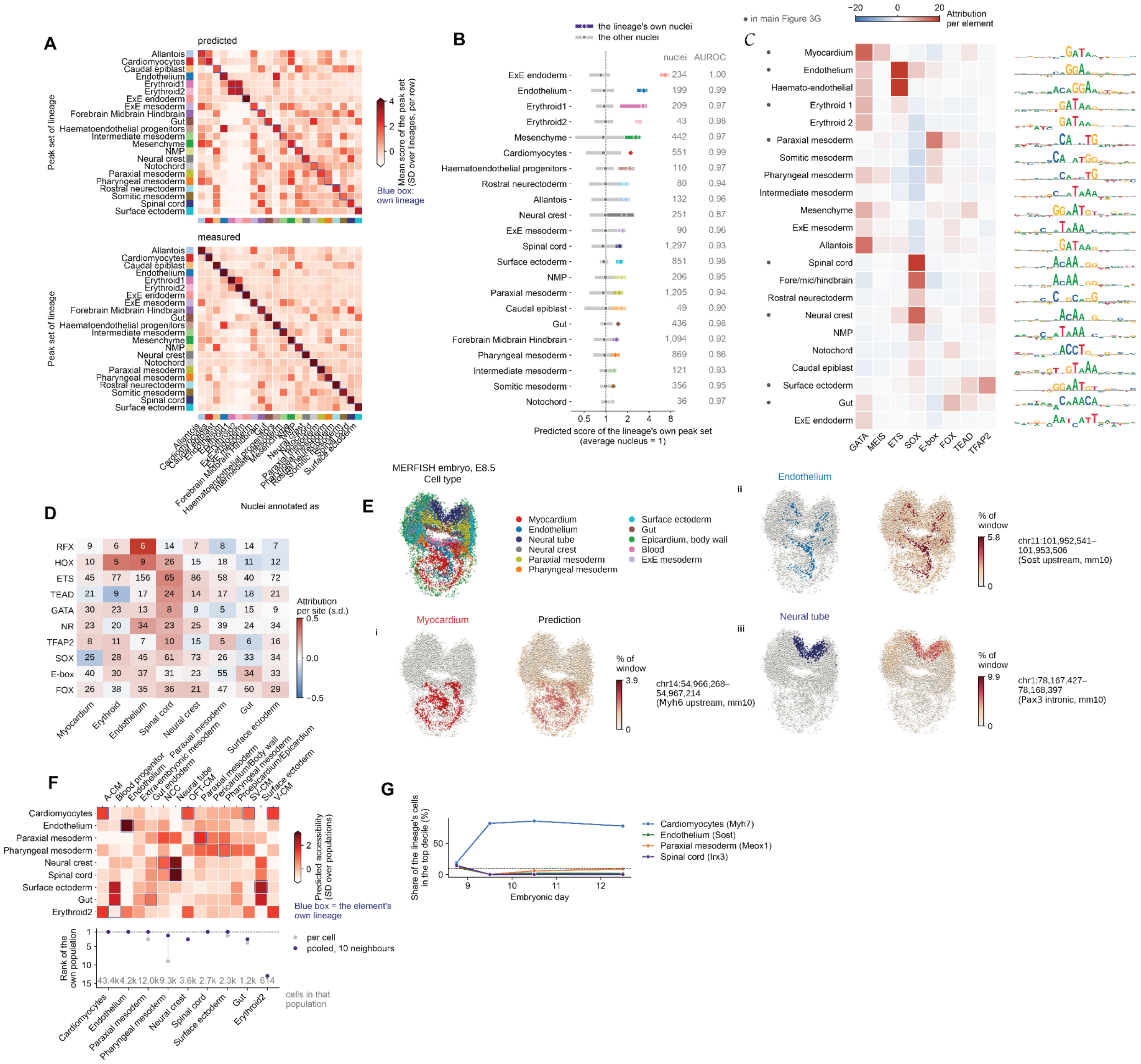


#### Figure S6. Cell-type specificity of ACESO predictions in single nuclei, motif attribution, and MERFISH embryos, related to Figure 3

(A) Heatmaps showing the predicted (top) and measured (bottom) scores of the 22 cell-type-specific peak sets in Figure 3A (rows) in nuclei of each annotated lineage (columns) in GSE280587 (n = 9,000 nuclei). The score of a peak set in a nucleus is its share of the insertions of that nucleus, relative to the average nucleus. Color represents the mean score, z-scored for each peak set across lineages. Blue boxes mark the lineage of each peak set.

(B) Dot plot of the predicted score of the peak set of each lineage. Colored symbols: nuclei of that lineage; gray symbols: all other nuclei. Diamonds and circles indicate means, and bars span the 10th to 90th percentiles. The number of nuclei of each lineage and the area under the receiver operating characteristic curve (AUROC) for distinguishing them from the other nuclei by the predicted score are indicated on the right.

(C) Heatmap of the attribution scores of eight transcription factor motif families at cell-type-specific elements for all 22 lineages (left) and contribution-weight logos of the leading 7-mer of each lineage (right). Color represents attribution summed over the sites of a motif family per element (60 elements per lineage). Dots mark the lineages shown in Figure 3G.

(D) Heatmap of the mean attribution per motif site for the 10 motif families with at least 40 sites in the eight lineages in Figure 3G. Color represents attribution per site in units of standard deviation, and numbers indicate the number of sites.

(E) Spatial visualization of the predicted accessibility of the three peaks in Figure 3E in 16,989 cells of an E8.5 mouse embryo profiled by MERFISH, with cell type annotation (top left) and, for myocardium (i), endothelium (ii), and neural tube (iii), cells of the lineage in color (left) and predicted accessibility in every cell (right). Color represents the percentage of predicted insertions in the 197-kb window.

(F) Heatmap showing predicted accessibility of the 10 most specific elements of nine lineages (rows) in 15 annotated cell populations (columns) of annotated MERFISH-profiled mouse embryos and hearts from E8.75 to E12.5 (n = 154,808 cells). Predicted log2 CPM is averaged over the 10 elements within each cell and then within each annotated population; color represents these population means, z-scored for each lineage across populations. Blue boxes mark the populations corresponding to each lineage. Below, rank of the corresponding population among the 15 populations for the single most specific element (gray) and for the mean of the 10 elements (purple). Where multiple annotations correspond to a lineage, the displayed rank is the best among its expected populations. Numbers indicate the number of cells in that population.

(G) Line plot of the percentage of cells of four lineages among all annotated MERFISH-profiled cells at E8.75, E9.5, E10.5, and E12.5 (n = 17,884, 18,769, 26,844, and 91,311 cells). The E8.75 cohort excludes one Unknown cell from the 17,885-cell M101 volume.

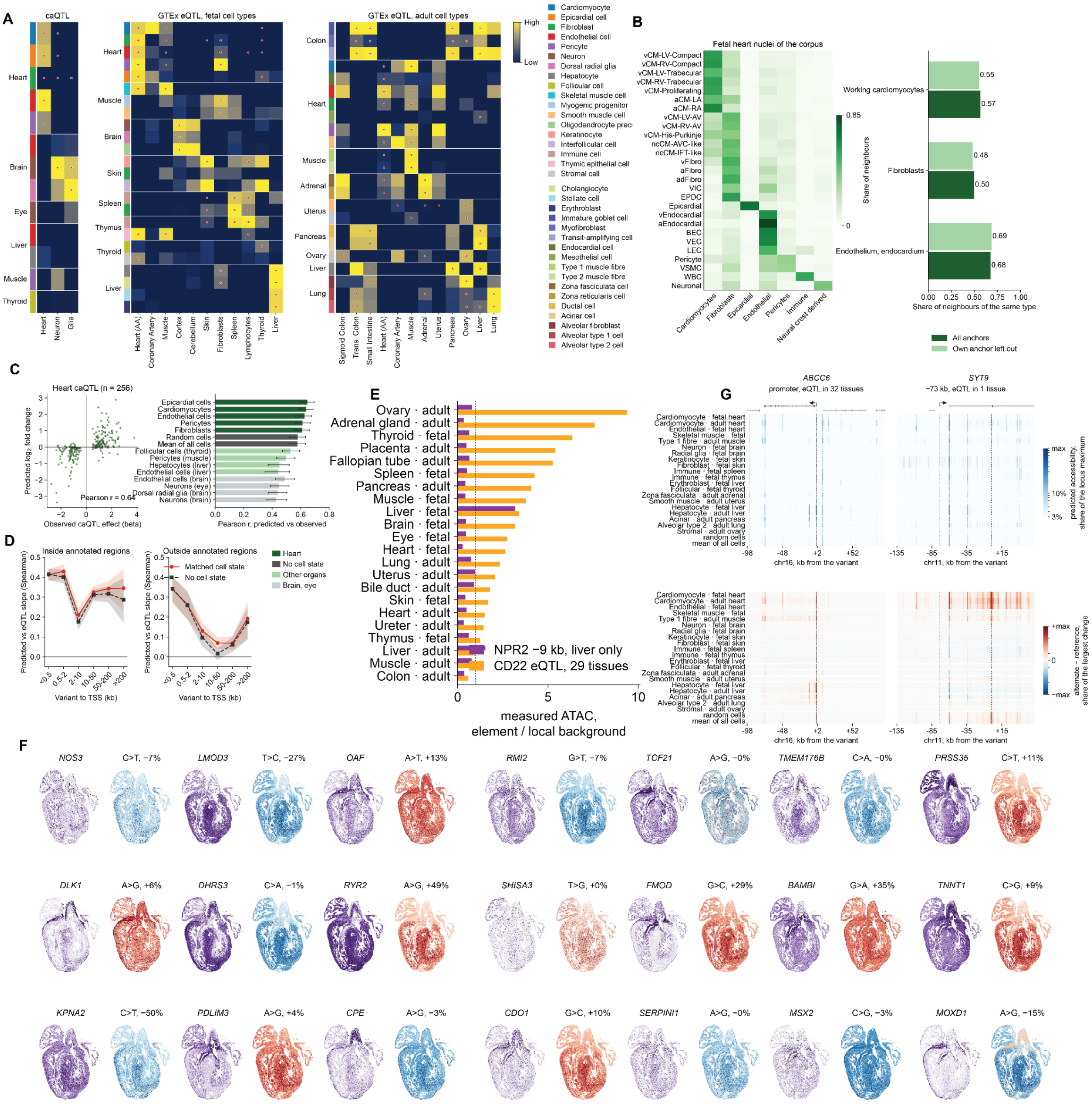



#### Figure S7. Cell-type placement of caQTL and eQTL effects and variant effects across the fetal heart, related to Figure 4

(A) Heatmaps showing agreement between predicted and measured allelic effects for caQTLs (left) and for GTEx eQTLs fine-mapped in a single tissue, scored in fetal (middle) and adult (right) cell states, as in Figure 4B for all cell states (rows, grouped by organ) and QTL sets (columns). Color represents the Pearson correlation between predicted and measured effects, centered by row and by column and scaled within each column. Dots mark cell states whose correlation exceeds the mean of the other cell states (95% bootstrap confidence interval). Heart caQTLs are from iPSC-derived cardiovascular progenitor cells.

(B) Mapping of the MERFISH atlas of the fetal heart onto fetal heart nuclei of the corpus. Heatmap showing, for each of the 27 atlas populations (rows), the share of the 30 nearest corpus nuclei annotated as each cell type (columns). Bar plot showing the share of nearest nuclei of the same cell type for three groups of populations, with all anchor cell types used for calibration (dark green) or with the anchor of the group left out (light green) (n = 228,635 cells).

(C) Scatter plot showing predicted $\log_2$ fold change in fetal heart cardiomyocytes against the measured effect of caQTLs of iPSC-derived cardiovascular progenitor cells (n = 256 variants;

left) and bar plot showing the Pearson correlation between predicted and measured effects in each cell state (right). Random cells and Mean of all cells refer to two sets of 64 nuclei drawn at random regardless of cell type. Error bars denote 95% bootstrap confidence intervals. r, Pearson correlation coefficient.

(D) Line plots of the Spearman correlation between predicted effect and eQTL slope for variants inside (left) and outside (right) annotated accessible regions (n = 25,337 tissue-variant pairs). The x-axis is the distance from the variant to the TSS. Red line: the matched cell state; black line: nuclei drawn at random regardless of cell type (No cell state). Shaded regions present 95% bootstrap confidence intervals.

(E) Bar plot of the measured accessibility of the elements at two liver eQTL variants in the fetal and adult organs of the corpus, as the ratio of insertions in the element to the local background. Purple bars: an eQTL 9 kb from the NPR2 TSS detected in liver only; orange bars: a CD22 eQTL shared by 29 tissues. Dashed line indicates a ratio of 1.

(F) Spatial maps of one section of the 13-post-conception-week human heart for 21 heart eQTL and caQTL variants, showing measured RNA of the target gene (purple) and the predicted difference in accessibility between the alternate and reference alleles in each cell (red, higher with the alternate allele; blue, lower). Titles give the target gene, the reference and alternate alleles, and the median predicted change over all cells of the atlas.

(G) Heatmaps of the predicted accessibility of the reference allele (top) and the predicted difference between the alternate and reference alleles (bottom) across the 197-kb windows around the two eQTL variants in Figure 4D, in 20 cell states, in nuclei drawn at random, and averaged over all cells. Color is scaled to the maximum of each locus. Dashed line, variant; dotted line, TSS.

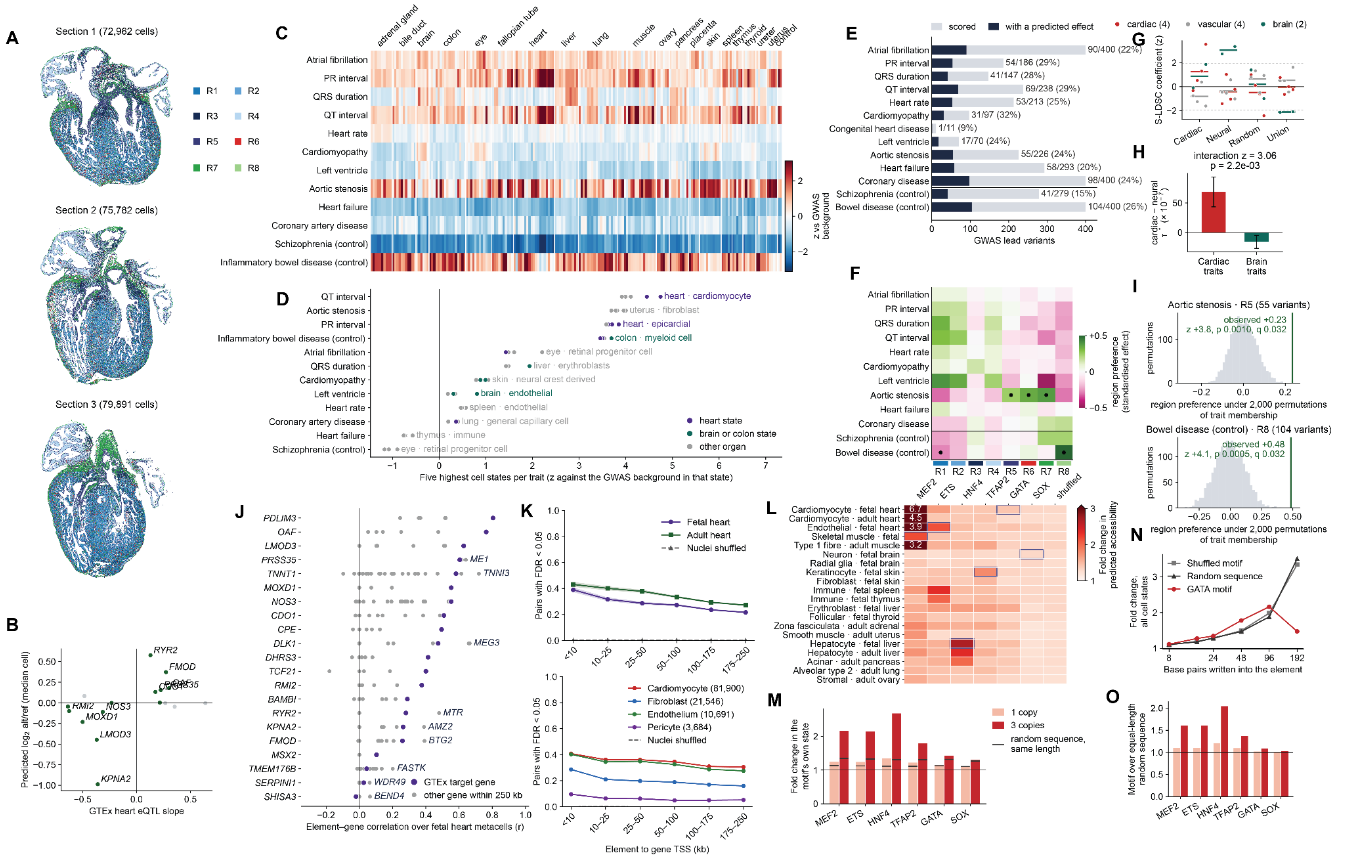


#### Figure S8. Regulatory regions of the fetal heart, GWAS variants across cell states, element-gene correlation, and motif insertion, related to Figure 4

(A) Spatial maps of the three sections of the MERFISH atlas of the 13-post-conception-week human heart (n = 228,635 cells), colored by the regulatory regions R1-R8 defined from predicted responses to heart eQTL variants.

(B) Scatter plot of the predicted allelic effect on accessibility, as the median over all cells of the MERFISH atlas, for 17 eQTL variants whose target gene is on the MERFISH panel. The x-axis is the GTEx heart eQTL slope. Each dot represents a variant, labeled with its target gene. Green dots: the same direction of predicted and measured effects.

(C) Heatmap showing the predicted effects of GWAS variants of each trait (rows) in 188 cell states of the corpus and two controls (columns, grouped by organ) (n = 2,862 variants). Color represents the z-score of the mean absolute effect of the variants of a trait relative to the variants of all other traits.

(D) Dot plot of the five cell states with the highest z-score in (C) for each trait. Purple dots: heart states; green dots: brain or colon states; gray dots: states of other organs. The highest-ranked cell state is labeled.

(E) Bar plot of the number of GWAS variants for each trait. Gray bars: variants scored; dark blue bars: variants with a predicted effect. Numbers indicate variants with an effect, variants scored, and the percentage.

(F) Heatmap showing the preference of the variants of each trait (rows) for the regulatory regions in (A) (columns). Color represents the mean standardized effect of the variants of a trait relative to all variants with an effect (n = 675). Dots indicate $q < 0.05$ (2,000 permutations of trait membership, Benjamini-Hochberg correction).

(G) Dot plot of the coefficient z-scores from stratified LD score regression for four annotations of predicted accessibility (cardiac cell states, neural cell states, cells drawn at random, and the union of cardiac and neural cell states), fitted together with the baseline model. Red dots: cardiac traits (n = 4); gray dots: vascular traits (n = 4); green dots: brain traits (n = 2). Each dot represents a trait, and lines indicate the mean of each trait group.

(H) Bar plot of the difference between the heritability coefficients of the cardiac and neural annotations for cardiac and brain traits. Error bars denote SE. The z-score and p value of the interaction between annotation and trait group are indicated.

(I) Histograms of region preference under 2,000 permutations of trait membership for aortic stenosis in R5 (55 variants) and inflammatory bowel disease in R8 (104 variants). Green lines indicate observed values.

(J) Dot plot of the Pearson correlation between the accessibility of the element at each of the 21 variants in Figure S7F and the expression of genes within 250 kb across 500 metacells of fetal heart nuclei. Each dot represents a gene. Purple dots: the target gene of the variant; gray dots: other genes. The gene with the highest correlation is labeled when it is not the target gene.

(K) Line plots of the fraction of element-gene pairs with significant correlation (FDR $<$ 0.05) in fetal and adult heart nuclei (top) and in four cell types of the fetal heart (bottom; numbers of nuclei in parentheses) (n = 74,591 pairs per set). The x-axis is the distance from the element to the TSS. Dashed lines indicate pairs after shuffling nuclei between RNA and ATAC. Shaded regions present 95% confidence intervals.

(L) Heatmap showing the fold change in predicted accessibility after writing three copies of a transcription factor motif (columns) into 120 inaccessible 512-bp elements, in 20 cell states (rows). Blue boxes mark the cell state associated with each motif. Values above 3 are indicated.

(M) Bar plot of the fold change in predicted accessibility in the cell state associated with each motif after writing one or three copies of the motif. Light red bars: one copy; dark red bars: three copies. Black lines indicate random sequence of the same length.

(N) Line plot of the fold change in predicted accessibility over all cell states. The x-axis is the number of base pairs written into the element. Lines show the GATA motif, a shuffled motif, and random sequence.

(O) Bar plot of the ratio of the fold change for each motif to the fold change for random sequence of equal length, for one and three copies.

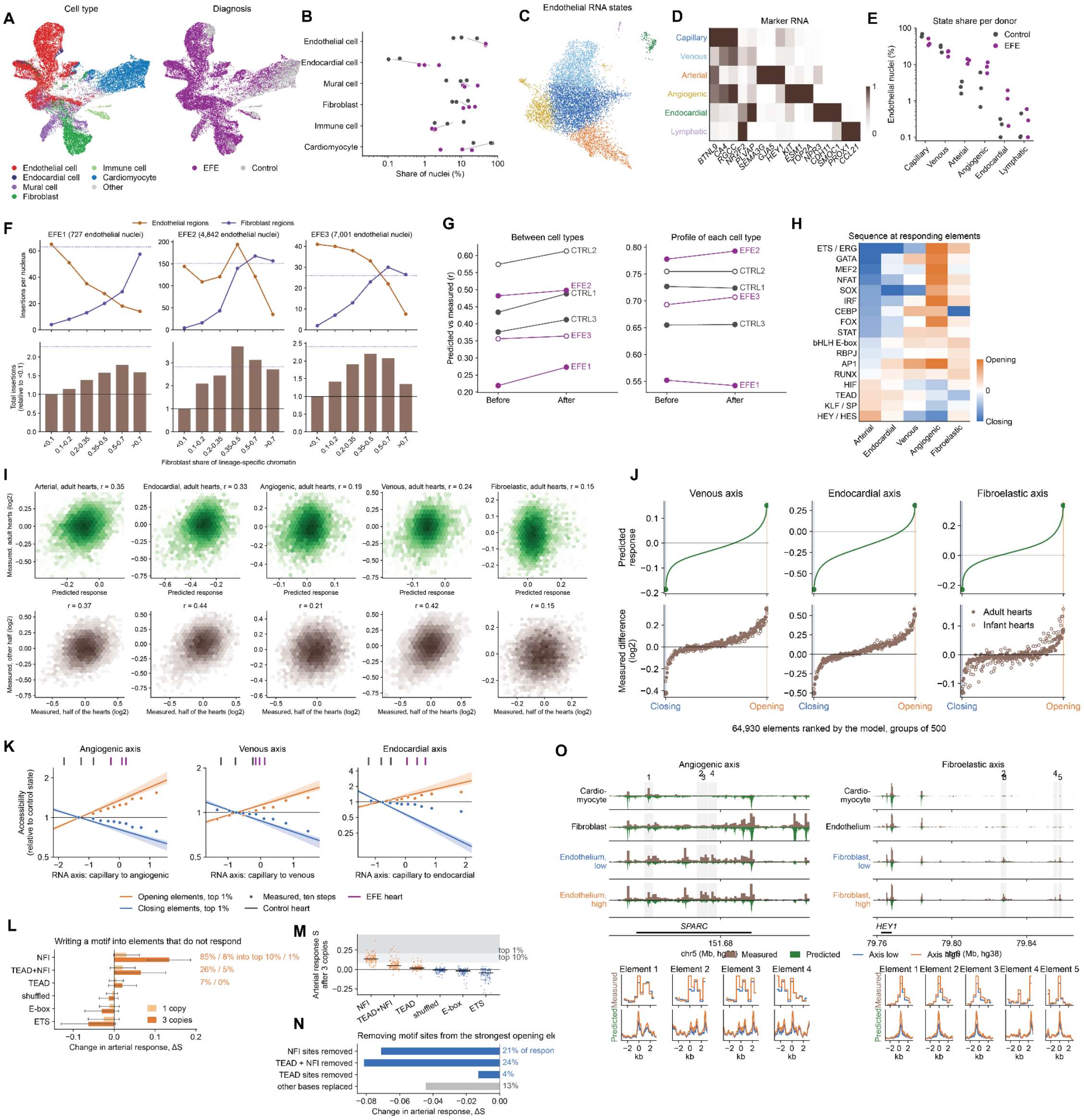


#### Figure S9. Endothelial states of the infant heart and prediction of chromatin responses along RNA axes, related to Figure 5

(A) UMAP visualization of nuclei from the left ventricle of three hearts with endocardial fibroelastosis (EFE) and three control hearts (GSE311511; 25,000 of 54,913 nuclei shown), showing UMAP coordinates defined by the cell state from RNA, colored by cell type (left) and diagnosis (right).

(B) Dot plot of the share of each cell type among the nuclei of each donor. Each dot represents a donor. Purple dots: EFE; gray dots: control. Lines connect the means of the two groups.

(C) UMAP visualization of endothelial nuclei of the six named RNA states (n = 9,005 of 11,018) colored by RNA state.

(D) Heatmap showing expression of marker genes (columns) in the six endothelial RNA states (rows). Color represents mean log-normalized expression scaled to the maximum of each gene across states.

(E) Dot plot of the percentage of the endothelial nuclei of each donor in each RNA state. Each dot represents a donor, colored as in (B).

(F) Identification of droplets containing an endothelial and a fibroblast nucleus in the three EFE hearts. Nuclei annotated as endothelial are binned by the share of fibroblast-specific insertions among lineage-specific insertions. Top: line plots of the median insertions per nucleus. Brown line: endothelial-specific regions; violet line: fibroblast-specific regions. The dotted line indicates fibroblast-specific insertions in fibroblast nuclei of the same heart. Bottom: bar plots of the median total insertions per nucleus relative to the first bin; the dotted line indicates the value expected for one endothelial and one fibroblast nucleus.

(G) Paired dot plots of the Pearson correlation between predicted and measured accessibility in each donor before and after fine-tuning of ACESO-human on the cohort, for differences between cell types (left) and for the profile of each cell type (right), on DNA not used in training. Filled symbols: donors used for fine-tuning; open symbols: held-out donors.

(H) Heatmap showing enrichment of transcription factor motif families (rows) in elements predicted to open relative to elements predicted to close along each RNA axis (columns), for the 3% of elements with the highest and the lowest predicted response (n = 1,947 each). Color represents the $\log_2$ ratio of the shares of elements carrying the motif family.

(I) Two-dimensional density plots of the predicted response against the measured difference in accessibility between nuclei with high and low axis scores in adult heart samples (top), and the measured difference in one half of the samples against the other half (bottom), for the four endothelial axes (27 samples) and the fibroelastic axis of fibroblasts (40 samples), in the best-covered tenth of elements. r, Pearson correlation coefficient.

(J) Rank plots of the predicted response (top) and the measured difference in accessibility (bottom) for the venous, endocardial, and fibroelastic axes. The x-axis is the 64,930 elements ranked by predicted response and grouped in sets of 500. Filled symbols: adult heart samples; open symbols: infant hearts.

(K) Line plots of the accessibility of the 1% of elements predicted to open most and to close most, relative to the control state. The x-axis is the position on the angiogenic, venous, and endocardial RNA axes. Orange line: elements predicted to open most; blue line: elements predicted to close most. Lines and shaded regions represent the median and the 10th to 90th percentiles of the prediction over elements (n = 649 each); dots indicate measured accessibility in ten groups of endothelial nuclei ordered along the axis. Ticks above indicate the mean position of each donor.

(L) Bar plot of the change in predicted arterial response (delta S) after writing one or three copies of a motif into 120 elements with no predicted response. Error bars denote SD. Percentages indicate elements reaching the top 10% and the top 1% of all elements after three copies.

(M) Dot plot of the predicted arterial response of the 120 elements in (L) after writing three copies of each motif. Each dot represents an element, and lines indicate medians. Shaded regions mark the top 10% and the top 1% of all elements.

(N) Bar plot of the change in predicted arterial response after removing NFI sites, TEAD sites, or both from the 120 elements with the highest predicted response, or after replacing the same number of other bases. Percentages indicate the share of the predicted response lost.

(O) Genome tracks of the chromatin accessibility profiles at the SPARC locus for the angiogenic axis of endothelial cells (left) and at the HEY1 locus for the fibroelastic axis of fibroblasts (right), measured (brown, upward) and predicted (green, downward), in two other cell types (top two rows) and in nuclei with low and high axis scores (bottom two rows). Gray shading marks elements predicted to open along the axis. Below, measured (top) and predicted (bottom) accessibility within 3 kb of each element in nuclei with low (blue) and high (orange) axis scores.

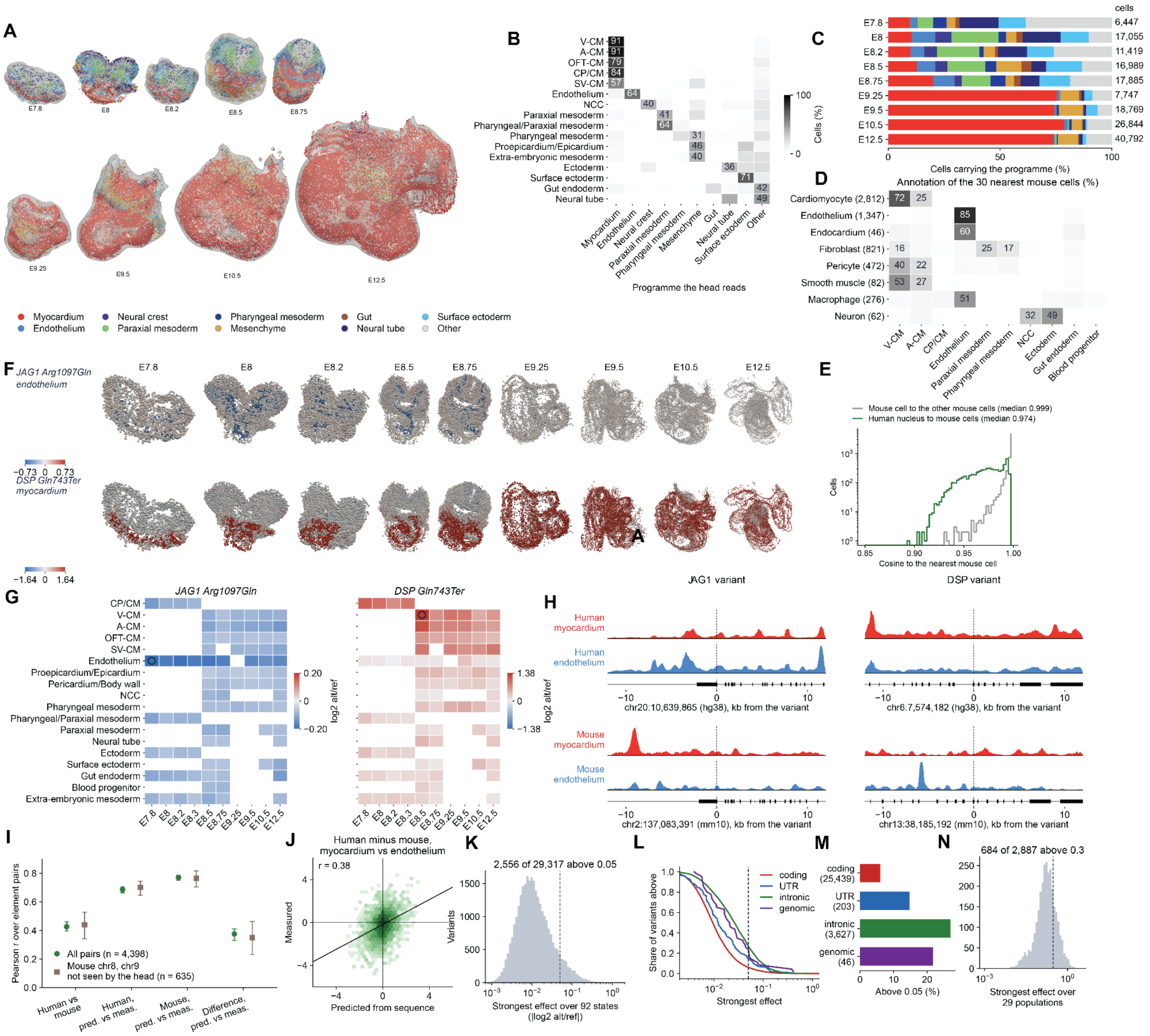



### Figure S10. Regulatory programs of the mouse embryo across developmental stages and comparison of human and mouse cell states, chromatin, and variant effects, related to Figure 6

(A) Three-dimensional views of MERFISH mouse embryos at nine stages from embryonic day (E) 7.8 to E12.5. Each dot represents a cell, colored by regulatory program.

(B) Heatmap showing the percentage of cells of each annotated population of the embryo (rows) assigned to each regulatory program (columns). Values of at least 30% are indicated.

(C) Stacked bar plot of the percentage of cells carrying each regulatory program at each stage, colored as in (A). Numbers of cells are shown on the right.

(D) Heatmap showing the percentage of each mouse annotation (columns) among the pooled sets of 30 nearest neighbors of sampled human nuclei, grouped by human cell type (rows). The analysis used 6,000 nuclei randomly sampled from 157,293 pediatric heart nuclei; numbers in parentheses denote the sampled human nucleus counts.

(E) Histograms of the cosine similarity between a cell state and its nearest mouse cell. Green line: each sampled human nucleus and its nearest mouse cell; gray line: each mouse cell and its nearest other mouse cell.

(F) Spatial visualization of the predicted effects of the JAG1 Arg1097Gln (top) and DSP Gln743Ter (bottom) variants in each cell of sections of embryos at the nine stages. Color represents the predicted $\log_2$ ratio of accessibility between the alternate and reference alleles.

(G) Heatmaps showing the predicted effects of the two variants in (F) in each cell population (rows) at each stage (columns). Circles mark the cell state with the strongest effect.

(H) Genome tracks of the measured chromatin accessibility within 12 kb of the two variants in human fetal hearts (top) and in mouse embryos at the orthologous positions (bottom). Red tracks: myocardium; blue tracks: endothelium. Dashed lines indicate the position of the variant; gene models are shown below.

(I) Dot plot of the Pearson correlation over orthologous human-mouse element pairs of the difference in accessibility between myocardium and endothelium, between measurements in the two species, between prediction and measurement in each species, and between the predicted and measured differences between species. Green dots: all pairs ($n = 4,398$); brown dots: pairs on mouse chromosomes 8 and 9, which were held out from fitting ($n = 635$). Error bars denote 95% bootstrap confidence intervals.

(J) Scatter plot of the measured difference between human and mouse in the myocardium-versus-endothelium contrast for the element pairs in (I). The x-axis is the difference predicted from sequence. r, Pearson correlation coefficient.

(K) Histogram of the strongest predicted effect (absolute $\log_2$ ratio of the alternate to the reference allele) over 92 cell states for 29,317 variants. Dashed line indicates the threshold of 0.05.

(L) Line plot of the share of variants with a strongest effect above the value on the x-axis. Red line: coding variants; blue line: UTR variants; green line: intronic variants; purple line: genomic variants. Dashed line indicates the threshold of 0.05.

(M) Bar plot of the percentage of variants of each class with a strongest effect above 0.05. Numbers of variants are shown in parentheses.

(N) Histogram of the maximum absolute predicted effect over 29 cell populations for 2,887 variants. The dashed line indicates the threshold of 0.3, met or exceeded by 689 variants.

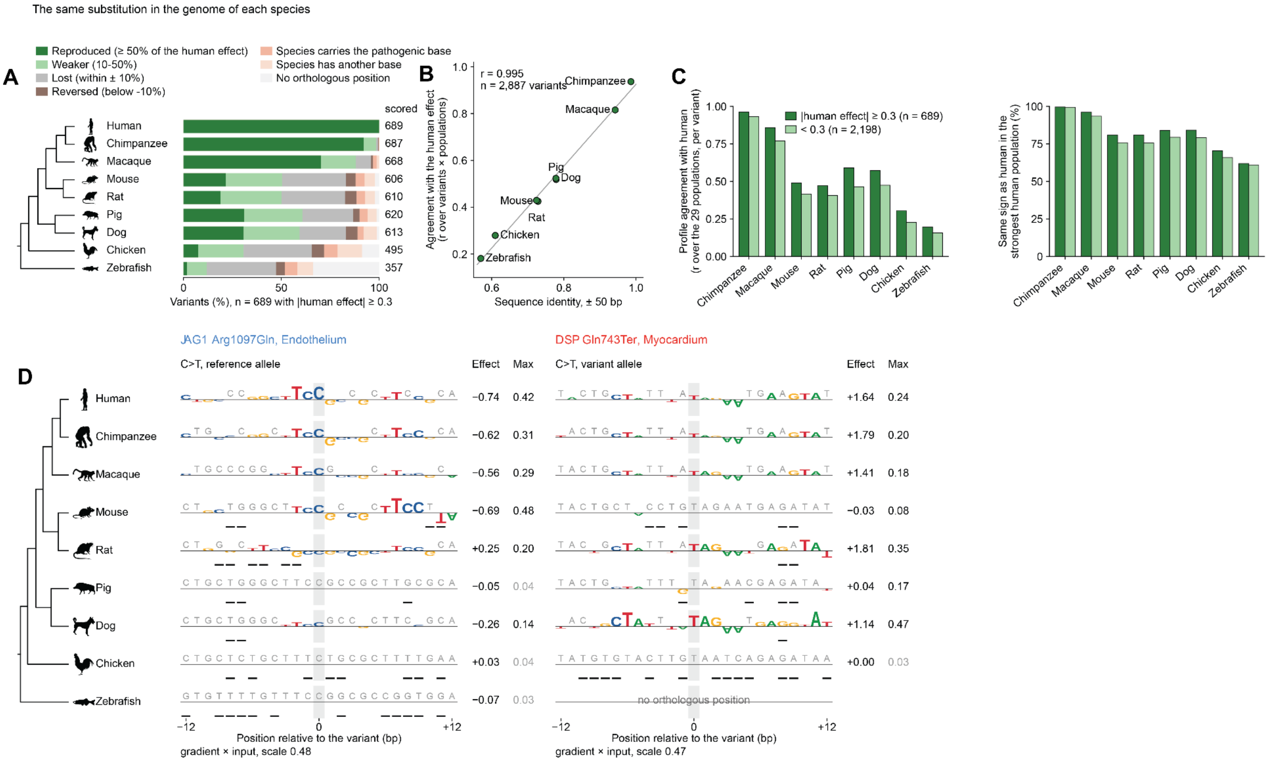


#### Figure S11. Predicted effects of human heart-disease variants at the orthologous positions of nine vertebrate genomes, related to Figure 6

(A) Stacked bar plot of the outcome of introducing the same substitution into the genome of each species, for the 689 variants with a predicted human effect of at least 0.3: reproduced (at least 50% of the human effect), weaker (10% to 50%), lost (within 10%), reversed (below -10%), or not scored because the species carries the pathogenic base, carries another base, or has no orthologous position. Numbers of variants scored in each genome are shown on the right.

(B) Scatter plot of the agreement of predicted effects with those in human (Pearson correlation over variants and cell populations) for eight species (n = 2,887 variants). The x-axis is the mean sequence identity within 50 bp of the variant. Each dot represents a species. r, Pearson correlation coefficient.

(C) Bar plots of the agreement with human of the effect profile of each variant over the 29 cell populations (left) and of the percentage of variants with the same sign as in human in the cell population with the strongest human effect (right). Dark green bars: variants with a human effect of at least 0.3 (n = 689); light green bars: variants with a human effect below 0.3 (n = 2,198).

(D) Sequence logos of the attribution (gradient x input) within 12 bp of the JAG1 Arg1097Gln variant in endothelium (left; reference allele) and of the DSP Gln743Ter variant in myocardium (right; variant allele) at the orthologous position of each genome. Bases with attribution below 10% of the scale are shown in gray, and bases that differ from human are underlined. The predicted effect of the substitution and the maximum absolute attribution are shown beside each row.
